# The coevolution of sex and ploidy

**DOI:** 10.64898/2026.12.10.773022

**Authors:** Carl Mackintosh, Denis Roze

## Abstract

Eukaryotic organisms exhibit a wide diversity of life cycles, with substantial variation in the frequency of sexual and asexual reproduction and in the relative importance of the haploid and diploid phases. Previous theoretical studies have shown that the evolutionary benefits of sex may depend on the stage of the life cycle (haploid or diploid) at which natural selection predominantly acts. Other models have demonstrated that the relative advantages of haploidy and diploidy may, in turn, depend on the frequency of sexual reproduction. However, the joint evolution of reproductive mode and ploidy has not yet been investigated. In this article, we explore the coevolution of sex and ploidy using a theoretical model in which the rates of asexual reproduction during the haploid and diploid phases can evolve independently. The model also incorporates differences in intrinsic fecundity between reproductive pathways, as well as recurrent deleterious mutations affecting the fitnesses of both haploid and diploid individuals. The results show that, under random mating, populations generally evolve towards one of two life-cycle configurations: haploid asexuality, or a sexual cycle in which clonal reproduction is restricted to the diploid phase. In the latter case, the sexual cycle is maintained through the combined benefits of masking deleterious alleles during the diploid phase and purging them through occasional haploid phases. Introducing self-fertilization allows higher rates of sexual reproduction to evolve in parameter regions where sex increases heterozygosity, provided that the deleterious mutation rate remains sufficiently low. These predictions are confirmed by individual-based multilocus simulations.

**Significance statement:** Eukaryotic life cycles are remarkably diverse, differing in the time spent in the diploid and haploid phases, and in the frequency of sex. Previous theory has largely treated the evolution of these traits separately, despite each influencing the other. Here, we model their joint evolution by allowing the rates of clonal reproduction during the diploid and haploid phases of the sexual cycle to evolve independently. The results show that populations tend to evolve towards either haploid asexuality or predominantly diploid clonal reproduction with occasional sex. The latter strategy combines the complementary benefits of diploidy in masking deleterious mutations and of haploidy in purging them, revealing a source of selection for sex that does not rely on shuffling genetic variation.

## Introduction

The eukaryotic sexual cycle is characterized by an alternation of meiosis and syngamy events, entailing transitions between haploid and diploid phases. In all sexually reproducing organisms, these events co-exist with periods of mitotic cell divisions during which ploidy stays unchanged [1]. This corresponds to the clonal production of new individuals in unicellular organisms, and to the development and growth of multicellular organisms, which may also reproduce asexually through mitotic divisions (e.g., vegetative reproduction of plants, reproduction by fragmentation in some annelids, or by budding in Hydra). The number of mitoses occurring in the haploid and diploid phases affects both the frequency of sexual events (measured on a cell division timescale), and the relative amount of time spent within each phase. In this respect, eukaryotes exhibit a wide diversity of life cycles (reviewed in [2–4]), which can be categorized into three broad types based on the extent of mitotic division occurring within each phase. In diplontic life cycles, all mitoses occur during the diploid phase and the haploid phase is restricted to the gametes, while in haplontic life cycles, all mitoses occur in the haploid phase and the diploid phase is restricted to the zygote. In addition, many species have haplodiplontic life cycles in which clonal reproduction and/or growth occur in both phases [1, 5, 6].

To date, the selective forces acting on the evolution of sex (relative frequency of sexual and asexual reproduction events) and on the evolution of ploidy (relative importance of the haploid and diploid phases) have been investigated mostly independently. A large body of theoretical work has explored the possible benefits of shuffling genomes by sexual reproduction [7, 8]. It has shown that breaking linkage disequilibrium (LD) among selected loci by recombination may provide an advantage when LD is negative on average (that is, when deleterious alleles tend to be associated with beneficial alleles at other loci), as it increases the variance in fitness among offspring and the efficiency of natural selection [9]. Negative LD may be generated by negative epistasis among selected loci [10, 11], or by the Hill-Robertson effect in finite populations [12–15]. In addition, sex may also increase the efficiency of selection by increasing the frequency of homozygotes at selected loci, through chromosomal segregation and syngamy [16, 17]. Under random mating, this occurs when heterozygotes at selected loci are more frequent than expected at Hardy-Weinberg equilibrium, which can result from the partial recessivity of deleterious alleles [17] or from genetic drift in finite or structured populations [14, 18, 19]. Non-random mating has important qualitative and quantitative effects on selection for sex, the benefits of recombination and segregation being often increased by inbreeding [17, 20, 21]. Additionally, temporal or spatial environmental variation may provide extra benefits for sex and recombination; indeed, breaking genetic associations within and between loci can increase the mean fitness of offspring in changing environments [22–25].

In parallel, different types of selective forces that may affect the relative development of the haploid and diploid phases of the sexual cycle have been identified [3, 4, 6]. Firstly, haploids and diploids may present intrinsic fitness differences, leading to direct selection on the ploidy level. In particular, it has been proposed that haploidy may be favoured in nutrient-poor environments due to the fact that the smaller size of haploid cells increases their surface area to volume ratio, while diploidy may be favoured when nutrients are more abundant [26–28]. Additional benefits of diploidy may stem from increased possibilities of DNA repair (using the homologous chromosome as a template for double-strand break repair; e.g., [29]), or from the masking of deleterious mutations. Indeed, the fitness reduction caused by deleterious mutations should be lower in diploids than in haploids when mutations are partially recessive (which seems to be generally the case, e.g., [30, 31]), to compensate for the fact that diploids carry on average twice as many mutations as haploids [32–34]. Diploids may also benefit from a larger number of alleles at loci involved in parasite recognition, while haploidy may be more advantageous for parasitic species [35]. A second type of selective force that may act on the evolution of ploidy levels corresponds to indirect forces, involving LD between loci affecting the life cycle and loci with direct fitness effects. In particular, haploidy increases the efficiency of selection against deleterious alleles, so that alleles coding for a prolonged haploid phase are expected to be associated with better purged genetic backgrounds. This purging advantage may be stronger than the masking advantage of diploidy mentioned above when linkage among loci is sufficiently tight [34, 36]. For this reason, inbreeding and clonal reproduction tend to favour haploidy, as they reduce the overall effect of recombination — inbreeding also has the additional effect of reducing the masking advantage of diploidy [37]. In general, models focusing on the selective forces mentioned above predict the evolution of either haplontic or diplontic life cycles, depending on parameter values (but see [38]). Other models have explored the effect of ecological differentiation between haploids and diploids, showing that haplodiplontic life cycles can be favoured when haploids and diploids occupy distinct ecological niches [39, 40].

These previous works on the evolution of sex and on the evolution of ploidy indicate that these two processes should strongly influence each other. On one hand, selection occurring during the diploid phase of the life cycle generates an extra source of indirect selection for sex, through its effect on the relative frequencies of heterozygotes and homozygotes [17]. The overall strength and direction of selection on the frequency of sexual events may thus depend on the proportion of time spent in the diploid phase. On the other hand, the evolution of ploidy is affected by the reproductive system, the relative importance of indirect selective forces (that often favour haploidy) decreasing as recombination becomes more frequent [34, 37]. Yet, the joint evolution of sex and ploidy has not been explored. Models on the evolution of sex generally assume that selection occurs either during the haploid or the diploid phase of the life cycle, with asexual reproduction also taking place within the same phase (e.g., [17, 18, 41]). In contrast, models on ploidy evolution typically assume a constant frequency of sexual reproduction (e.g., [34, 36–38, 40]). While these approaches have been useful for disentangling the selective forces acting on each component of the genetic system in isolation, it remains difficult to predict how sex and ploidy, two important components of eukaryotic life cycles, might coevolve.

In this article, we analyze a model in which the rates of clonal reproduction during the haploid and diploid phases of the sexual cycle are free to evolve independently, affecting both the frequency of sexual events and the average ploidy level of individuals. Selection on these rates of clonal reproduction stems from the relative fecundities associated with the different reproductive pathways, and from the presence of a deleterious allele segregating at a linked locus — the results are then extrapolated to the more realistic case where deleterious mutations may occur at a large number of loci, and compared with individual-based multilocus simulations. When gametes fuse at random in the population, our model predicts that deleterious mutations may either lead to the evolution of a fully asexual, haploid life cycle, or to a sexual cycle in which clonal reproduction only occurs during the diploid phase, depending on initial conditions and parameter values. The sexual cycle is maintained when mutations are partially recessive, so that diploids benefit from the masking of deleterious alleles, while the occasional passage through the haploid state is favoured because it helps reduce the mutation load. With inbreeding (introduced by assuming a fixed rate of intragametophytic selfing), the benefits of segregation described by Otto [17] can significantly increase the frequency of sex, but only when the deleterious mutation rate is sufficiently low.

## Results

### Model outline

Our model represents a very large (effectively infinite) population with discrete generations, in which haploid and diploid individuals coexist. Every generation, diploids invest a proportion *σ*_d_ of their resources available for reproduction into sexual reproduction (generating new haploid individuals by meiosis), and a proportion 1 *−σ*_d_ into asexual (clonal) reproduction. Similarly, haploids invest a proportion *σ*_h_ of their resources into the production of gametes (generating new diploids) and a proportion 1 *−σ*_h_ into asexual reproduction. A proportion *α* of zygotes are formed by two gametes produced by the same haploid individual (intragametophytic selfing), while the remaining proportion 1 *−α* is formed by random fusion of gametes. The number of offspring produced is also affected by intrinsic fertility parameters *ϕ*_*ij*_ associated to each reproductive pathway (see Figure 1) and by a deleterious allele *a*, the overall reproductive output of *AA, Aa* and *aa* diploids being multiplied by *W*_d_ *=* 1, 1 *−sh* and 1 *−s* (respectively), while the overall reproductive output of *A* and *a* haploids is multiplied by *W*_h_ *=* 1 and 1 *−s*. The investment in sex of diploids and haploids (*σ*_d_ and *σ* _h_) is affected by two modifier loci: at the first locus (expressed in diploids), allele *m*_d_ increases *σ* _d_ by an amount *δ* in *m*_d_*m*_d_ homozygotes and *δ*/2 in *M*_d_*m*_d_ heterozygotes, while at the second locus (expressed in haploids), allele *m*_h_ increases *σ* _h_ by an amount *δ* (see Table 1). As explained in the Methods, we compute expressions for the change in frequency of each modifier allele *m*_*j*_ (often simply denoted *m* in the following) to the first order in *δ*, in differences in intrinsic fertilities *ϕ* _*ij*_ and in the frequency of the deleterious allele *a*. Alleles frequencies in diploids and haploids are weighted by the reproductive values of individuals of each ploidy (*θ*_d_, *θ* _h_ *=* 1*−θ* _d_), in order to obtain a single weighted frequency 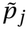 of allele *j* (see Methods). As we will see, changes in allele frequencies depend on genetic associations between loci. In particular, *D*_*ma, ∅*_ and *D*_*ma*_ measure the linkage disequilibrium between alleles *m* and *a* in diploids and haploids (respectively), while *D*_*m,a*_ measures the association between alleles *m* and *a* on two different chromosomes of the same diploid. Expressions will also involve *D*_*ma,a*_, measuring the association between allele *m* and homozygosity at the selected locus (see Methods and Supplementary Material for definitions).

**Table 1:** Effects of the different modifier genotypes on allocation to sexual reproduction in diploids and haploids 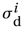 and 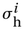), and effect of the deleterious allele *a* on the overall reproductive output of diploids and haploids (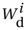 and 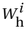). Alleles *M*_d_ and *m*_d_ at the first modifier locus are expressed in diploids, while alleles *M*_h_ and *m*_h_ at the second modifier locus are expressed in haploids.

| genotype | *σ*<sub>d</sub><sup>*i*</sup> | genotype | *σ*<sub>h</sub><sup>*i*</sup> | genotype | *W*<sub>d</sub><sup>*i*</sup> | genotype | *W*<sub>h</sub><sup>*i*</sup> |
|---|---|---|---|---|---|---|---|
| *M*<sub>d</sub>*M*<sub>d</sub> | *σ*<sub>d</sub> | *M*<sub>h</sub> | *σ*<sub>h</sub> | *AA* | 1 | *A* | 1 |
| *M*<sub>d</sub>*m*<sub>d</sub> | *σ*<sub>d</sub> + *δ*/2 | *m*<sub>h</sub> | *σ*<sub>h</sub> + *δ* | *Aa* | 1 − *hs* | *a* | 1 − *s* |
| *m*<sub>d</sub>*m*<sub>d</sub> | *σ*<sub>d</sub> + *δ* |  |  | *aa* | 1 − *s* |  |  |

**Figure 1:**
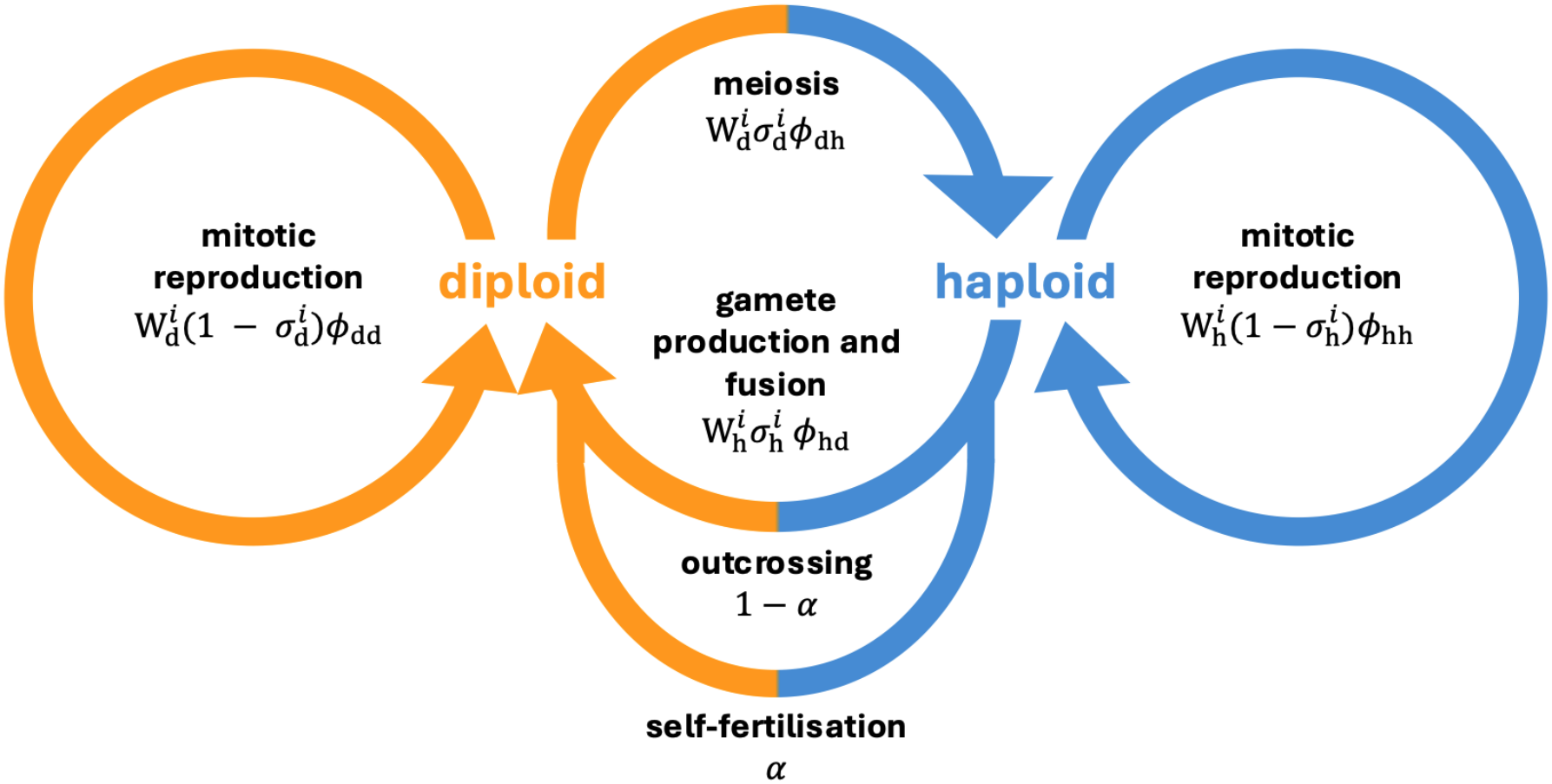
Summary of the model life cycle. The investment in sex of diploid individual *i* 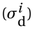 and the effect of the deleterious allele *a* on its overall reproductive output 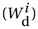 depend on the genotype of the individual (see Table 1), and similarly for 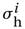 and 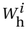 in haploids.

### Change in modifier allele frequency

The change in the weighted frequency of a modifier allele *m* over one generation can be decomposed into components of direct selection (independent of genetic associations between loci), and indirect selection generated by genetic associations between the modifier allele and the selected locus at which the deleterious allele *a* is segregating. As shown in the Supplementary Material, one obtains:

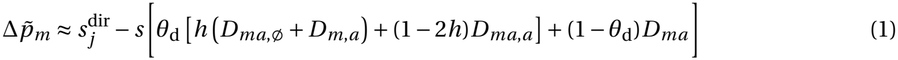

where 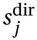 represents the effect of direct selection acting on a modifier of *σ*_*j*_, while the term in *θ*_d_ between brackets corresponds to indirect selection acting in diploids, and the term in 1 −*θ*_d_ to indirect selection acting in haploids. Assuming that the deleterious allele *a* stays at low frequency and that differences in intrinsic productivity (*ϕ*_*ij*_ parameters) are weak, their effects can be neglected in the expression of the reproductive value of diploids *θ*_d_, given by *θ*_d_ ≈ *σ*_h_/(*σ*_d_ *+σ*_h_) (see Supplementary Material). Positive *D*_*ma,∅*_, *D*_*m,a*_, and *D*_*ma*_ indicate that, on average, an *m* allele is more frequently found than an *M* allele in individuals carrying the deleterious allele *a*, generating selection against *m* (conversely, negative values of these associations favour allele *m*). Positive *D*_*ma,a*_ indicates that an *m* allele is more frequently found than an *M* allele with homozygotes at the selected locus. The sign of selection generated by *D*_*ma,a*_ depends on the dominance of allele *a*. In particular, when *a* is partially recessive (1 − 2*h >* 0), homozygotes at the selected locus are on average less fit than heterozygotes, so that positive *D*_*ma,a*_ implies that *m* is found on less fit diploid backgrounds on average, generating selection against *m* (conversely, negative *D*_*ma,a*_ favours *m* when *a* is partially recessive).

### Direct selection

Direct selection on modifier alleles arises from intrinsic differences in productivity across reproductive pathways (*ϕ*_*ij*_ parameters), and from the effect of the deleterious allele *a* on the mean fitness of haploids and diploids. Assuming that the frequency of *a* is low (so that its average effect on the fitness of diploids and haploids is small) and that differences in productivity stay small, the components of direct selection acting on each modifier allele are given by:

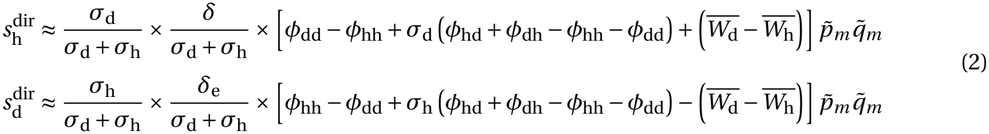

with *δ*_e_ *= δ* (1 *+α*)/2. The first fraction of each expression shows that the strength of selection on a modifier allele depends on the proportion of the population in which it is expressed. Indeed, the proportion of diploids is, to leading order, *f*_d_ *≈ σ*_h_/(*σ*_h_ *+σ*_d_) and the proportion of haploids 1 *− f*_d_ *≈ σ*_d_/(*σ*_h_ *+σ*_d_) (see Supplementary Material). The second fraction can be shown to be equivalent to the average number of generations *m*_*j*_ spends more than *M*_*j*_ in the ploidy opposite *j*. In the case of a modifier of *σ*_d_ (second line of equation 2), this difference is increased by selfing since allele *m* is more frequently found in *mm* homozygotes. Within the brackets, the first term (*ϕ*_dd_ *−ϕ*_hh_ or *ϕ*_hh_ *−ϕ*_dd_) favours modifier alleles that stay in (or move to) the ploidy which has the highest intrinsic rate of clonal growth. The second term depends on the difference in average fertility through sexual and asexual reproduction, favouring decreased investment in sex when sex is costly (i.e. when *ϕ*_hd_ *+ϕ*_dh_ *< ϕ*_hh_ *+ϕ*_dd_). This cost of sex has a stronger effect when individuals of the other ploidy than the ploidy in which the modifier is expressed engage more in sex (*σ*_d_, *σ*_h_ factors), so that the sexual cycle is completed more rapidly. As expected, the population evolves towards full asexuality when the cost of sex is the only selective force (*ϕ*_hh_ *= ϕ*_dd_, no deleterious allele). However, equation 2 shows that selection for reduced investment into sex is strongest in the ploidy that already invests less in sex (because individuals of this ploidy are more frequent, and because sex is more costly when individuals of the other ploidy engage more in sex). As a consequence, the population evolves towards either haploid clonality (*σ*_h_ *=* 0) or diploid clonality (*σ*_d_ *=* 0) depending on initial conditions (Figure 2A). When haploid clonality has an intrinsic fertility advantage (*ϕ*_hh_ *> ϕ*_dd_), its basin of attraction becomes larger, but the population may still evolve towards diploid clonality if *σ*_d_ is sufficiently low and *σ*_h_ sufficiently high (Figure 2B). In this case, however, simulation results indicate that the population will always eventually evolve towards haploid clonality (blue and purple curves on Figure 2B), as *σ*_h_ can evolve by drift along the *σ*_d_ *=* 0 line, until reaching the basin of attraction of the *σ*_h_ *=* 0 line.

**Figure 2:**
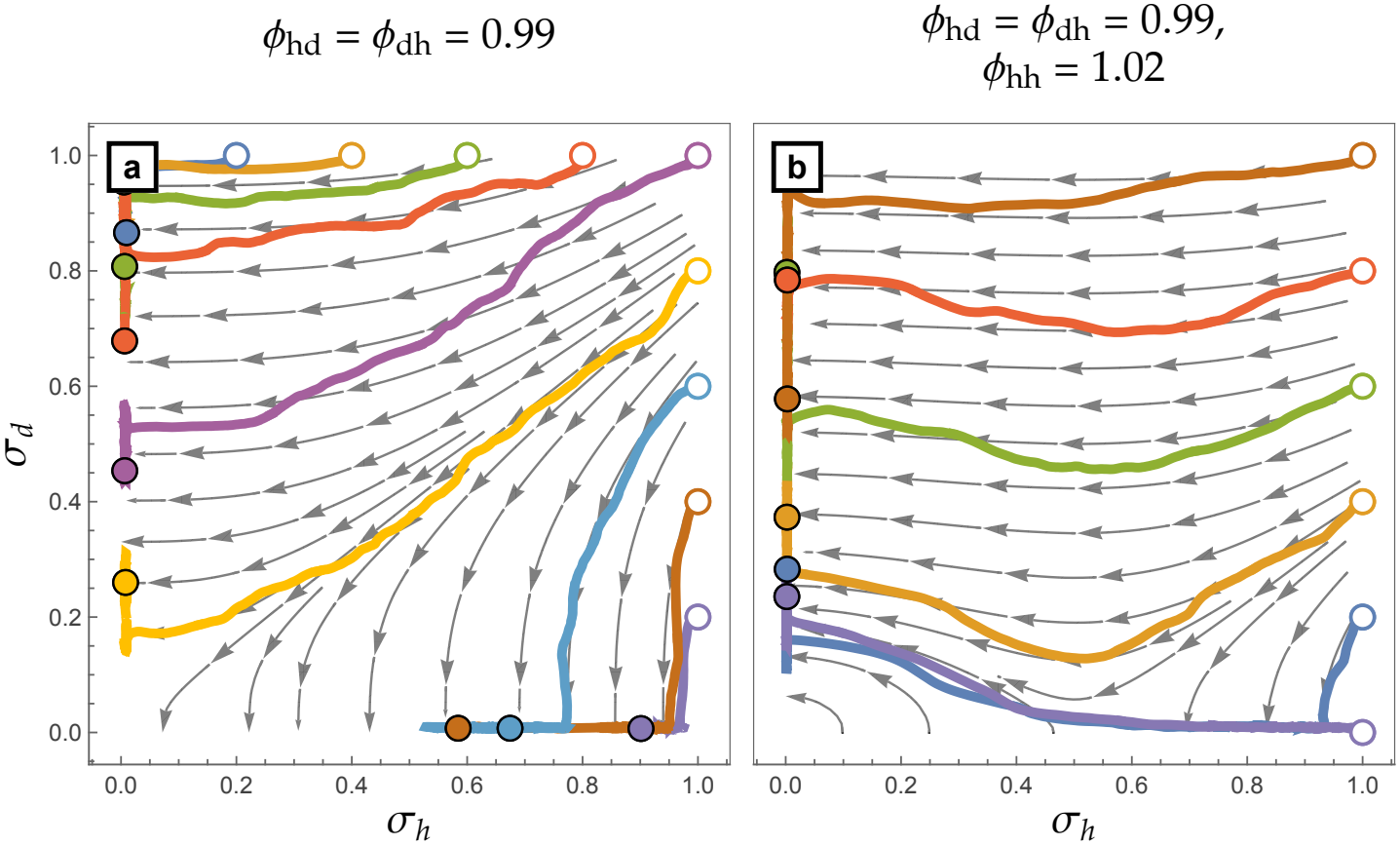
Predicted and simulated evolutionary trajectories of *σ*_h_ and *σ*_d_ under complete outcrossing (*α =* 0) and in the absence of deleterious mutation. In each panel, arrows show the analytically predicted direction of evolution, given by the vector of selection gradients 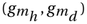 (see Methods). Coloured lines show trajectories obtained from mean *σ*_*j*_ values in individual-based simulations, starting from the initial values marked by empty circles and ending at the final values marked by outlined filled circles. Any fecundity parameters not specified in the label are set to *ϕ*_ij_ *=* 1. In the simulations, population size is set to *N =* 10^5^.

The last term within the brackets of equation 2 corresponds to direct selection generated by the effect of the deleterious allele *a* on the mean fitness of haploids and diploids. In the Supplementary Material, we show that when 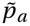 is small and *h* is significantly greater than zero,

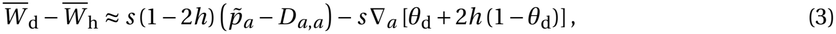

where *D*_*a,a*_ measures a deviation from Hardy-Weinberg equilibrium at the locus at which allele *a* is segregating, and *∇*_*a*_ is the difference in frequency of *a* between diploids and haploids (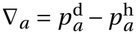, see Methods). When *s ≪ σ*_d_, *σ*_h_, this difference in frequency stays small, and the second term of equation 3 is negligible. In that case, equation 3 is approximately 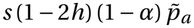, so that the terms in 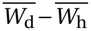 in equation 2 favour modifier alleles coding for higher rates of diploidy (increasing *σ*_h_ or decreasing *σ*_d_) when *a* is partially recessive (*h <* 1/2). This is because a copy of *a* in a diploid tends to be found in the heterozygous state, so that diploidy allows for the masking of *a* by a functional homologous copy when *h <* 1 [32, 34]. Since diploids tend to carry twice as many copies of *a* as haploids, masking of *a* favours diploidy when *h <* 1/2. The masking advantage diminishes with partial selfing since it generates homozygotes at the selected locus [37]. The term in *∇*_*a*_ in equation 3 plays a more important role when *σ*_d_ and *σ*_h_ are of the same order of magnitude as *s*. This term favours modifier alleles coding for higher rates of haploidy (decreasing *σ*_h_ or increasing *σ*_d_), due to the fact that haploids eliminate the deleterious allele more efficiently (*∇*_*a*_ *>* 0), thus reducing the mutation load of haploids relative to diploids.

### Genetic associations and indirect selection

#### Under complete outcrossing

In the absence of selfing, chromosomes assort randomly, so that most genetic associations involving loci across chromosomes of the same diploid individual are weak enough to be neglected. As shown by [17], the association *D*_*a,a*_ (deviation from Hardy-Weinberg equilibrium at the selected locus) is generated by diploid selection as long as allele *a* is partially recessive or dominant and *σ*_d_ *<* 1, but this association is of order 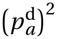 under random mating, and thus neglected here (as we express all terms to the first order in the frequency of the deleterious allele). To the first order in *δ* and 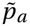, the expressions for the remaining genetic associations when modifier alleles affect *σ*_h_ are

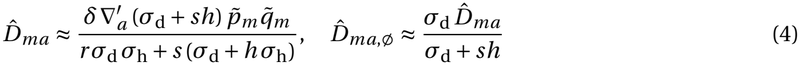

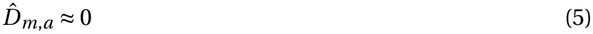

where 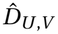 denotes association *D*_*U,V*_ at QLE, whereas the expressions for associations involving alleles modifying *σ*_d_ are

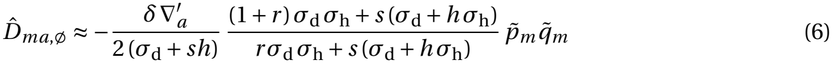

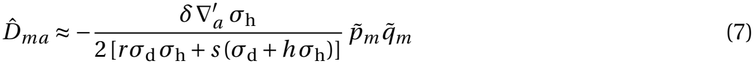

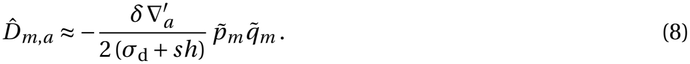

In these expressions, 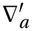 is the difference in frequency of *a* between diploids and haploids measured after selection (see Supplementary Material), and given by:

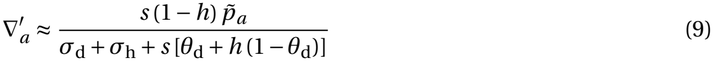

with *θ*_d_ *≈ σ*_h_/(*σ*_d_ *+σ*_h_). These approximations assume that *s*, *σ*_d_ and *σ*_h_ are small, but remain valid when *s ≪ σ*_d_, *σ*_h_ and are often close to the expressions obtained from the recurrence equations given in the Supplementary Material (equations S76 – S78 and S84 – S86), that do not make any assumption on *s, σ*_d_ and *σ*_h_. These expressions show that pairwise associations between *m* and *a* are generated by the modifier effect (*δ*) and by the difference in frequency of allele *a* between diploids and haploids (*∇*_*a*_). These associations are positive when allele *m* increases *σ*_h_, and negative when *m* increases *σ*_d_. Indeed, a modifier allele that spends more time in the haploid phase (allele *m* when *m* increases *σ*_d_, allele *M* when *m* increases *σ*_h_) becomes associated with better purged genomes (since selection against the deleterious allele is more efficient in the haploid phase), causing a negative association between this allele and allele *a*. This corresponds to the purging advantage of haploidy identified by [34].

Equations 4 – 8 also indicate that when sex is frequent (i.e., *σ*_d_, *σ*_h_ are not small), associations between alleles *m* and *a* are of order 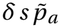, so that the effect of indirect selection on the change in frequency of the modifier (given by equation 1) is of order 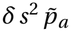, and thus weaker than the masking advantage of diploidy (of order 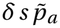, as shown by equation 2) when the deleterious allele is partially recessive and has a weak fitness effect (*s* small). However, the relative effect of indirect selection increases when sex becomes rare (i.e. when either *σ*_d_ or *σ*_h_ is small) or when linkage is tight (*r* small), as the denominators of equations 4 – 8 become small. This is illustrated by Figure S1a, showing the different components of selection on a modifier increasing *σ*_d_ as a function of the baseline value of *σ*_d_, for *σ*_h_ *=* 1 and all *ϕ*_*ij*_ *=* 1 (no intrinsic difference in productivity). While direct selection to reduce *σ*_d_ predominates at high values of *σ*_d_ (due to te masking advantage of diploidy), indirect selection becomes stronger when *σ*_d_ is sufficiently low, favouring the maintenance of a positive value of *σ*_d_.

#### Effects of partial selfing

##### Modifier of *σ*_h_

When a rate *α* of intragametophytic selfing is introduced into the model, associations *D*_*ma*_ and *D*_*ma,∅*_ take a similar form as under outcrossing (see equation S79 in Supplementary Material), and remain positive in the case where *m* increases *σ*_h_. Furthermore, associations *D*_*m,a*_ and *D*_*ma,a*_ are no longer negligible, being given by 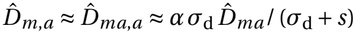. When *s* is small (*s ≪ σ*_d_), we thus have 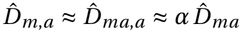, while *D*_*ma,∅*_ and *D*_*ma*_ take the same form as under outcrossing, replacing *h* and *r* by the effective parameters *h*_e_ *= h* (1 *−α*) *+ α* and *r*_e_ *= r* (1 *−α*) [42, 43]. Indeed, the increased homozygosity caused by selfing increases the effective strength of selection against deleterious alleles in diploids, and decreases the effect of recombination. As a result, the overall expression for indirect selection given by the second term of equation 1 takes the same form as under outcrossing, replacing *h* by *h*_e_ and *r* by *r*_e_. Overall, selfing thus has different effects on selection acting on modifiers of *σ*_h_: it reduces the masking advantage of diploids, which vanishes under complete selfing (equation 2), it reduces the purging advantage of haploids (indirect selection) by increasing *h*_*e*_ (thus reducing *∇*_*a*_), but it also increases this purging advantage by decreasing *r*_*e*_ (leading to stronger negative associations between alleles decreasing *σ*_h_ and the deleterious allele *a*). While the effect of indirect selection also vanishes when *α =* 1 (since purging is then equally efficient in haploids and diploids), it may transiently increase with *α* due to the lower effective recombination rate, particularly when *r ≫ s*. In the absence of any intrinsic fertility difference among reproductive pathways, the model predicts that in cases where increasing *σ*_h_ is favoured in the absence of selfing (due to the masking advantage of diploids), it becomes less strongly favoured as *α* increases, and is disfavoured above a threshold selfing rate. When decreasing *σ*_h_ is favoured in the absence of selfing (due to the purging advantage of haploids), it stays favoured as selfing increases. Overall, selfing thus increases the range of parameters where reducing *σ*_h_ (and thus staying haploid) is favoured, in agreement with the results of [37] on the evolution of ploidy modifiers.

##### Modifier of *σ*_d_

Selfing has stronger qualitative and quantitative effects in the case of modifier alleles affecting *σ*_d_. This is primarily due to the fact that intermediate selfing rates generate a negative association between alleles increasing *σ*_d_ and homozygosity at the selected loci (*D*_*ma,a*_ *<* 0 when *m* increases *σ*_d_), as long as the rate of sex of diploids *σ*_d_ is not too small. Indeed, when *s ≪ σ*_d_, we have:

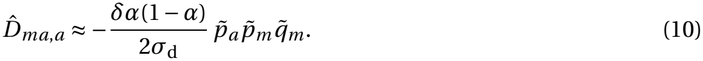

As shown in the Supplementary Material, *D*_*ma,a*_ is generated by the modifier effect and by identity disequilibrium between the modifier and the selected locus. Identity disequilibrium corresponds to the covariance in homozygosity between loci generated by partial selfing: indeed, if a diploid individual is homozygous at a given locus, it has higher chances to have been produced by selfing, and therefore be also homozygous at other loci. Therefore, *mm* and *MM* genotypes tend to be associated with *aa* and *AA*, while *Mm* tends to be associated with *Aa*. When *m* increases *σ*_d_, however, *mm* homozygotes engage in sexual reproduction and leave the diploid subpopulation more often than *MM* homozygotes. As a result, *m* tends to be found with homozygotes at the selected locus less often than *M* (*D*_*ma,a*_ *<* 0). As shown by equation 1, this negative *D*_*ma,a*_ generates positive selection on modifier alleles increasing *σ*_d_ when *a* is partially recessive, since heterozygotes at the selected locus have a higher mean fitness than homozygotes. The same mechanism favours increased rates of sex in [17]’s sex modifier model with inbreeding, in the presence of weakly selected, partially recessive deleterious alleles. Indeed, the change in frequency of the modifier generated by *D*_*ma,a*_ (obtained from equations 1 and 10) takes the same form as equation 27 in [17]. Importantly, when *s ≪ σ*_d_, *D*_*ma,a*_ is of order 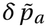 while the other associations that appear in equation 1 are of order 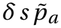, so that indirect selection is dominated by the term in *D*_*ma,a*_ when *s* is small, and becomes of the same order of magnitude as the masking advantage of diploidy (equation 2) that favours lower values of *σ*_d_ when *a* is partially recessive. From equations 1, 2 and 10, one obtains that the change in weighted frequency of a modifier of *σ*_d_ driven by the masking advantage of diploidy and by the effect of *D*_*ma,a*_ simplifies to:

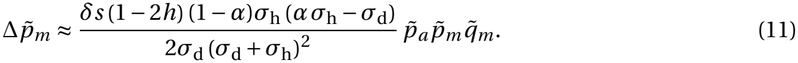

equation 11 shows that when allele *a* is partially recessive, increased values of *σ*_d_ are favoured when *σ*_d_ *< ασ*_h_ (due to the effect of *D*_*ma,a*_), while decreased values of *σ*_d_ are favoured when *σ*_d_ *> ασ*_h_ (due to the masking advantage of diploids), so that *σ*_d_ should converge to *ασ*_h_.

When *σ*_d_ is low, the association *D*_*ma,a*_ changes sign, so that a modifier allele *m* increasing *σ*_d_ now tends to be found in more homozygous backgrounds at the selected locus than allele *M*. This is due to the fact that *aa* individuals are eliminated during periods of diploid clonality, but re-enter the population through sexual reproduction and selfing, leading to a positive association between the modifier allele increasing *σ*_d_ and homozygosity at the selected locus. This effect was also described by [17] in regimes of strong selection (high *s*), while our results show that it occurs more generally when *s* is strong relative to *σ*_d_. While positive *D*_*ma,a*_ disfavours modifiers that increase *σ*_d_ when *a* is partially recessive (through the term in *D*_*ma,a*_ in equation 1), it also indirectly favours higher *σ*_d_ from the fact that homozygosity increases the efficiency of selection against allele *a*, thereby increasing the magnitude of negative pairwise associations *D*_*ma, ∅*_, *D*_*m,a*_, and *D*_*ma*_ (whose relative importance increases as *σ*_d_ decreases). Figures S1c and S1d show the different components of selection acting on a modifier increasing *σ*_d_ under partial selfing (*α =* 0.5). When *σ*_d_ is large, indirect selection is mostly generated by *D*_*ma,a*_ and favours higher values of *σ*_d_, as sex tends to increase heterozygosity among diploids (*D*_*ma,a*_ *<* 0; Figure S1d). When *σ*_d_ is low, indirect selection also favours higher values of *σ*_d_ as it increases the efficiency of purging (*D*_*ma,∅*_, *D*_*m,a*_, *D*_*ma*_ *<* 0), both from haploid selection and from the fact that sex tends to increase homozygosity among diploids (*D*_*ma,a*_ *>* 0). For intermediate values of *σ*_d_, however, indirect selection favours lowered *σ*_d_ (due to the fact that sex decreases the efficiency of purging by increasing heterozygosity, and through the extra effect of an association *D*_*ma,m*_ discussed in the Supplementary Material), so that the model predicts two possible evolutionarily stable equilibria for *σ*_d_ (one at a low value, the other at *σ*_d_ *≈ ασ*_h_), separated by an unstable equilibrium.

### Effects of deleterious mutations on the coevolution of *σ*_d_ and *σ*_**h**_

As explained in the Methods, expressions for the selection gradients acting on modifiers of *σ*_d_ and *σ*_h_ can be used to predict evolutionary dynamics in the (*σ*_d_, *σ*_h_) plane. For this, we extrapolate the results of our two-locus models to the more realistic situation where deleterious mutations occur over a whole linear chromosome with genetic map length *R*, at a rate *U* per chromosome per generation. As shown in the Supplementary Material, this can be done by integrating the selection gradients obtained from the two-locus models over the genetic map. However, for the large value of *R* used for Figures 3 and 4 (*R =* 10, chosen to mimic a whole genome with multiple chromosomes), the results are nearly undistinguishable from those obtained when assuming free recombination among all loci. Under free recombination, analytical predictions are simply obtained by setting *r* to 1/2 in the expressions for genetic associations, and replacing the mutation rate towards allele *a* (*µ*) by the deleterious mutation rate per haploid genome *U* in the expression of 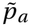. In the absence of any direct selection caused by intrinsic differences in fertility (*ϕ*_*ij*_ *=* 1), selection gradients are proportional to *U*, and therefore *U* does not affect the predicted evolutionary trajectories. When *ϕ*_*ij*_ parameters differ, *U* determines the overall effect of deleterious mutations relative to differences in intrinsic fertility.

**Figure 3:**
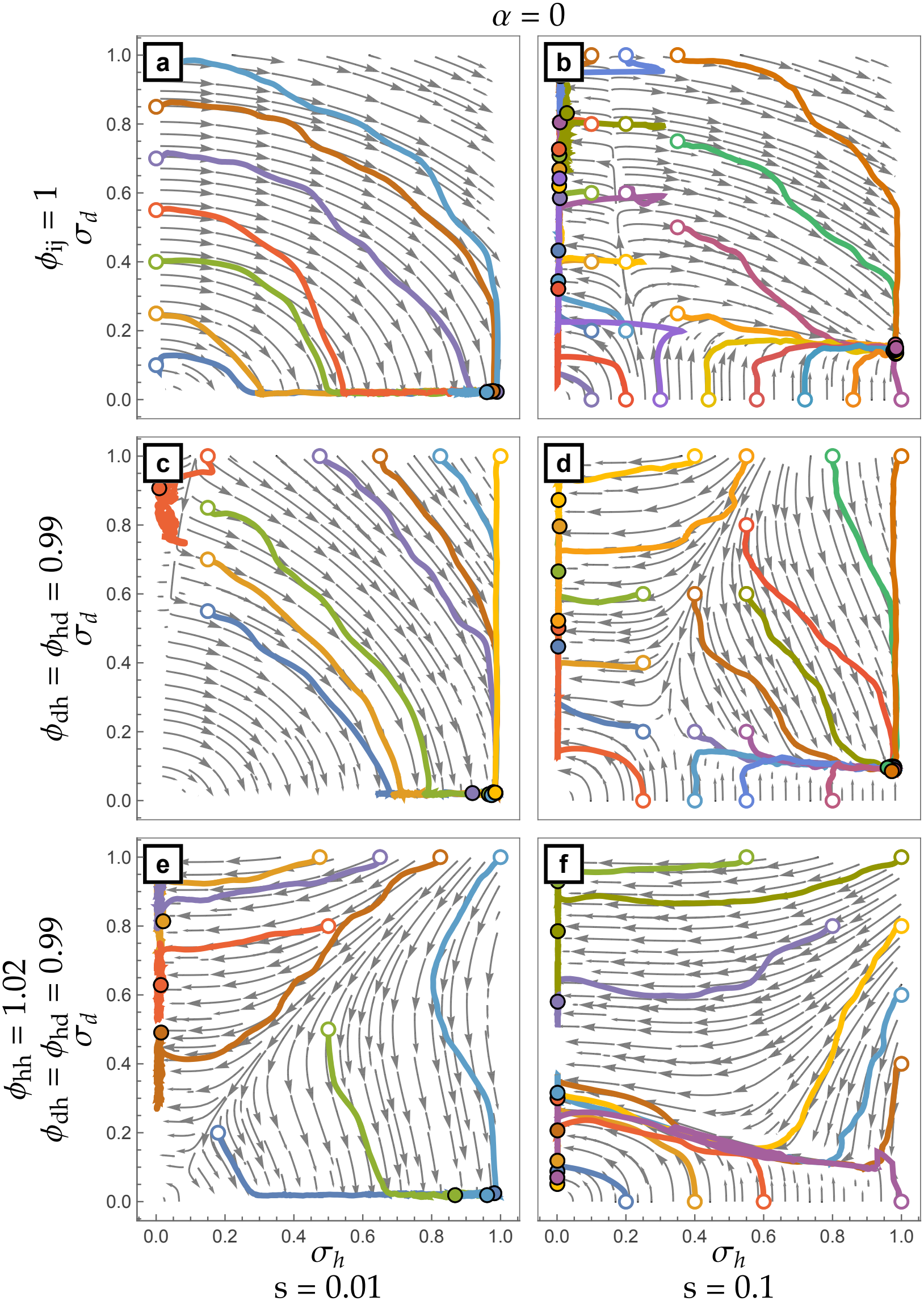
Predicted and simulated evolutionary trajectories of *σ*_h_ and *σ*_d_ under complete outcrossing (*α =* 0). In each panel, arrows show the analytically predicted direction of evolution, given by the vector of selection gradients 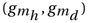 (see Methods). Coloured lines show trajectories obtained from mean *σ*_*j*_ values in individual-based simulations, starting from the initial values marked by empty circles and ending at the final values marked by outlined filled circles. Rows differ in fecundity parameters: *ϕ*_*ij*_ *=* 1 (a–b, no fecundity differences), *ϕ*_dh_ *= ϕ*_hd_ *=* 0.99 (c–d, a small cost to sex), *ϕ*_dh_ *= ϕ*_hd_ *=* 0.99, *ϕ*_hh_ *=* 1.02 (e-f, a small cost to sex and more productive haploid asexual reproduction). Columns differ in the strength of selection against the deleterious allele, *s =* 0.01 (a, c, e) or *s =* 0.1 (b, d, f). Other parameters: *h =* 0.25, *U =* 0.05, *R =* 10. In the simulations, population size is set to *N =* 10^5^.

**Figure 4:**
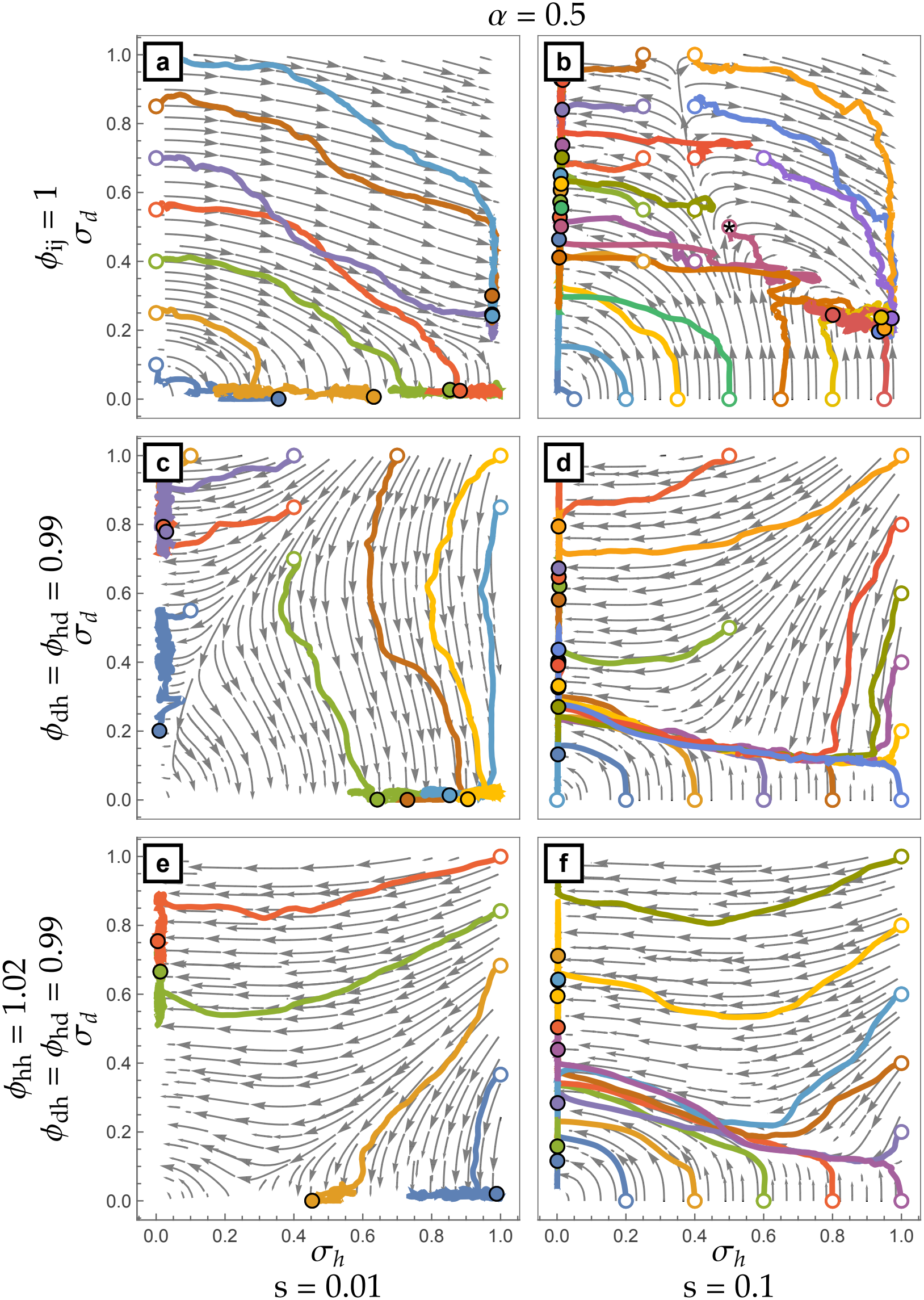
As in Figure 3, but under partial self-fertilisation (*α =* 0.5). Under partial selfing, populations can additionally evolve towards an asexual diploid life cycle along the *σ*_d_ *=* 0 boundary, where *σ*_h_ is unconstrained (visible in a, c, e, where trajectories reach *σ*_d_ *≈* 0 across a range of *σ*_h_ values rather than only at *σ*_h_ *=* 0). As explained in the main text, the trajectory marked with a black star (*) at *σ*_h_ *= σ*_d_ *=* 0.5 in panel b is an example where the population branches into an asexual haploid and a sexual diploid population (see also Figure S6). Predicted trajectories include the effect of identity disequilibrium between selected loci on *D*_*ma,a*_.

#### Complete outcrossing

In the absence of selfing and when all intrinsic fertility parameters are identical (*ϕ*_*ij*_ *=* 1), our analysis predicts that the population should evolve towards one of two possible outcomes: either asexual haploidy (*σ*_h_ *=* 0, *σ*_d_ can take any value) or a sexual diploid life cycle (*σ*_h_ *=* 1, *σ*_d_ *>* 0; Figure 3a-b). When asexual haploid life cycles evolve, *σ*_d_ can take any value since there are no diploids in which it is expressed (as can be seen in the simulations). This boundary is therefore an equilibrium line, rather than a point. When the sexual cycle is maintained, haploids do not reproduce clonally and produce gametes immediately (*σ*_h_ *=* 1), but haploid selection nevertheless occurs since the number of gametes produced by each haploid individual depends on its genotype. As shown in the previous subsection, the direction of evolution is determined by the relative effects of direct selection (masking advantage of diploidy when *h <* 1/2) and indirect selection (purging advantage of haploidy when *h <* 1). Indirect selection predominates when the rate of sex is low (i.e., when either *σ*_d_ or *σ*_h_ is small), selecting for life cycles with a greater degree of haploidy. This is most apparent when selection is strong (*s =* 0.1 on Figure 3b), but is still visible under weaker selection when the trajectories are plotted on a log scale (Figure S2a). The ratio of diploids to haploids determines whether evolution towards more haploidy is achieved by increasing *σ*_d_ or decreasing *σ*_h_. An increase in *σ*_d_ tends to evolve when diploids are frequent while haploids are rare (*σ*_d_ low, *σ*_h_ high, bottom right part of Figure 3b), whereas a decrease in *σ*_h_ tends to evolve when diploids are rare (*σ*_h_ low, *σ*_d_ high, upper left part of Figure 3b). When both *σ*_d_ and *σ*_h_ are low (lower left corner of Figure 3b), *σ*_d_ increases while *σ*_h_ decreases, so that trajectories converge to the *σ*_h_ *=* 0 line.

When the rate of sex is sufficiently high (i.e., when both *σ*_d_ and *σ*_h_ are not too small), diploidy is favoured due to the masking advantage, leading to a decrease in *σ*_d_ and an increase in *σ*_h_. This region corresponds to the upper-right part of Figure 3b, and to most of Figure 3a (in the case of Figure 3a, the limit between the regions where haploidy and diploidy are favoured can be seen when the axes are displayed on a log scale, as in Figure S2). However, indirect selection for haploidy becomes relatively stronger as *σ*_d_ decreases, favouring the maintenance of a positive value of *σ*_d_. As a result, evolution converges towards an equilibrium point at which *σ*_h_ *=* 1 and *σ*_d_ *>* 0 (Figure S2a more clearly shows that *σ*_d_ *>* 0 at this equilibrium when *s =* 0.01). Here, the sexual cycle is thus maintained by a balance between the masking of deleterious alleles in the diploid phase and the purging of these alleles in the haploid phase. The value of *σ*_d_ at this equilibrium is higher when selection against deleterious alleles is stronger (compare panels a and b), as the relative importance of indirect selection increases with *s*.

When the rate of sex is low and populations are primarily diploid (*σ*_h_ *≫ σ*_d_; close to the *σ*_d_ *=* 0 boundary and to the right), indirect selection drives increasing *σ*_d_ due to the purging advantage of haploids. This occurs until sex is frequent enough that direct selection drives the evolution of increased *σ*_h_, leading towards the sexual equilibrium. Overall, trajectories thus converge to the sexual equilibrium as long as *σ*_h_ is initially not too small. Figures 3 and S2 show that these qualitative predictions are confirmed by our multilocus simulations. Discrepancies can be noted for *s =* 0.01, as simulations initiated in the (small) basin of attraction of the *σ*_h_ *=* 0 equilibrium line nevertheless converge to the sexual equilibrium (Figure S2). Conversely, for *s =* 0.1, some simulations initiated in the basin of attraction of the sexual equilibrium (but close to the boundary) converge to the asexual equilibrium line. When simulation trajectories converge to the *σ*_h_ *=* 0 line, small positive values of *σ*_h_ are maintained in the population (this is more visible on Figure S2). This may be due to recurrent mutation at the modifier locus affecting *σ*_h_, and/or to selection for recombination due to the Hill-Robertson effect.

Introducing differences in intrinsic fertility alters the basin of attraction of the two equilibria through their effect on direct selection (equation 2). In particular, an intrinsic cost of sexual reproduction increases the basin of attraction of asexual haploidy in the region where *σ*_d_ *> σ*_h_ (Figure 3c-d). Indeed, introducing a cost of sex generates stronger selection for a reduced investment in sex in the ploidy which is most frequent (haploidy when *σ*_d_ *> σ*_h_, see also Figure 1). This necessarily comes at the expense of the region that evolves towards the sexual diploid life cycle, which is maintained despite costs of sex albeit with a lower value of *σ*_d_. As expected, introducing an intrinsic advantage to haploid clonal reproduction further increases the basin of attraction of asexual haploidy, the predicted limits of the basins of attraction being confirmed by our simulation results (Figure 3e-f).

### Effects of partial selfing

Evolutionary trajectories under partial selfing (*α =* 0.5) are shown on Figure 4. Selfing has several important effects on the evolution of *σ*_h_ and *σ*_d_. A first is that it increases the basin of attraction of the asexual haploid equilibrium line, in agreement with the general result that selfing increases selection for haploidy [37]. This can be seen, for example, by comparing Figures 3b–f with Figures 4b–f. A second effect is that, in the case of weakly selected deleterious alleles (*s =* 0.01 on Figure 4a), trajectories can converge either to a sexual equilibrium point at which *σ*_d_ is greatly increased compared with the outcrossing case (Figure 3a), or to the asexual diploid line at *σ*_d_ *=* 0. The increased value of *σ*_d_ at the sexual equilibrium is predicted by our two-locus model, and stems from the negative association between modifier alleles increasing *σ*_d_ and homozygosity at selected loci (*D*_*ma,a*_ *<* 0, equation 10). However, convergence towards diploid asexuality is not predicted by the two-locus model: instead, it predicts the existence of a second stable equilibrium at low *σ*_d_, the two sexual equilibria being separated by an unstable equilibrium point (as can be seen on Figure S1c for *σ*_h_ *=* 1). As shown in the Supplementary Material, we found that under partial selfing, more accurate analytical predictions can be obtained by taking into account the effect of identity disequilibria between selected loci on *D*_*ma,a*_ (this effect is included in the predicted trajectories shown on Figures 4 and S3). When *σ*_d_ is high, the main effect of identity disequilibria is to make *D*_*ma,a*_ less negative and more positive (see Figure S7), thus reducing selection for increased values of *σ*_d_ caused by the term in *D*_*ma,a*_ in equation 1. This is mostly due to the fact that identity disequilibria between selected loci reinforce selection against *aa* individuals (as they tend to be homozygous at other selected loci), leading to a faster decrease in frequency of those individuals during periods of diploid clonal reproduction. A modifier allele *m* increasing *σ*_d_ generates new *aa* individuals through sex and selfing, contributing positively to *D*_*ma,a*_. When *σ*_d_ is low, however, Figure S7 shows that identity disequilibria between selected loci have the opposite effect, contributing negatively to *D*_*ma,a*_. In the low *σ*_d_ regime, this selects for lower values of *σ*_d_, due to the fact that negative *D*_*ma,a*_ reduces the efficiency of selection against deleterious alleles. Overall, identity disequilibria between selected loci thus tend to reduce selection for sex in diploids, their effect becoming more important as the deleterious mutation rate *U* increases (see Figure S7). For *U =* 0.05, their effect on evolutionary trajectories can be seen mostly for *s =* 0.01 when *σ*_h_ is high and *σ*_d_ is low (compare the lower-right corners of Figure 4a and Figure S4a). For *U =* 0.1, however, the high-*σ*_d_ equilibrium predicted by the two-locus model (due to the effect of negative *D*_*ma,a*_) disappears when the effect of identity disequilibria on *D*_*ma,a*_ is taken into account (compare Figure S5c and e). This shows that the increased selection for sex caused by weakly selected, partially recessive deleterious alleles under partial selfing only occurs as long as the deleterious mutation rate *U* is not too high.

The increased basin of attraction of haploid asexuality in the presence of small costs to sexual reproduction and/or and advantage to haploid clonality is more marked under selfing than under outcrossing (compare Figures 3c–f with Figures 4c–f). When *s =* 0.1 and *α =* 0.5, all trajectories converge to this equilibrium, while for *s =* 0.01 some trajectories are predicted to converge to diploid asexuality. These results show that costly sex may be more difficult to maintain under partial selfing than under outcrossing. Simulation results confirm these analytical predictions. When populations converge to the asexual diploid line at *σ*_d_ *=* 0 in the simulations, small positive values of *σ*_d_ are maintained during some time, which may be due to recurrent mutation at the *σ*_d_ modifier locus and/or to selection for sex due to the Hill-Robertson effect, or to higher-order associations between selected loci. However, several trajectories led to very low values of *σ*_d_, causing deleterious mutations to accumulate in the heterozygous state and the simulation program to crash.

Discrepancies between the analytical and simulation results appear when the initial conditions are close to the boundary where the selection gradient for *σ*_h_ changes sign (for example, the trajectory starting from *σ*_d_ *= σ*_h_ *=* 0.5, marked with a black star in Figure 4b). Here, selection on alleles altering *σ*_h_ is weak (the selection gradient is 0 at the point where it changes sign), facilitating the coexistence of alleles coding for values of *σ*_h_ either side of the boundary. From here, branching can occur such that the population splits into two subpopulations (Figure S6), where the population with *σ*_h_ lower than the boundary is selected to further decrease it, while the population with higher *σ*_h_ is selected to further increase it. This results in a competition between a sexual population and an asexual haploid population. The asexual haploid population eventually displaces the sexual population, likely because the asexual haploid population has higher mean fitness.

## Discussion

Two fundamental, interrelated features of eukaryotic life cycles are the ploidy level of individuals and the frequency of sexual events. Previous models have explored the selective forces acting on the evolution of each of these aspects, assuming that the other is fixed. They showed, in particular, that both ploidy and sex have important consequences on how genetic variation at selected loci may affect the average fitness of individuals, and on the efficiency of natural selection acting on this variation (e.g., [7, 8, 17, 34, 37, 44]). These effects may in turn favour a prolonged haploid or diploid phase, and/or a higher or lower rate of sex. In this article, we model the joint evolution of sex and ploidy by considering a population in which haploid and diploid individuals coexist and can both reproduce clonally, and where investment in sex (i.e., meiosis and spore production in diploids at a rate *σ*_d_, gamete production and syngamy in haploids at a rate *σ*_h_) can evolve independently in these two types of individuals. In our model, the reproductive success of individuals is affected by intrinsic differences in productivity associated with the different reproductive modes, and by deleterious mutations segregating at linked loci. The results obtained here open new perspectives on the evolution of life cycles and on the evolution of sex.

In randomly mating populations, our results show that the effect of deleterious mutations on the coevolution of *σ*_d_ and *σ*_h_ is mainly driven by selection on ploidy. When sex is sufficiently frequent (*σ*_d_, *σ*_h_ not too low), the frequency of deleterious alleles is similar in haploids and diploids, so that diploids have a higher mean fitness than haploids when deleterious alleles are partially recessive [32, 34]. This masking advantage of diploidy favours the evolution of lower values of *σ*_d_ (increased rate of clonality in diploids) and higher values of *σ* _h_ (increased rate of gamete production in haploids), so that the population is expected to evolve towards a high frequency of clonally reproducing diploids. However, diploidy reduces the efficiency of selection against deleterious alleles, so that the mutation load is lower in lineages that stay haploid for longer [34, 37]. This purging advantage of haploidy favours the evolution of higher values of *σ*_d_ and lower values of *σ*_h_, its importance relative to the masking advantage of diploidy increasing as selection against deleterious alleles becomes stronger, and as the rate of sex decreases (i.e., when *σ*_d_ or *σ*_h_ becomes small). As a result, a population in which haploids already reproduce clonally at a high rate (*σ*_h_ low) tends to evolve towards haploid asexuality (*σ*_h_ *=* 0), in particular when selection against deleterious alleles is strong, so that purging occurs rapidly. When *σ*_h_ is not initially low, the population evolves towards a predominantly diploid life cycle due to the masking advantage of diploidy. In this case, however, sex is maintained due to the purging advantage of haploidy, whose importance increases with the rate of clonality of diploids, preventing *σ*_d_ from reaching zero. This leads to an evolutionary equilibrium at which diploids reproduce clonally, but occasionally undergo meiosis to generate haploid individuals that immediately produce gametes that form new diploids, after a single round of haploid selection (*σ*_h_ *=* 1).

These evolutionary dynamics differ from those obtained in classical models of ploidy evolution assuming a constant rate of sex and considering modifier loci that affect the timing of meiosis relative to syngamy (e.g., [34, 36]). Because the rate of sex is fixed in these models, evolution typically proceeds towards life cycles in which selection either occurs only during the diploid or during the haploid phase (depending on parameter values), independently of initial conditions (unless additional ingredients favouring haplodiplontic life cycles are introduced, such as niche differentiation between haploids and diploids, e.g., [39, 40]). In our model, by contrast, the average ploidy level of individuals is controlled by the relative rates of clonal reproduction of haploids and diploids, so that selection to maintain haploid selection increases with the relative proportion of time spent in the diploid phase of the life cycle (i.e., as the rate of clonal reproduction in diploids increases). It is interesting to note that in this case, the sexual cycle is maintained due to the combined effects of the masking advantage of diploidy and of the purging advantage of haploidy, independently of the effect of sex on genetic associations within or between selected loci. As shown by Otto [17], clonal reproduction in diploids generates an excess of heterozygosity at selected loci when deleterious alleles are partially recessive. Therefore, a modifier allele increasing the rate of sex tends to restore homozygosity at those loci, increasing the efficiency of selection against deleterious mutations. This can favour the maintenance of sex provided that deleterious alleles are not too recessive, so that the short-term cost of generating homozygous mutants is not too strong [17]. However, this advantage of sex is of order 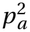(where *p*_*a*_ is the frequency of deleterious alleles, since homozygous mutants occur at a rate 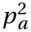 under random mating) and is thus very low when *p*_*a*_ is small. By contrast, the benefit of exposing deleterious alleles to haploid selection is of order *p*_*a*_, and thus significantly greater.

To our knowledge, the hypothesis that alternating between a diploid and a haploid phase is advantageous (by combining the benefits of masking and purging deleterious mutations) and thereby favours the maintenance of sex was proposed verbally by Hörandl [45], but never formally explored. Indeed, models on the evolution of sex typically assume that selection occurs either during the haploid or diploid phase of the life cycle, but not both (e.g., [16–18, 41, 46, 47]). This hypothesis implies that a substantial proportion of genes must be expressed during the haploid phase of the life cycle, for purging by haploid selection to be possible. This is probably true in many unicellular organisms (e.g., [48, 49]) as well as in flowering plants, since one-third to one-half of the genes may be expressed in the pollen [50]. Haploid selection may thus possibly play a role in the maintenance of sex in these organisms. In animals, gene expression has traditionally been considered absent in gametes (but see [51]). However, recent empirical evidence of post-meiotic transcription in male gametes is challenging this long-standing view (e.g., [52–54]), indicating that haploid selection may also generate an advantage for sexual reproduction, although probably to a lower extent than in unicellular organisms or in plants. Haploid selection may also possibly reinforce the selective advantage of fitness-associated sex in facultatively sexual species, increasing the probability that individuals reproduce sexually when their fitness is lower [55, 56]. Indeed, the benefits of haploid selection may be greater in diploid individuals carrying a higher number of deleterious alleles in the heterozygous state, potentially favouring higher rates of sex in those individuals. This hypothesis warrants further investigation.

Our model shows that the basin of attraction of haploid asexuality tends to increase in the presence of self-fertilization: this is consistent with the results obtained by Otto and Marks [37], showing that selfing tends to favour haploidy by decreasing the masking advantage of diploidy, and by increasing the magnitude of the negative LD between alleles coding for a prolonged haploid phase and deleterious alleles. In the case of modifiers affecting investment in sex in diploids (*σ*_d_), another important effect of selfing is that selection driven by the effect of sex on heterozygosity/homozygosity may become as strong as selection driven by the effect of ploidy. As previously shown by Otto [17] in a model where selection only occurs during the diploid phase of the life cycle, we found that under partial selfing, a modifier coding for a higher rate of sex may either increase or decrease heterozygosity depending on parameter values. When sex is frequent and/or selection against deleterious alleles is weak, the modifier tends to increase heterozygosity, and thus benefits from a short-term advantage when deleterious alleles are partially recessive, since heterozygotes have a higher mean fitness than homozygotes. This effect can significantly increase the rate of sex at the equilibrium for which sex is maintained and clonal reproduction only occurs in the diploid phase. Conversely, when sex is rare and/or selection against deleterious alleles is strong, a modifier coding for a higher rate of sex tends to increase homozygosity, and thus suffers from a short-term cost caused by the exposure of partially recessive deleterious alleles. In this regime, the longer term advantage stemming from a more efficient purging plays a significant role and may nevertheless favour sex. However, our analysis also shows that under partial selfing, the effects of interactions between selected loci may become important as soon as the deleterious mutation rate *U* per genome is not small. In particular, when sex is frequent, identity disequilibria between selected loci can reduce or even reverse the short-term benefit of increasing heterozygosity. Overall, our results indicate that when *U ≈* 0.1 or more, sex may be more difficult to maintain in partially selfing than in outcrossing populations, particularly when deleterious alleles have weak fitness effects.

Our analytical model does not consider selection for sex caused by recombination between selected loci. The fact that the evolutionary dynamics observed in the multilocus simulations generally match our analytical predictions indicates that the effect of selection for recombination may often stay minor, at least for the parameter values explored here. Still, selection for recombination may possibly explain why the equilibrium rate of sex observed in our simulations under outcrossing and *s =* 0.01 (Figure S2a, c, e, for trajectories converging to the lower-right corner) is higher than the analytical prediction. Similarly, a low rate of sex is maintained in simulated populations converging to the haploid asexual line, which may either be due to selection for recombination caused by the Hill-Robertson effect between selected loci [13, 15, 46] or to recurrent mutation at the modifier locus affecting *σ*_h_. Similarly, in our simulations with partial selfing, a low rate of sex is often maintained in trajectories converging to the diploid asexual line. However, when these trajectories come too close to *σ*_d_ *=* 0, deleterious mutations tend to accumulate in the heterozygous state due to the lack of recombination, preventing the rate of sex from increasing again, as sexually produced offspring then suffer from a strong segregation load. This irreversible spread of asexual mutants in diploid populations was also observed in the simulations of [18], in a model without haploid selection.

Our model relies on several simplifying assumptions that are worth recalling. In particular, we supposed that deleterious alleles have the same effect in haploids and homozygous diploids. However, previous results indicate that when these effects differ, the *s* (1 − 2*h*) factor that appears in the expression of the masking advantage of diploidy (equation 3) becomes *s*_h_ *−*2*hs*_d_ (where *s*_h_ and *s*_d_ are the fitness effects of mutations in haploids and homozygous diploids), while the *s* (1 *−h*) factor that appears in the expression of the purging advantage of haploidy (equation 9) becomes *s*_h_*−hs*_d_ [38, 40], which should also hold in our model. We also assumed that haploids and diploids share the same ecological niche and compete against each other. Previous models have shown that niche differentiation between haploids and diploids may favour the maintenance of haplodiplontic life cycles [39, 40], and it would be interesting to explore whether this is also true in our model, or whether it may lead to the coexistence of two isolated populations of clonally reproducing haploids and diploids. Another possible extension of our model would consist in considering populations adapting to a changing environment. In randomly mating populations, selection on sex modifiers through their effect on heterozygosity/homozygosity at selected loci may play a more important role in this situation than at mutation-selection balance, due to the higher level of polymorphism at loci segregating for beneficial alleles. Additionally, models of selection on quantitative traits under a shifting optimum typically generate negative epistasis between beneficial alleles, thereby strengthening selection for recombination [11, 57, 58]. Finally, it would be interesting to investigate how our results extend to multicellular organisms exhibiting different degrees of development during the haploid and diploid phases. The duration of these developmental phases may have effects analogous to those of clonal reproduction in our model, although the scale at which competition takes place would differ. Multicellularity also introduces additional mechanisms that could influence the evolution of ploidy, notably the elimination of deleterious alleles through intraorganismal selection [59], as well as a potential advantage of diploidy through the masking of deleterious somatic mutations [60, 61]. Incorporating the effects of multicellular development into our framework would therefore provide a more comprehensive understanding of the evolution of life cycles and reproductive systems.

## Model and Methods

### Life cycle and genetic architecture

We model a large (effectively infinite) population with nonoverlapping generations, in which every individual is either haploid or diploid. The life cycle consists of a single bout of reproduction to produce juveniles, followed by mutation, and finally the recruitment of juveniles in proportion to their frequency to form the population of adults at the beginning of the next generation. Individuals allocate their reproductive resources to one of two modes: either asexual reproduction (producing offspring of the same ploidy), or through the sexual cycle (producing offspring of the other ploidy). Specifically, a diploid individual *i* allocates a proportion 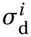 (depending on its genotype at a modifier locus) of resources to sexual reproduction, meiotically producing spores that develop into haploid juveniles. A haploid individual *i* allocates a proportion 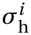 (also depending on its genotype at another modifier locus) of resources to sexual reproduction, producing gametes that fuse with other gametes to form diploid juveniles. Of a haploid’s allocation to sexual reproduction, a proportion 1 *−α* is used for outcrossing (fusing at random with another gamete), while the remaining proportion *α* is used for self-fertilisation. Since self-fertilisation occurs among the gametes produced by a single haploid individual (intragametophytic selfing), it produces completely homozygous diploids. Otherwise, haploid and diploid individuals allocate a proportion 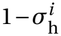 or 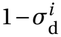 of their resources to asexual (clonal) reproduction. Our model applies equally to the case where *σ*_h_ and *σ*_d_ represent probabilities to enter the sexual cycle (rather than reproduce asexually), which would be more applicable to the life cycles of unicellular organisms. At each modifier locus, an allele *M*_*j*_ codes for a baseline rate of reproduction through the sexual pathway *σ*_*j*_. At the first locus, a modifier allele *m*_d_ codes for a higher *σ*_d_, while at the second locus an allele *m*_h_ codes for a higher *σ*_h_. To simplify the notation, we will often write each of these alleles as *M* or *m* and make the particular modifier allele being discussed clear. The effects of the different modifier genotypes on 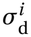 and 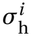 are summarised in Table 1. If *m* increases *σ*_d_, a diploid individual *i* with genotype *MM, Mm*, or *mm* has allocation to spore production 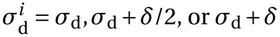 (*σ*_h_ is unaffected). Otherwise, if *m* increases *σ*_h_ then a haploid individual *i* with genotype *M* or *m* has allocation to gamete production 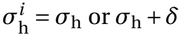 (*σ*_d_ is unaffected).

The reproductive output of an individual *i* is determined by two factors (see Figure 1 for an overview of the model life cycle). Firstly, we allow for differences in the relative productivity of individuals of ploidy *i* in producing offspring of ploidy *j*, which is captured by the parameters *ϕ*_*ij*_. These parameters allow us to include factors such as a cost to meiosis (through *ϕ*_dh_), a cost to gamete search (through *ϕ*_hd_), and account for differences in the productivity of mitotic reproduction between haploid and diploid individuals (*ϕ*_hh_ vs. *ϕ*_dd_). For analytical tractability we assume small differences in productivity, such that all *ϕ*_*ij*_ only deviate from 1 by a small amount. Secondly, a deleterious allele *a* at a third locus affects the overall reproductive output of individuals. The wild-type allele at this selected locus is denoted *A*, and mutates to *a* at a rate *µ*. The reproductive output of a diploid individual *i* with genotype *AA, Aa*, or *aa* is multiplied by 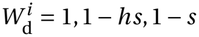, while the reproductive output of a haploid individual with genotype *A* or *a* is multiplied by 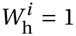 or 1 − *s* (see Table 1; allele *a* has thus the same effect in haploids and homozygous diploids). We assume that *µ ≪ sh*, so that allele *a* stays at low frequency, and back mutation from *a* to *A* can be neglected. Accounting for the effects of genotype and fecundity differences, the total reproductive output of a diploid individual *i* is given by 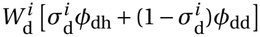, while the total reproductive output of a haploid individual *i* is 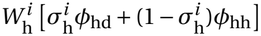.

We are interested in the coevolution of *σ*_d_ and *σ*_h_, whose values jointly determine the frequency of sexual events and the average ploidy level of individuals. We assume that modifier alleles have small effects (*δ* small), and neglect terms of order *δ*^2^. To leading order, it is thus sufficient to compute the change in frequency of each modifier allele *m* assuming that allele *M* is fixed at the other modifier locus. Therefore, the three-locus model is analyzed as two two-locus models, each comprising a selected locus with deleterious allele *a*, and a locus that modifies either *σ*_h_ or *σ*_d_. Recombination between the two loci occurs during meiosis with probability *r*; as explained below, the results can then be extrapolated to the case where deleterious mutations occur over a whole genome. From any pair of baseline values of *σ*_d_ and *σ*_h_, these two-locus models can be used to assess whether selection favours increasing or decreasing *σ*_d_ and *σ*_h_, allowing us to predict evolutionary trajectories in the (*σ*_h_, *σ*_d_) plane.

### Multilocus methods

In each model the population can be described by the two-locus genotype frequencies across diploids and haploids, leading to 13 independent variables. Another possible set of variables corresponds to allele frequencies and genetic associations — that is, generalised covariances between the presence of alleles at different loci and/or on different chromosomes within individuals (e.g. linkage disequilibrium or excess homozygosity). Using these variables is useful as it allows one to decompose changes in allele frequencies into direct and indirect selective effects, and use separation of timescales arguments to simplify the algebra [62, 63]. To obtain a single average allele frequency across haploids and diploids, we weight allele frequencies by the class reproductive value of each stage [64] — its expected genetic contribution to future generations, scaled so that the haploid and diploid reproductive values sum to one. Importantly, allele frequencies weighted in this way do not change over time when the allele behaves neutrally. Defining reproductive values for diploids and haploids as *θ*_d_ and *θ*_h_ *=* 1 *−θ*_d_, the weighted frequency of allele *u* is 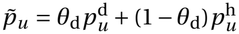 (for *u = m, a*, where 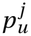 is the frequency of allele *u* among individuals of ploidy *j*). These reproductive values can be computed in terms of the model’s parameters, as shown in the Supplementary Material. The difference between ploidy-specific frequencies of allele *u* is 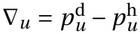, and the proportion of the population that is diploid is denoted *f*_d_. Finally, genetic associations between sets of alleles (or haplotypes) *U* and *V ∈* {∅,{*m*},{*a*},{*m, a*}} in diploids are written *D*_*U,V*_ (where alleles in the sets *U* and *V* are present on different chromosomes of a diploid), while the only genetic association in haploids is *D*_{*m,a*}_ (see Supplementary Material for more details). To simplify the notation, associations measured in diploids will always have exactly two sets in the subscript, whereas associations measured in haploids will always have exactly one, and we drop much of the set notation so that we can write associations such as *D*_{*m,a*},{*a*}_ as *D*_*ma,a*_. The complete list of variables is 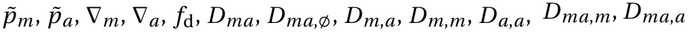 and *D*_*ma,ma*_ (13 variables). The associations *D*_*ma*_ and *D*_*ma*,∅_ describe whether alleles *m* and *a* tend to be found on the same chromosome more often than expected (linkage disequilibrium) among haploids and diploids (respectively), while *D*_*m,a*_ describes whether *m* on one chromosome tends to be found with *a* on the other. Excess homozygosity at each locus is described by associations *D*_*m,m*_ and *D*_*a,a*_, while *D*_*ma,ma*_ captures any excess of double homozygotes. Finally, *D*_*ma,m*_ describes whether *a* tends to be found more frequently than *A* with homozygotes at the modifier locus, and *D*_*ma,a*_ whether *m* tends to be found more frequently than *M* with homozygotes at the selected locus.

Our approach is as follows: first, we derive expressions for the change in frequency of allele *m*_*i*_ (*i = h* or *d*) over one generation, to the first order in *δ* and in the frequency of the deleterious allele 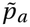, in terms of allele frequencies and genetic associations in the parental generation. These expressions are then simplified using a quasi-linkage equilibrium (QLE) approximation. This separation of timescales approach can be used when genetic associations reach an equilibrium much faster than allele frequencies do [62, 65], so that genetic associations can be expressed in terms of allele frequencies and of the parameters of the model. In general, this requires that effective rates of sex and recombination are large relative to the strength of selection at each locus. However, once the deleterious allele *a* has reached mutation-selection balance, assuming that the modifier effect is weak relative to the rate at which genetic associations decay (*δ ≪ rσ*_d_*σ*_h_ for *D*_*ma*_ and *D*_*ma*,∅_, *δ ≪ σ*_d_ for the other associations) is sufficient for the QLE to hold, without any further assumption of the order of magnitude of *s* relative to *rσ*_d_*σ*_h_ or *σ*_d_ [21, 41, 66]. Replacing genetic associations by their QLE expressions, the change in frequency of allele *m*_*i*_ takes the form 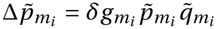, where 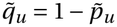, and where the “selection gradient” 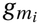 is a function of model parameters that captures directional selection on *m*_*i*_. Then, given initial values of *σ*_h_ and *σ*_d_, the direction of evolution from this point is the vector of selection gradients 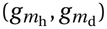 evaluated at these initial values.

### Extrapolation to a whole genome

Each two-locus model can be extrapolated to capture the overall effect of deleterious mutations occurring at a rate *U* per haploid genome per generation. In this case, we assume that the genome consists in a single linear chromosome with genetic map length *R* (average number of crossovers per chromosome at meiosis) and that mutations and crossovers occur uniformly and independently of one another along the chromosome. The modifier loci controlling *σ*_d_ and *σ*_h_ are positioned 1/3 and 2/3 along the length of the chromosome. As explained in the Supplementary Material, the overall effect of deleterious mutations on the change in frequency of modifier alleles can be obtained by integrating the results of the two-locus models along the chromosome (note that this neglects the possible effect of associations between deleterious alleles at different loci). When the chromosome map length is sufficiently large (we use *R =* 10 Morgans in order to mimic a genome with multiple chromosomes), the results are generally very similar to those obtained when assuming free recombination among all loci. We compared the predictions obtained from this whole-genome extrapolation to the results of individual-based multilocus simulations; full details of the simulation method are given in the Appendix.

## Data availability

C++ code used for the simulations and a Mathematica notebook containing further derivations can be found at doi.org/10.5281/zenodo.24978354.

## Acknowledgements

We acknowledge funding from the Gordon & Betty Moore Foundation (GBMF11489).

## References

[1] G. Bell. “The comparative biology of the alternation of generations”. Lectures of Mathematics for Life Sciences 25 (1994), pp. 1–26.

[2] M. Valero et al. “Evolution of Alternation of Haploid and Diploid Phases in Life Cycles”. Trends in Ecology & Evolution 7.1 (1992), pp. 25–29.

[3] B. K. Mable and S. P. Otto. “The Evolution of Life Cycles with Haploid and Diploid Phases”. BioEssays 20.6 (1998), pp. 453–462.

[4] S. P. Otto and A. C. Gerstein. “The Evolution of Haploidy and Diploidy”. Current Biology 18.24 (2008), R1121–R1124.

[5] G. Bell. “The evolution of the life cycle of brown seaweeds”. Biological Journal of the Linnean Society 60 (1997), pp. 21–38.

[6] S. M. Coelho et al. “Complex Life Cycles of Multicellular Eukaryotes: New Approaches Based on the Use of Model Organisms”. Gene. Marine Genomics 406.1 (2007), pp. 152–170.

[7] S. P. Otto. “The Evolutionary Enigma of Sex”. The American naturalist 174 Suppl 1 (2009), S1–S14.

[8] M. Hartfield and P. Keightley. “Current hypotheses regarding the evolution of sex and recombination”. Integrative Zoology 7 (2012), pp. 192–209.

[9] J. Felsenstein. “The Evolutionary Advantage of Recombination”. Genetics 78.2 (1974), pp. 737–756.

[10] B. Charlesworth. “Mutation-selection balance and the evolutionary advantage of sex and recombination”. Genetical Research (Cambridge) 55 (1990), pp. 199–221.

[11] N. H. Barton. “A General Model for the Evolution of Recombination”. Genetics Research 65.2 (1995), pp. 123–144.

[12] W. G. Hill and A. Robertson. “The Effect of Linkage on Limits to Artificial Selection”. Genetical Research 8.3 (1966), pp. 269–294.

[13] N. H. Barton and S. P. Otto. “Evolution of Recombination Due to Random Drift”. Genetics 169.4 (2005), pp. 2353–2370.

[14] S. P. Otto. “Selective Interference and the Evolution of Sex”. Journal of Heredity 112.1 (2021), pp. 9–18.

[15] D. Roze. “A Simple Expression for the Strength of Selection on Recombination Generated by Interference among Mutations”. Proceedings of the National Academy of Sciences 118.19 (2021), e2022805118.

[16] M. K. Uyenoyama and B. O. Bengtsson. “On the Origin of Meiotic Reproduction: A Genetic Modifier Model.” Genetics 123.4 (1989), pp. 873–885.

[17] S. P. Otto. “The Advantages of Segregation and the Evolution of Sex”. Genetics 164.3 (2003), pp. 1099–1118.

[18] D. Roze and R. E. Michod. “Deleterious Mutations and Selection for Sex in Finite Diploid Populations”. Genetics 184.4 (2010), pp. 1095–1112.

[19] L. Fouqueau and D. Roze. “Deleterious mutations and selection for sex in spatially structured, diploid populations”. Evolution 79 (2025), pp. 2167–2180.

[20] D. Roze and T. Lenormand. “Self-Fertilization and the Evolution of Recombination”. Genetics 170.2 (2005), pp. 841–857.

[21] R. Stetsenko and D. Roze. “The Evolution of Recombination in Self-Fertilizing Organisms”. Genetics 222.1 (2022), iyac114.

[22] T. Lenormand and S. P. Otto. “The Evolution of Recombination in a Heterogeneous Environment”. Genetics 156.1 (2000), pp. 423–438.

[23] S. Gandon and S. P. Otto. “The evolution of sex and recombination in response to abiotic or coevolutionary fluctuations in epistasis”. Genetics 175 (2007), pp. 1835–1863.

[24] A. F. Agrawal and S. E. S. P. Otto. “Spatial Heterogeneity and the Evolution of Sex in Diploids”. The American Naturalist 174.S1 (2009), S54–S70.

[25] M. Salathé, R. D. Kouyos, and S. Bonhoeffer. “On the causes of selection for recombination underlying the Red Queen hypothesis”. The American Naturalist 174 (2009), S31–S42.

[26] T. Cavalier-Smith. “Nuclear volume control by nucleoskeletal DNA, selection for cell volume and cell growth rate, and the solution of the DNA C-value paradox”. Journal of Cell Biology 34 (1978), pp. 247–278.

[27] W. M. J. Lewis. “Nutrient scarcity as an evolutionary cause of haploidy”. The American Naturalist 125 (1985), pp. 692–701.

[28] K. Bessho, Y. Iwasa, and T. Day. “The Evolutionary Advantage of Haploid versus Diploid Microbes in Nutrient-Poor Environments”. Journal of Theoretical Biology 383 (2015), pp. 116–129.

[29] R. E. Michod and T. Gayley. “Genetic error, heterozygosity and the evolution of the sexual life cycle”. Lectures of Mathematics for Life Sciences 25 (1994), pp. 97–120.

[30] D. L. Halligan and P. D. Keightley. “Spontaneous mutation accumulation studies in evolutionary genetics”. Annual Review of Ecology, Evolution, and Systematics 40 (2009), pp. 151–172.

[31] F. Manna et al. “The high-throughput yeast deletion fitness data and the theories of dominance”. Journal of Evolutionary Biology 25 (2012), pp. 892–903.

[32] V. Perrot, S. Richerd, and M. Valéro. “Transition from Haploidy to Diploidy”. Nature 351.6324 (1991), pp. 315–317.

[33] B. O. Bengtsson. “Deleterious Mutations and the Origin of the Meiotic Ploidy Cycle.” Genetics 131.3 (1992), pp. 741–744.

[34] S. P. Otto and D. B. Goldstein. “Recombination and the Evolution of Diploidy.” Genetics 131.3 (1992), pp. 745–751.

[35] S. L. Nuismer and S. P. Otto. “Host–Parasite Interactions and the Evolution of Ploidy”. Proceedings of the National Academy of Sciences 101.30 (2004), pp. 11036–11039.

[36] C. D. Jenkins and M. Kirkpatrick. “Deleterious Mutation and the Evolution of Genetic Life Cycles”. Evolution 49.3 (1995), pp. 512–520.

[37] S. P. Otto and J. C. Marks. “Mating Systems and the Evolutionary Transition between Haploidy and Diploidy”. Biological Journal of the Linnean Society 57.3 (1996), pp. 197–218.

[38] M. F. Scott and M. Rescan. “Evolution of Haploid–Diploid Life Cycles When Haploid and Diploid Fitnesses Are Not Equal”. Evolution 71.2 (2017), pp. 215–226.

[39] J. S. Hughes and S. P. Otto. “Ecology and the Evolution of Biphasic Life Cycles”. The American Naturalist 154.3 (1999), pp. 306–320.

[40] M. Rescan, T. Lenormand, and D. Roze. “Interactions between Genetic and Ecological Effects on the Evolution of Life Cycles”. The American Naturalist 187.1 (2016), pp. 19–34.

[41] D. Roze. “Selection for Sex in Finite Populations”. Journal of Evolutionary Biology 27.7 (2014), pp. 1304–1322.

[42] S. Glémin and J. Ronfort. “Adaptation and maladaptation in selfing in outcrossing species: new mutations versus standing variation”. Evolution 67 (2013), pp. 225–240.

[43] M. Nordborg. “Structured coalescent processes on different time scales”. Genetics 146 (1997), pp. 1501–1514.

[44] A. F. Agrawal. “Evolution of sex: why do organisms shuffle their genotypes?” Current Biology 16 (2006), R696–R704.

[45] E. Hörandl. “A combinational theory for maintenance of sex”. Heredity 103 (2009), pp. 445–457.

[46] P. D. Keightley and S. P. Otto. “Interference among Deleterious Mutations Favours Sex and Recombination in Finite Populations”. Nature 443.7107 (2006), pp. 89–92.

[47] D. Roze and S. P. Otto. “Differential Selection Between the Sexes and Selection for Sex”. Evolution 66.2 (2012), pp. 558–574.

[48] T. Galitski et al. “Ploidy regulation of gene expression”. Science 285 (1999), pp. 251–254.

[49] P. von Dassow et al. “Transcriptome analysis of functional differentiation between haploid and diploid cells of Emiliania huxleyi, a globally significant photosynthetic calcifying cell”. Genome Biology 10 (2009), R114.

[50] V. Walbot and M. M. S. Evans. “Unique features of the plant life cycle and their consequences”. Nature Reviews Genetics 4 (2003), pp. 369–379.

[51] S. B. Joseph and M. Kirkpatrick. “Haploid selection in animals”. Trends in Ecology and Evolution 19 (2004), pp. 592–597.

[52] S. Immler and S. P. Otto. “The Evolutionary Consequences of Selection at the Haploid Gametic Stage”. The American Naturalist 192.2 (2018), pp. 241–249.

[53] S. Immler. “Haploid selection in “diploid” organisms”. Annual Reviews in Ecology, Evolution and Systematics 50 (2019), pp. 219–236.

[54] R. A. Lymbery, F. Garcia-Gonzalez, and J. P. Evans. “Silent cells? Potential for context dependent gene expression in mature sperm”. Proceedings of the Royal Society of London B 292 (2025), p. 20241516.

[55] L. Hadany and S. P. Otto. “The evolution of condition-dependent sex in the face of high costs”. Genetics 176 (2007), pp. 1713–1727.

[56] L. Hadany and S. P. Otto. “Condition-dependent sex and the rate of adaptation”. The American Naturalist 174 (2009), S71–S78.

[57] B. Charlesworth. “Directional selection and the evolution of sex and recombination”. Genetical Research 61 (1993), pp. 205–224.

[58] S. P. Otto and Y. Michalakis. “The evolution of recombination in changing environments”. Trends in Ecology and Evolution 13.4 (1998), pp. 145–151.

[59] S. P. Otto and M. E. Orive. “Evolutionary Consequences of Mutation and Selection within an Individual.” Genetics 141.3 (1995), pp. 1173–1187.

[60] J. F. Crow and M. Kimura. “Evolution in sexual and asexual populations”. The American Naturalist 99 (1965), pp. 439–450.

[61] H. A. Orr. “Somatic mutation favors the evolution of diploidy”. Genetics 139 (1995), pp. 1441–1447.

[62] N. H. Barton and M. Turelli. “Natural and Sexual Selection on Many Loci.” Genetics 127.1 (1991), pp. 229–255.

[63] M. Kirkpatrick, T. Johnson, and N. Barton. “General Models of Multilocus Evolution”. Genetics 161.4 (2002), pp. 1727–1750.

[64] P. D. Taylor. “Allele-Frequency Change in a Class-Structured Population”. The American Naturalist 135.1 (1990), pp. 95–106.

[65] T. Nagylaki. “The Evolution of Multilocus Systems under Weak Selection.” Genetics 134.2 (1993), pp. 627–647.

[66] C. Gervais and D. Roze. “Mutation Rate Evolution in Partially Selfing and Partially Asexual Organisms”. Genetics 207.4 (2017), pp. 1561–1575.

