## Supplementary Materials for "The coevolution of sex and ploidy"

We provide here the derivations leading to the results shown in the main text, and details about our individual-base simulation program (at the end). Expressions for the change in weighted frequency of alleles modifying $\sigma_{\mathrm{h}}$ or $\sigma_{\mathrm{d}}$ over one generation are computed to the first order in their effect $\delta$ and in the weighted frequency $\tilde{p}_a$ of the deleterious allele $a$. These expressions can be used to determine the component of directional selection on modifier alleles in each case. Through the repeated introduction of modifier alleles, the population evolves towards an equilibrium where directional selection on both types of modifier allele is zero, or towards a boundary where $\sigma_i = 0$ or 1.

#### Modelling framework

To derive expressions for the change in allele frequency, we use the multilocus modelling framework introduced by Barton and Turelli [1] and Kirkpatrick, Johnson, and Barton [2]. In this framework, the presence or absence of an allele on each chromosome within an individual is described by an indicator variable. For a diploid individual $i$, define $X^i_{u,\varnothing}$ as the indicator variable equal to 1 if the individual carries allele $u$ on its maternally inherited chromosome and 0 otherwise, and $X^i_{\varnothing,u}$ similarly for its paternally inherited chromosome. Here “maternally” and “paternally” are only used to differentiate the two haplotypes of a diploid, as the model assumes that haploid individuals are hermaphroditic and does not include any asymmetry between female and male gametes. Analogously, we define $X^i_u$ for haploid individuals, where $X^i_u = 1$ if the individual $i$ carries allele $u$ and 0 otherwise.

Allele frequencies and genetic associations can be written in terms of moments of these indicator variables. The frequency of allele $u$ within individuals of each ploidy can be found by averaging indicator variables across all individuals of that ploidy:

$$
\begin{aligned}
p_u^{\mathrm{d}} &= \mathbb{E}^{\mathrm{d}}\left[\frac{X^i_{u,\varnothing} + X^i_{\varnothing,u}}{2}\right] = \mathbb{E}^{\mathrm{d}}\left[X^i_{u,\varnothing}\right], \\
p_u^{\mathrm{h}} &= \mathbb{E}^{\mathrm{h}}\left[X^i_u\right],
\end{aligned}
\tag{S1}
$$

where $\mathbb{E}^{\mathrm{d}}$ and $\mathbb{E}^{\mathrm{h}}$ stand for the averages over all diploid and haploid individuals, respectively. Genetic associations are more conveniently expressed in terms of “centred” variables. If $U$ and $V$ are sets (where one is possibly empty) of alleles on the maternally and paternally inherited chromosome respectively, the associated centred variable for a diploid individual $i$ is $Z^i_{U,V} = \prod^{u \in U} (X^i_{u,\emptyset} - p^{\mathrm{d}}_u) \prod^{v \in V} (X^i_{\emptyset,v} - p^{\mathrm{d}}_v)$, where $u$ and $v$ range over the alleles in $U$ and $V$ and the allele frequencies $p_u, p_v$ are called the “reference values” for the centred variable. Analogous variables for haploids can be defined similarly, but have a single set of alleles for a single haploid chromosome. Genetic associations between alleles or sets of alleles can be understood as generalised covariances between indicator variables:

$$D_{U,V} = \mathbb{E}^{\mathrm{d}} \left[ Z^i_{U,V} \right], \quad D_U = \mathbb{E}^{\mathrm{h}} \left[ Z^i_U \right]. \tag{S2}$$

For example, the linkage disequilibrium between alleles $u$ and $w$ in haploids and diploids can be written as:

$$\begin{aligned}
D_{uw} = \mathrm{cov}(X_u, X_w) = \mathbb{E}^{\mathrm{h}} \left[ \left( X^i_u - p^{\mathrm{h}}_u \right) \left( X^i_w - p^{\mathrm{h}}_w \right) \right] = \mathbb{E}^h \left[ Z^i_{uw} \right], \\
D_{uw,\emptyset} = \mathrm{cov}\left( X_{u,\emptyset}, X_{w,\emptyset} \right) = \mathbb{E}^{\mathrm{d}} \left[ \left( X^i_{u,\emptyset} - p^{\mathrm{d}}_u \right) \left( X^i_{w,\emptyset} - p^{\mathrm{d}}_w \right) \right] = \mathbb{E}^d \left[ Z^i_{uw,\emptyset} \right].
\end{aligned} \tag{S3}$$

Note that $D_{U,V} = D_{V,U}$ as our model does not include any asymmetry between sexes.

In our model, individuals split their allocation between each reproductive pathway, $\sigma^i_j$, according to their genotype at the modifier locus. In addition, the relative fecundity of each reproductive pathway (or the efficiency at which reproductive resources are converted to offspring) may differ according to $\phi_{ij}$ parameters. Furthermore, the deleterious allele $a$ affects the overall reproductive output of individuals through the quantities $W^i_j$. The total reproductive output of an individual $i$ summed across both modes of reproduction is therefore $W^i_j \left[ \phi_{jk} \sigma^i_j + \phi_{jj} (1 - \sigma^i_j) \right]$, where $k$ is the ploidy opposite $j$. Each component of this expression can be expressed in terms of the deviation from the population mean caused by genotypic effects. Firstly, the effect of the deleterious allele $a$ on the reproductive output of a diploid individual $i$ is given by

$$W^i_{\mathrm{d}} = 1 - sh \left( X^i_{a,\emptyset} + X^i_{\emptyset,a} \right) - s(1 - 2h) X^i_{a,\emptyset} X^i_{\emptyset,a}. \tag{S4}$$

This can be written in terms of centred variables as

$$W^i_{\mathrm{d}} \approx 1 - 2shp^{\mathrm{d}}_a - s \left[ h + p^{\mathrm{d}}_a (1 - 2h) \right] \left( Z^i_{a,\emptyset} + Z^i_{\emptyset,a} \right) - s(1 - 2h) \left( Z^i_{a,a} \right). \tag{S5}$$

The mean effect across diploids is found by taking the expectation across all diploid individuals

$$\overline{W_{\mathrm{d}}} = \mathbb{E}^{\mathrm{d}} \left[ W^i_{\mathrm{d}} \right] = 1 - 2shp^{\mathrm{d}}_a - s(1 - 2h) D_{a,a} \tag{S6}$$

(neglecting terms in $\left(p_a^{\mathrm{d}}\right)^2$), so that $W_{\mathrm{d}}^i$ can be written as

$$W_{\mathrm{d}}^i = \overline{W_{\mathrm{d}}} - s\left[h + p_a^{\mathrm{d}}(1-2h)\right]\left(Z_{a,\varnothing}^i + Z_{\varnothing,a}^i\right) - s(1-2h)\left(Z_{a,a}^i - D_{a,a}\right). \tag{S7}$$

As we will see later, it will be useful to write the relative component of $a$ on the reproductive output among diploids:

$$\frac{W_{\mathrm{d}}^i}{\overline{W_{\mathrm{d}}}} \approx 1 - s\left[h + p_a^{\mathrm{d}}(1-2h)\right]\left(Z_{a,\varnothing}^i + Z_{\varnothing,a}^i\right) - s(1-2h)\left(Z_{a,a}^i - D_{a,a}\right). \tag{S8}$$

Similarly, the effect of $a$ on the reproductive output of haploids can be written as:

$$W_{\mathrm{h}}^i = 1 - sX_a^i = 1 - s\left(Z_a^i + p_a^{\mathrm{h}}\right) = \overline{W_{\mathrm{h}}} - sZ_a^i \tag{S9}$$

so that:

$$\frac{W_{\mathrm{h}}^i}{\overline{W_{\mathrm{h}}}} \approx 1 - sZ_a^i. \tag{S10}$$

The effect of genotype at the modifier locus on reproductive mode depends on whether $m$ modifies $\sigma_{\mathrm{d}}$ or $\sigma_{\mathrm{h}}$. If the modifier allele alters $\sigma_{\mathrm{d}}$, then $\sigma_{\mathrm{h}}^i = \sigma_{\mathrm{h}}$, and

$$\begin{aligned} \sigma_{\mathrm{d}}^i &= \sigma_{\mathrm{d}} + \frac{\delta}{2}\left(X_{m,\varnothing}^i + X_{\varnothing,m}^i\right) \\ &= \overline{\sigma_{\mathrm{d}}} + \frac{\delta}{2}\left(Z_{m,\varnothing}^i + Z_{\varnothing,m}^i\right). \end{aligned} \tag{S11}$$

Again, it will be useful to write the relative allocation to sexual reproduction as

$$\frac{\sigma_{\mathrm{d}}^i}{\overline{\sigma_{\mathrm{d}}}} \approx 1 + \frac{\delta}{2\sigma_{\mathrm{d}}}\left(Z_{m,\varnothing}^i + Z_{\varnothing,m}^i\right) \tag{S12}$$

(to the first order in $\delta$). Otherwise, the modifier allele alters $\sigma_{\mathrm{h}}$, so $\sigma_{\mathrm{d}}^i = \sigma_{\mathrm{d}}$ and

$$\begin{aligned} \sigma_{\mathrm{h}}^i &= \sigma_{\mathrm{h}} + \delta X_m^i \\ &= \overline{\sigma_{\mathrm{h}}} + \delta Z_m^i, \end{aligned} \tag{S13}$$

where the relative allocation is

$$\frac{\sigma_{\mathrm{h}}^i}{\overline{\sigma_{\mathrm{h}}}} \approx 1 + \frac{\delta}{\sigma_{\mathrm{h}}} Z_m^i. \tag{S14}$$

#### Class reproductive values

To derive expressions in terms of weighted allele frequencies, we need to compute the scaled class reproductive values of diploids and haploids. For ease of notation, we define the variables $\pi_{ij}$, where $i, j \in \{\mathrm{h}, \mathrm{d}\}$, which denote the proportion of ploidy $j$ individuals that were produced by a parent of ploidy $i$ and can be thought of as “backward migration rates” between the haploid and diploid subpopulations. Since $\pi_{jj} = 1 - \pi_{ij}$ for $i \neq j$, it is sufficient to express only $\pi_{\mathrm{hd}}$ and $\pi_{\mathrm{dh}}$:

$$
\begin{aligned}
\pi_{\mathrm{hd}} &\approx \frac{\overline{\sigma_{\mathrm{h}} W_{\mathrm{h}}} \phi_{\mathrm{hd}} \left(1 - f_{\mathrm{d}}\right)}{\overline{(1 - \sigma_{\mathrm{d}}) W_{\mathrm{d}}} \phi_{\mathrm{dd}} f_{\mathrm{d}} + \overline{\sigma_{\mathrm{h}} W_{\mathrm{h}}} \phi_{\mathrm{hd}} \left(1 - f_{\mathrm{d}}\right)} \\
\pi_{\mathrm{dh}} &\approx \frac{\overline{\sigma_{\mathrm{d}} W_{\mathrm{d}}} \phi_{\mathrm{dh}} f_{\mathrm{d}}}{\overline{(1 - \sigma_{\mathrm{h}}) W_{\mathrm{h}}} \phi_{\mathrm{hh}} \left(1 - f_{\mathrm{d}}\right) + \overline{\sigma_{\mathrm{d}} W_{\mathrm{d}}} \phi_{\mathrm{dh}} f_{\mathrm{d}}}
\end{aligned}
\tag{S15}
$$

where $f_{\mathrm{d}}$ is the proportion of diploids in the population. To express the change in frequency of the modifier to the first order in $\delta$, it will be sufficient to neglect the effect of the modifier allele on $\pi_{\mathrm{hd}}$ and $\pi_{\mathrm{dh}}$, as it would generate terms of order $\delta^2$ in the change in frequency of $m$. Therefore, $\overline{\sigma_i W_i} \approx \sigma_i \overline{W_i}$ and $\overline{(1 - \sigma_i) W_{\mathrm{i}}} \approx (1 - \sigma_i) \overline{W_i}$. Now, the reproductive value of diploids can be found by taking the limit as $t$ goes to infinity that an allele present in the population was in a diploid $t$ generations ago. Let $\theta_{\mathrm{d}}(t)$ be the probability of this event, and consider the probability that this gene was found in a diploid $t + 1$ generations ago, $\theta_{\mathrm{d}}(t + 1)$. $t$ generations ago, this gene was in a diploid with probability $\theta_{\mathrm{d}}(t)$ and came from a diploid in the preceding generation with probability $1 - \pi_{\mathrm{hd}}$. Otherwise, it was in a haploid with probability $1 - \theta_{\mathrm{d}}(t)$ and came from a diploid with probability $\pi_{\mathrm{dh}}$. So, we have

$$
\theta_{\mathrm{d}}(t + 1) = (1 - \pi_{\mathrm{hd}}) \theta_{\mathrm{d}}(t) + \pi_{\mathrm{dh}} (1 - \theta_{\mathrm{d}}(t)). \tag{S16}
$$

The limit as $t$ goes to infinity is found by solving $\theta_{\mathrm{d}}(t + 1) = \theta_{\mathrm{d}}(t)$, yielding

$$
\theta_{\mathrm{d}} = \frac{\pi_{\mathrm{dh}}}{\pi_{\mathrm{dh}} + \pi_{\mathrm{hd}}}. \tag{S17}
$$

Finally, to obtain expressions in terms of model parameters we need to find the proportion of the population that is diploid, $f_{\mathrm{d}}$, at equilibrium. For a given value of $f_{\mathrm{d}}$ at the present generation, $f_{\mathrm{d}}$ at the next generation is given by:

$$
f_{\mathrm{d}}' = \frac{\overline{W_{\mathrm{h}}} \sigma_{\mathrm{h}} \phi_{\mathrm{hd}} (1 - f_{\mathrm{d}}) + \overline{W_{\mathrm{d}}} (1 - \sigma_{\mathrm{d}}) \phi_{\mathrm{dd}} f_{\mathrm{d}}}{\left(1 - f_{\mathrm{d}}\right) \overline{W_{\mathrm{h}}} \left[\phi_{\mathrm{hd}} \sigma_{\mathrm{h}} + \phi_{\mathrm{hh}} (1 - \sigma_{\mathrm{h}})\right] + f_{\mathrm{d}} \overline{W_{\mathrm{d}}} \left[\phi_{\mathrm{dd}} (1 - \sigma_{\mathrm{d}}) + \phi_{\mathrm{dh}} \sigma_{\mathrm{d}}\right]} \tag{S18}
$$

Assuming that differences in intrinsic productivity stay small, and that the deleterious allele $a$ stays at low frequency so that the difference between $\overline{W_{\mathrm{d}}}$ and $\overline{W_{\mathrm{h}}}$ is small, one obtains:

$$
\hat{f}_{\mathrm{d}} \approx \frac{\sigma_{\mathrm{h}}}{\sigma_{\mathrm{d}} + \sigma_{\mathrm{h}}} \left[ 1 + \frac{\sigma_{\mathrm{d}} \left[ (1 - \sigma_{\mathrm{d}}) \phi_{dd} + \sigma_{\mathrm{d}} \phi_{hd} - (1 - \sigma_{\mathrm{h}}) \phi_{hh} - \sigma_{\mathrm{h}} \phi_{dh} \right]}{(\sigma_{\mathrm{d}} + \sigma_{\mathrm{h}})^2} + \frac{\left( \overline{W_{\mathrm{d}}} - \overline{W_{\mathrm{h}}} \right) \sigma_{\mathrm{d}} (1 - \sigma_{\mathrm{d}} - \sigma_{\mathrm{h}})}{(\sigma_{\mathrm{d}} + \sigma_{\mathrm{h}})^2} \right], \tag{S19}
$$

so that $\pi_{\mathrm{hd}}, \pi_{\mathrm{dh}}, \theta_{\mathrm{d}}$ are approximately

$$
\begin{aligned}
\pi_{\mathrm{hd}} &\approx \sigma_{\mathrm{d}} \left[ 1 + \frac{1-\sigma_{\mathrm{d}}}{\sigma_{\mathrm{d}}+\sigma_{\mathrm{h}}} \left[ \phi_{hh} - \phi_{dd} + \sigma_{\mathrm{h}} \left( \phi_{dh} + \phi_{hd} - \phi_{hh} - \phi_{dd} \right) - \left( \overline{W_{\mathrm{d}}} - \overline{W_{\mathrm{h}}} \right) \right] \right], \\
\pi_{\mathrm{dh}} &\approx \sigma_{\mathrm{h}} \left[ 1 + \frac{1-\sigma_{\mathrm{h}}}{\sigma_{\mathrm{d}}+\sigma_{\mathrm{h}}} \left[ \phi_{dd} - \phi_{hh} + \sigma_{\mathrm{d}} \left( \phi_{dh} + \phi_{hd} - \phi_{hh} - \phi_{dd} \right) + \left( \overline{W_{\mathrm{d}}} - \overline{W_{\mathrm{h}}} \right) \right] \right],
\end{aligned}
\tag{S20}
$$

$$
\begin{aligned}
\theta_{\mathrm{d}} \approx \frac{\sigma_{\mathrm{h}}}{\sigma_{\mathrm{d}}+\sigma_{\mathrm{h}}} &\left[ 1 + \frac{\sigma_{\mathrm{d}} \left[ 2(1-\sigma_{\mathrm{d}})\phi_{dd} - 2(1-\sigma_{\mathrm{h}})\phi_{hh} + (\sigma_{\mathrm{d}}-\sigma_{\mathrm{h}}) \left( \phi_{hd} + \phi_{dh} \right) \right]}{(\sigma_{\mathrm{d}}+\sigma_{\mathrm{h}})^2} \right. \\
&\left. + \frac{\left( \overline{W_{\mathrm{d}}} - \overline{W_{\mathrm{h}}} \right) \sigma_{\mathrm{d}} (2-\sigma_{\mathrm{d}}-\sigma_{\mathrm{h}})}{(\sigma_{\mathrm{d}}+\sigma_{\mathrm{h}})^2} \right].
\end{aligned}
\tag{S21}
$$

To leading order, $\pi_{ij} = \sigma_j$ and the reproductive value of diploids is equal to their frequency, which is approximately the proportion of sexually produced offspring that are diploid, $\sigma_{\mathrm{h}}/(\sigma_{\mathrm{d}}+\sigma_{\mathrm{h}})$. Using the relations

$$
\begin{aligned}
\tilde{p}_u &= \theta_{\mathrm{d}} p_u^{\mathrm{d}} + (1-\theta_{\mathrm{d}}) p_u^{\mathrm{h}} \\
\nabla_u &= p_u^{\mathrm{d}} - p_u^{\mathrm{h}}
\end{aligned}
\tag{S22}
$$

allele frequencies in diploids and haploids can be expressed in terms of $\tilde{p}_u$ and $\nabla_u$:

$$
\begin{aligned}
p_u^{\mathrm{d}} &= \tilde{p}_u + (1-\theta_{\mathrm{d}})\nabla_u, \\
p_u^{\mathrm{h}} &= \tilde{p}_u - \theta_{\mathrm{d}}\nabla_u.
\end{aligned}
\tag{S23}
$$

Equations S6 and S9 then yield:

$$
\overline{W_{\mathrm{d}}} - \overline{W_{\mathrm{h}}} \approx s(1-2h)\left( \tilde{p}_a - D_{a,a} \right) - s\nabla_a \left[ \theta_{\mathrm{d}} + 2h(1-\theta_{\mathrm{d}}) \right].
\tag{S24}
$$

The first term of equation S24 increases $f_{\mathrm{d}}, \pi_{\mathrm{dh}}$ and $\theta_{\mathrm{d}}$ but decreases $\pi_{\mathrm{hd}}$ when allele $a$ is partially recessive $(1-2h > 0)$. This is because the effect of $a$ is masked in diploid heterozygotes, increasing the mean fitness of diploids compared to haploids ($\overline{W_{\mathrm{d}}} > \overline{W_{\mathrm{h}}}$), where $a$ is always fully expressed. However, the second term of equation S24 has the opposite effect, given that the equilibrium frequency of $a$ is higher in the diploid subpopulation ($\nabla_a > 0$).

### QLE derivations

Over one generation, the change in frequency of allele $u$ within diploids and haploids is given by

$$
\begin{aligned}
\Delta p_u^{\mathrm{h}} &= \pi_{\mathrm{dh}} \mathbb{E}^{\mathrm{d}} \left[ \frac{\sigma_{\mathrm{d}}^i W_{\mathrm{d}}^i}{\overline{\sigma_{\mathrm{d}} W_d}} \left( \frac{X_{u,\varnothing}^i + X_{\varnothing,u}^i}{2} \right) \right] + (1-\pi_{\mathrm{dh}}) \mathbb{E}^{\mathrm{h}} \left[ \frac{(1-\sigma_{\mathrm{h}}^i) W_{\mathrm{h}}^i}{\overline{(1-\sigma_{\mathrm{h}}) W_h}} X_u^i \right] - p_u^{\mathrm{h}} \\
\Delta p_u^{\mathrm{d}} &= \pi_{\mathrm{hd}} \mathbb{E}^{\mathrm{h}} \left[ \frac{\sigma_{\mathrm{h}}^i W_{\mathrm{h}}^i}{\overline{\sigma_{\mathrm{h}} W_h}} X_u^i \right] + (1-\pi_{\mathrm{hd}}) \mathbb{E}^{\mathrm{d}} \left[ \frac{(1-\sigma_{\mathrm{d}}^i) W_{\mathrm{d}}^i}{\overline{(1-\sigma_{\mathrm{d}}) W_d}} \left( \frac{X_{u,\varnothing}^i + X_{\varnothing,u}^i}{2} \right) \right] - p_u^{\mathrm{d}}
\end{aligned}
\tag{S25}
$$

Using equations S2, S7 and S11, we have to the first order in $p_a^{\mathrm{d}}$:

$$\overline{\sigma_d W_{\mathrm{d}}} = \mathbb{E}^{\mathrm{d}}\left[\sigma_d^i W_{\mathrm{d}}^i\right] \approx \overline{\sigma_{\mathrm{d}}} \times \overline{W_{\mathrm{d}}} - sh\left(D_{ma,\varnothing} + D_{m,a}\right) - s(1-2h)D_{ma,a}. \tag{S26}$$

The associations between the modifier and the selected locus that appear in equation S26 are of order $\delta$, and will generate terms of order $\delta^2$ in the expressions for changes in frequency of modifier alleles. Neglecting these terms (and similarly for the other averages that appear in the denominators of equation S25), we have:

$$\begin{aligned}
&\overline{\sigma_j W_{\mathrm{j}}} \approx \overline{\sigma_j} \times \overline{W_j}, \\
&\overline{\left(1-\sigma_j\right) W_{\mathrm{j}}} \approx \left(1-\overline{\sigma_j}\right) \times \overline{W_j},
\end{aligned} \tag{S27}$$

Equation S27 shows that we can decompose the first factor of each average in Equation S25 (denoting the reproductive output of individual $i$ through each reproductive mode relative to individuals of the same ploidy) into two independent parts: selection according to the genotype at the $A/a$ locus, and the allocation to each pathway according to the modifier locus. As a result, we can analyse the model as if selection and reproduction were two different phases which can occur in any order since for example,

$$\mathbb{E}^{\mathrm{d}}\left[\frac{\sigma_{\mathrm{d}}^i W_{\mathrm{d}}^i}{\overline{\sigma_{\mathrm{d}} W_d}}\left(\frac{X_{u,\varnothing}^i + X_{\varnothing,u}^i}{2}\right)\right] \approx \mathbb{E}^{\mathrm{d}}\Bigg[\frac{\sigma_{\mathrm{d}}^i}{\overline{\sigma_{\mathrm{d}}}} \times \underbrace{\frac{W_{\mathrm{d}}^i}{\overline{W_d}} \times \left(\frac{X_{u,\varnothing}^i + X_{\varnothing,u}^i}{2}\right)}_{\substack{\text{freq. post-selection,} \\ \text{pre-reproduction}}}\Bigg] \approx \mathbb{E}^{\mathrm{d}}\Bigg[\frac{W_{\mathrm{d}}^i}{\overline{W_d}} \times \underbrace{\frac{\sigma_{\mathrm{d}}^i}{\overline{\sigma_{\mathrm{d}}}} \times \left(\frac{X_{u,\varnothing}^i + X_{\varnothing,u}^i}{2}\right)}_{\substack{\text{freq. post-reproduction,} \\ \text{pre-selection}}}\Bigg]. \tag{S28}$$

We make the arbitrary choice to analyse the model as if the cycle comprises a selection phase followed by a reproduction phase, reducing the calculation required in each step. Denoting quantities measured after selection with a single prime $\prime$ and those measured after reproduction with a double prime $\prime\prime$, we have

$$\begin{aligned}
p_u^{\mathrm{d}\prime} &= \mathbb{E}^{\mathrm{d}\prime}\left[\frac{X_{u,\varnothing}^i + X_{\varnothing,u}^i}{2}\right] = \mathbb{E}^{\mathrm{d}}\left[\frac{W_{\mathrm{d}}^i}{\overline{W_{\mathrm{d}}}}\left(\frac{X_{u,\varnothing}^i + X_{\varnothing,u}^i}{2}\right)\right], \\
p_u^{\mathrm{d}\prime\prime} &= \mathbb{E}^{\mathrm{d}\prime\prime}\left[\frac{X_{u,\varnothing}^i + X_{\varnothing,u}^i}{2}\right] = (1-\pi_{\mathrm{hd}})\,\mathbb{E}^{\mathrm{d}\prime}\left[\frac{1-\sigma_{\mathrm{d}}^i}{1-\overline{\sigma_{\mathrm{d}}}}\left(\frac{X_{u,\varnothing}^i + X_{\varnothing,u}^i}{2}\right)\right] + \pi_{\mathrm{hd}}\,\mathbb{E}^{\mathrm{h}\prime}\left[\frac{\sigma_{\mathrm{h}}^i}{\overline{\sigma_{\mathrm{h}}}} X_u^i\right],
\end{aligned} \tag{S29}$$

and

$$\begin{aligned}
p_u^{\mathrm{h}\prime} &= \mathbb{E}^{\mathrm{h}\prime}\left[X_u^i\right] = \mathbb{E}^{\mathrm{h}}\left[\frac{W_{\mathrm{h}}^i}{\overline{W_{\mathrm{h}}}} X_u\right], \\
p_u^{\mathrm{h}\prime\prime} &= \mathbb{E}^{\mathrm{h}\prime\prime}\left[X_u^i\right] = (1-\pi_{\mathrm{dh}})\,\mathbb{E}^{\mathrm{h}\prime}\left[\frac{1-\sigma_{\mathrm{h}}^i}{1-\overline{\sigma_{\mathrm{h}}}} X_u^i\right] + \pi_{\mathrm{dh}}\,\mathbb{E}^{\mathrm{d}\prime}\left[\frac{\sigma_{\mathrm{d}}^i}{\overline{\sigma_{\mathrm{d}}}}\left(\frac{X_{u,\varnothing}^i + X_{\varnothing,u}^i}{2}\right)\right].
\end{aligned} \tag{S30}$$

Prime symbols in the superscript of an expectation reflect the fact the allelic indicator variables should be measured at the corresponding point in the life cycle.

#### Change in frequency of the deleterious allele $a$

We first derive an expression for $\tilde{p}_a$ at mutation-selection balance, which will require finding equilibrium values for $D_{a,a}$ and $\nabla_a$. In order to express the change in frequency of allele $m$ to the first order in $\delta$, it is sufficient to derive expressions for these quantities without including the effect of the modifier allele. The change in frequency due to selection is given by

$$
\begin{aligned}
\Delta^s p_a^d = p_a^{d\prime} - p_a^d =& \mathbb{E}^d \left[ \frac{W_{\mathrm{d}}^i}{\overline{W_{\mathrm{d}}}} \left( \frac{X_{a,\emptyset}^i + X_{\emptyset,a}^i}{2} \right) \right] - p_a^{\mathrm{d}} \\
=& \mathbb{E}^d \left[ \frac{W_{\mathrm{d}}^i}{\overline{W_{\mathrm{d}}}} \left( \frac{Z_{a,\emptyset}^i + Z_{\emptyset,a}^i}{2} \right) \right],
\end{aligned}
\tag{S31}
$$

since $\mathbb{E}^{\mathrm{d}}[W_{\mathrm{d}}^i / \overline{W_{\mathrm{d}}}] = 1$. Using Equation S8 and expanding the expectation, we find

$$
\begin{aligned}
\Delta^s p_a^d &\approx \mathbb{E}^{\mathrm{d}} \left[ \left( 1 - sh(Z_{a,\emptyset}^i + Z_{\emptyset,a}^i) - s(1-2h)(Z_{a,a}^i - D_{a,a}) \right) \left( \frac{Z_{a,\emptyset}^i + Z_{\emptyset,a}^i}{2} \right) \right] \\
&\approx \mathbb{E}^{\mathrm{d}} \left[ -sh \left( \frac{Z_{aa,\emptyset}^i + Z_{\emptyset,aa}^i}{2} + Z_{a,a}^i \right) - s(1-2h) \left( \frac{Z_{aa,a}^i + Z_{a,aa}^i}{2} \right) \right] \\
&\approx -sh \left( D_{aa,\emptyset} + D_{a,a} \right) - s(1-2h) D_{aa,a}
\end{aligned}
\tag{S32}
$$

since $\mathbb{E}^{\mathrm{d}}[Z_{a,\emptyset}^i] = \mathbb{E}^{\mathrm{d}}[Z_{\emptyset,a}^i] = 0$, and neglecting the term in $p_a^{\mathrm{d}}$ of equation S8, which would generate terms in $\left(p_a^{\mathrm{d}}\right)^2$. Repeated alleles in subscripts of associations can be eliminated using equation 5 in Kirkpatrick, Johnson, and Barton [2]. Indeed, if $U$ and $V$ are arbitrary sets of alleles, then

$$
\begin{aligned}
D_{aaU,V} &= \mathbb{E}^{\mathrm{d}} \left[ (X_a^i - p_a^{\mathrm{d}})^2 Z_{U,V} \right] \\
&= \mathbb{E}^{\mathrm{d}} \left[ \left( X_a^i - 2p_a^{\mathrm{d}} X_a^i + {p_a^{\mathrm{d}}}^2 \right) Z_{U,V}^i \right] \\
&= \mathbb{E}^{\mathrm{d}} \left[ (1 - 2p_a^{\mathrm{d}})(Z_a^i + p_a^{\mathrm{d}}) Z_{U,V}^i \right] + {p_a^{\mathrm{d}}}^2 D_{U,V} \\
&= p_a^{\mathrm{d}}(1 - p_a^{\mathrm{d}}) D_{U,V} + (1 - 2p_a^{\mathrm{d}}) D_{aU,V},
\end{aligned}
\tag{S33}
$$

since $(X_a^i)^2 = X_a^i$. We therefore have

$$
D_{aa,\emptyset} = p_a^{\mathrm{d}} \left( 1 - p_a^{\mathrm{d}} \right), \qquad D_{aa,a} = (1 - 2p_a^{\mathrm{d}}) D_{a,a}. \tag{S34}
$$

Applying this to Equation S32, the change in frequency of $a$ within diploids due to selection is

$$
\begin{aligned}
\Delta^s p_a^{\mathrm{d}} &\approx -sh \left( p_a^{\mathrm{d}}(1 - p_a^{\mathrm{d}}) + D_{a,a} \right) - s(1-2h)(1 - 2p_a^{\mathrm{d}}) D_{a,a} \\
&\approx -sh p_a^{\mathrm{d}} - s(1-h) D_{a,a}
\end{aligned}
\tag{S35}
$$

to the first order in $p_a^{\mathrm{d}}$, since $D_{a,a}$ is of order $p_a^{\mathrm{d}}$. A similar reasoning shows the allele frequency change in haploids is

$$\Delta^s p_a^{\mathrm{h}} \approx -s p_a^{\mathrm{h}}. \tag{S36}$$

When considering the change in allele frequencies due to reproduction, we should account for the fact that it is measured relative to allele frequencies post-selection. Recall that we denote quantities measured after selection by adding a prime symbol to the superscript, e.g., $p_a^{\mathrm{h}\prime}$. After reproduction, the frequency of $a$ within diploids is given by the sum of the frequencies within diploids and haploids weighted by the contribution of each to the pool of diploids. Neglecting the effect of the modifier allele, the change in frequency after reproduction is therefore given by

$$\Delta^r p_a^{\mathrm{d}} \approx (1 - \pi_{\mathrm{hd}}) \, \mathbb{E}^{\mathrm{d}\prime} \left[ \frac{X_{a,\emptyset}^i + X_{\emptyset,a}^i}{2} \right] + \pi_{\mathrm{hd}} \, \mathbb{E}^{\mathrm{h}\prime} \left[ \frac{X_a^i + X_a^j}{2} \right] - p_a^{\mathrm{d}\prime}, \tag{S37}$$

The second expectation here represents the production of diploids by haploids. These diploids are produced by the fusion of gametes from different haploid parents, labelled $i$ and $j$. The frequency of $a$ in the resultant diploid is given by the average frequency in each haploid parent. If reproduction is through self-fertilisation, then $i = j$, though this has no effect here since there is no difference in the expected frequency of $a$ between haploid individuals. Splitting $p_a^{\mathrm{d}\prime}$ between the two terms yields

$$\begin{aligned} \Delta^r p_a^{\mathrm{d}} &\approx (1 - \pi_{\mathrm{hd}}) \, \mathbb{E}^{\mathrm{d}\prime} \left[ \frac{Z_{a,\emptyset}^{i\prime} + Z_{\emptyset,a}^{i\prime}}{2} \right] - \pi_{\mathrm{hd}} \nabla_a^{\prime} \\ &\approx -\pi_{\mathrm{hd}} \nabla_a^{\prime}, \end{aligned} \tag{S38}$$

where a prime superscript on a centred variable shows it uses allele frequencies measured after selection as its reference value, e.g. $Z_{a,\emptyset}^{i\prime} = X_{a,\emptyset}^i - p_a^{d\prime}$. To convert from indicator to centred variables in the haploid expectation we add and subtract $p_a^{\mathrm{h}\prime}$, generating the term in $\nabla_a^{\prime}$.

In haploids, we have

$$\begin{aligned} \Delta^r p_a^{\mathrm{h}} &\approx (1 - \pi_{\mathrm{dh}}) \, p_a^{\mathrm{h}\prime} + \pi_{\mathrm{dh}} \, \mathbb{E}^{\mathrm{d}\prime} \left[ \frac{X_{a,\emptyset}^i + X_{\emptyset,a}^i}{2} \right] - p_a^{\mathrm{h}\prime} \\ &\approx \pi_{\mathrm{dh}} \, \mathbb{E}^{\mathrm{d}\prime} \left[ \frac{Z_{a,\emptyset}^{i\prime} + Z_{\emptyset,a}^{i\prime}}{2} + \nabla_a^{\prime} \right] \\ &\approx \pi_{\mathrm{dh}} \nabla_a^{\prime}. \end{aligned} \tag{S39}$$

In each case, the change in frequency due to reproduction is proportional to $\nabla_a^{\prime}$ and to the proportion of offspring produced sexually. This is because sexually produced offspring inherit alleles from parents of the other ploidy, where $a$ may be at a different frequency.

#### Excess homozygosity at the selected locus, $D_{a,a}$

We next determine the magnitude of excess homozygosity at the selected locus, $D_{a,a}$, which appears in the change in $p_a^{\mathrm{d}}$ due to selection. As for the other genetic associations and for $\nabla_a$ below, we neglect the effect of recurrent mutation from $A$ to $a$ when computing the change in $D_{a,a}$ over one generation, as this would generate terms of order $\mu^2$. To determine the effect of selection on genetic associations (which are defined relative to allele frequencies), we need to account for the fact that selection also has an effect on the allele frequencies themselves. Associations after selection should therefore be measured with reference to allele frequencies measured after selection. For ease of calculation, it is convenient to first calculate the effect of selection on genetic associations with reference allele frequencies at the beginning of the generation and subsequently update them [1, 2]. We use letter superscripts (here $s$ for selection) to denote values of genetic associations that are measured with reference allele frequencies that are yet to be updated to the current stage. For example, we have

$$
\begin{aligned}
D'_{a,a} &= \mathbb{E}^{\mathrm{d}\prime}\left[(X^i_{a,\varnothing} - p_a^{\mathrm{d}\prime})(X^i_{\varnothing,a} - p_a^{\mathrm{d}\prime})\right] \\
&= \mathbb{E}^{\mathrm{d}\prime}\left[(X^i_{a,\varnothing} - p_a^{\mathrm{d}} - \Delta^s p_a^{\mathrm{d}})(X^i_{\varnothing,a} - p_a^{\mathrm{d}} - \Delta^s p_a^{\mathrm{d}})\right] \\
&= \mathbb{E}^{\mathrm{d}\prime}\left[(Z^i_{a,\varnothing} - \Delta^s p_a^{\mathrm{d}})(Z^i_{\varnothing,a} - \Delta^s p_a^{\mathrm{d}})\right] \\
&= D^s_{a,a} - \left(\Delta^s p_a^{\mathrm{d}}\right)^2 \approx D^s_{a,a},
\end{aligned}
\tag{S40}
$$

since $\mathbb{E}^{\mathrm{d}\prime}[Z_{a,\varnothing}] = \mathbb{E}^{\mathrm{d}\prime}[Z_{\varnothing,a}] = \Delta^s p_a^{\mathrm{d}}$, $\left(\Delta^s p_a^{\mathrm{d}}\right)^2$ is of order $\tilde{p}_a^2$, and where $D^s_{a,a}$ measures the association $D_{a,a}$ after selection but with reference to allele frequencies measured before selection. Expanding $D^s_{a,a}$ gives

$$
\begin{aligned}
D^s_{a,a} &= \mathbb{E}^{\mathrm{d}\prime}\left[(X^i_{a,\varnothing} - p_a^{\mathrm{d}})(X^i_{\varnothing,a} - p_a^{\mathrm{d}})\right] \\
&= \mathbb{E}^{\mathrm{d}}\left[\frac{W^i_{\mathrm{d}}}{\overline{W_{\mathrm{d}}}} Z^i_{a,a}\right] \\
&\approx \mathbb{E}^{\mathrm{d}}\left[\left[1 - sh(Z^i_{a,\varnothing} + Z^i_{\varnothing,a}) - s(1-2h)(Z^i_{a,a} - D_{a,a})\right] Z^i_{a,a}\right] \\
&\approx D_{a,a} - 2shD_{aa,a} - s(1-2h)\left[D_{aa,aa} - (D_{a,a})^2\right].
\end{aligned}
\tag{S41}
$$

Applying Equation S33 to eliminate repeated indices shows

$$
\begin{aligned}
D_{aa,aa} &= (1 - 2p_a^{\mathrm{d}})D_{aa,a} + p_a^{\mathrm{d}}(1 - p_a^{\mathrm{d}})D_{aa,\varnothing} \\
&= (1 - 2p_a^{\mathrm{d}})^2 D_{a,a} + {p_a^{\mathrm{d}}}^2 (1 - p_a^{\mathrm{d}})^2 \\
&\approx D_{a,a} + O({p_a^{\mathrm{d}}}^2),
\end{aligned}
\tag{S42}
$$

so, using Equation S34 for $D_{aa,a}$,

$$
D_{a,a}^{s} \approx (1 - s)D_{a,a} \tag{S43}
$$

since $D_{a,a}$ is of order $\tilde{p}_a$. Similarly, we denote associations measured post-reproduction with a double prime, and use a superscript $r$ to represent the intermediate stage before the reference values are updated from post-selection to post-reproduction. To determine the effect of reproduction on $D_{a,a}$ (ignoring the modifier effect), we should take into account its change through diploid asexual reproduction, haploid outcrossing, and haploid self-fertilisation:

$$
\begin{aligned}
D_{a,a}'' &\approx \mathbb{E}^{d\prime\prime}\left[(X_{a,\varnothing}^{i} - p_a^{\mathrm{d}\prime\prime})(X_{\varnothing,a}^{i} - p_a^{\mathrm{d}\prime\prime})\right] \\
&\approx \mathbb{E}^{d\prime\prime}\left[(X_{a,\varnothing}^{i} - p_a^{\mathrm{d}\prime})(X_{\varnothing,a}^{i} - p_a^{\mathrm{d}\prime})\right] + (\Delta^{r} p_a^{\mathrm{d}})^2 \\
&\approx (1 - \pi_{\mathrm{hd}})\,\mathbb{E}^{d\prime}\left[Z_{a,a}^{i\prime}\right] + \pi_{\mathrm{hd}}\left[(1 - \alpha)\left(\mathbb{E}^{h\prime}\left[X_a^{i} - p_a^{\mathrm{d}\prime}\right] \times \mathbb{E}^{h\prime}\left[X_a^{j} - p_a^{\mathrm{d}\prime}\right]\right) + \alpha \times \mathbb{E}^{h\prime}\left[(X_a^{i} - p_a^{\mathrm{d}\prime})^2\right]\right],
\end{aligned}
\tag{S44}
$$

where $(\Delta^{r} p_a^{\mathrm{d}})^2$ is neglected because it is $O({p_a^{\mathrm{d}}}^2)$. We again use the indices $i$ and $j$ to make clear that the two haploid parents are distinct when offspring are produced through outcrossing. As a result, the indicator variables are independent (since the presence of $a$ in individual $i$ has no bearing on the presence of $a$ in individual $j$) and so the expectation of the product is equal to the product of the expectations. When offspring are produced by self-fertilisation, $i = j$ so the presence or absence of allele $a$ in individual $i$ implies the same in individual $j$, meaning the variables are now dependent. From this, we have

$$
\begin{aligned}
D_{a,a}'' &\approx (1 - \pi_{\mathrm{hd}})\,\mathbb{E}^{d\prime}\left[Z_{a,a}'\right] + \pi_{\mathrm{hd}}\left[(1 - \alpha)\left(\mathbb{E}^{h\prime}\left[Z_a' - \nabla_a'\right]\right)^2 + \alpha \times \mathbb{E}^{h\prime}\left[\left(Z_a' - \nabla_a'\right)^2\right]\right] \\
&\approx (1 - \pi_{\mathrm{hd}})\,D_{a,a}' + \alpha\,\pi_{\mathrm{hd}}\,p_a^{\mathrm{h}\prime} \\
&\approx (1 - \sigma_{\mathrm{d}})(1 - s)D_{a,a} + \alpha\,\sigma_{\mathrm{d}}\left(\tilde{p}_a - \theta_{\mathrm{d}}\nabla_a\right)
\end{aligned}
\tag{S45}
$$

since $\pi_{\mathrm{hd}} \approx \sigma_{\mathrm{d}}$ to leading order (see equation S20), and using equation S23. This yields, at equilibrium:

$$
\hat{D}_{a,a} \approx \frac{\alpha\,\sigma_{\mathrm{d}}\left(\tilde{p}_a - \theta_{\mathrm{d}}\hat{\nabla}_a\right)}{\sigma_{\mathrm{d}} + s} \tag{S46}
$$

when $s$ is small (if $s$ is not small, $\sigma_{\mathrm{d}} s$ must be subtracted from the denominator). Because $\hat{\nabla}_a$ is generally small relative to $\tilde{p}_a$, this is often close to:

$$\hat{D}_{a,a} \approx \frac{\alpha \sigma_{\mathrm{d}} \tilde{p}_a}{\sigma_{\mathrm{d}} + s} \tag{S47}$$

yielding $D_{a,a} \approx \alpha \tilde{p}_a$ when $s \ll \sigma_{\mathrm{d}}$.

#### Difference in frequency of $a$ between diploids and haploids

The change in the difference between $p_a^{\mathrm{d}}$ and $p_a^{\mathrm{h}}$ during one timestep is

$$\nabla_a'' - \nabla_a = p_a^{\mathrm{d}\prime\prime} - p_a^{\mathrm{h}\prime\prime} - (p_a^{\mathrm{d}} - p_a^{\mathrm{h}}). \tag{S48}$$

Using Equations S23, S35, S36, S38 and S39, this yields:

$$\nabla_a'' - \nabla_a \approx (1 - \sigma_{\mathrm{d}} - \sigma_{\mathrm{h}}) \left[ [1 - s [h (1 - \theta_{\mathrm{d}}) + \theta_{\mathrm{d}}]] \nabla_a + s \left( \tilde{p}_a - D_{a,a} \right) \right]. \tag{S49}$$

At equilibrium, and when $s$ is small, we thus have:

$$\hat{\nabla}_a \approx \frac{s(1 - h)(\tilde{p}_a - \hat{D}_{a,a})(1 - \sigma_{\mathrm{h}} - \sigma_{\mathrm{d}})}{\sigma_{\mathrm{d}} + \sigma_{\mathrm{h}} + s [h (1 - \theta_{\mathrm{d}}) + \theta_{\mathrm{d}}]} \tag{S50}$$

where $\theta_{\mathrm{d}} \approx \sigma_{\mathrm{h}} / (\sigma_{\mathrm{d}} + \sigma_{\mathrm{h}})$ to leading order (see equation S21), while $s [h (1 - \theta_{\mathrm{d}}) + \theta_{\mathrm{d}}] (\sigma_{\mathrm{d}} + \sigma_{\mathrm{h}})$ must be subtracted from the denominator if $s$ is not small. Equation S50 shows that the sign of $\hat{\nabla}_a$ depends on the value of $\sigma_{\mathrm{d}} + \sigma_{\mathrm{h}}$. This can be understood by looking at the value of $\nabla_a$ post-selection, which is

$$\hat{\nabla}_a' \approx \frac{s(1 - h)(\tilde{p}_a - \hat{D}_{a,a})}{\sigma_{\mathrm{d}} + \sigma_{\mathrm{h}} + s [h (1 - \theta_{\mathrm{d}}) + \theta_{\mathrm{d}}]} \tag{S51}$$

After selection, $a$ is always more common in diploids than haploids. However, reproduction then redistributes the $a$ allele, and if many individuals have parents of the other ploidy (i.e. $\sigma_{\mathrm{d}} + \sigma_{\mathrm{h}} > 1$) then the pattern is reversed at the beginning of the next generation.

General solutions for $\hat{D}_{a,a}$ and $\hat{\nabla}_a$ in terms of $\tilde{p}_a$ can be obtained from equations S46 and S49. This yields an expression for $\hat{\nabla}_a$ which is often close to the expression obtained when approximating $\hat{D}_{a,a}$ by equation S47:

$$\hat{\nabla}_a' \approx \frac{s(1 - h) [\sigma_{\mathrm{d}} (1 - \alpha) + s] \tilde{p}_a}{(\sigma_{\mathrm{d}} + s) [\sigma_{\mathrm{d}} + \sigma_{\mathrm{h}} + s [h (1 - \theta_{\mathrm{d}}) + \theta_{\mathrm{d}}]]}. \tag{S52}$$

When $s \ll \sigma_{\mathrm{d}}$, this is approximately:

$$\hat{\nabla}_a' \approx \frac{s(1 - h)(1 - \alpha) \tilde{p}_a}{\sigma_{\mathrm{d}} + \sigma_{\mathrm{h}}}. \tag{S53}$$

#### Frequency of allele $a$ at mutation-selection balance

Assuming that the mutation rate $\mu$ from $A$ to $a$ is small, the change in weighted frequency of $a$ over one generation is given by:

$$\Delta \tilde{p}_a \approx \theta_{\mathrm{d}}\, p_a^{\mathrm{d}''} + (1-\theta_{\mathrm{d}})\, p_a^{\mathrm{h}''} + \mu - \tilde{p}_a. \tag{S54}$$

From equations S38 and S39, this is:

$$\Delta \tilde{p}_a \approx \theta_{\mathrm{d}}\, p_a^{\mathrm{d}'} + (1-\theta_{\mathrm{d}})\, p_a^{\mathrm{h}'} - \nabla_a' \left[\theta_{\mathrm{d}}\, \pi_{\mathrm{hd}} - (1-\theta_{\mathrm{d}})\, \pi_{\mathrm{dh}}\right] + \mu - \tilde{p}_a. \tag{S55}$$

Given that $\theta_{\mathrm{d}} = \pi_{\mathrm{dh}} / (\pi_{\mathrm{dh}} + \pi_{\mathrm{hd}})$ (equation S17), the term in $\nabla_a'$ cancels out. Finally, equations S23, S35 and S36 lead to:

$$\Delta \tilde{p}_a \approx -s\left[\left[h\,\theta_{\mathrm{d}} + 1 - \theta_{\mathrm{d}}\right] \tilde{p}_a + \theta_{\mathrm{d}}\,(1-h)\left[D_{a,a} - (1-\theta_{\mathrm{d}})\,\nabla_a\right]\right] + \mu \tag{S56}$$

where $\theta_{\mathrm{d}} \approx \sigma_{\mathrm{h}} / (\sigma_{\mathrm{d}} + \sigma_{\mathrm{h}})$ to leading order. An expression for $\tilde{p}_a$ at mutation-selection balance can be obtained from equation S56 by setting $\Delta \tilde{p}_a = 0$, using equations S47 and S52 (or the more exact expressions for $D_{a,a}$ and $\nabla_a$ obtained from equations S46 and S49). When $s \ll \sigma_{\mathrm{d}}$, this yields:

$$\tilde{p}_a \approx \frac{\mu}{s\,(\theta_{\mathrm{d}} h_e + 1 - \theta_{\mathrm{d}})}, \tag{S57}$$

where $h_e = h(1-\alpha) + \alpha$ is the effective dominance coefficient of allele $a$ under partial selfing (e.g., [3]). The denominator reflects the fact $a$ is fully exposed to selection in both haploids and homozygous diploids produced through selfing.

#### Allele frequency change at the modifier locus

**Change in allele frequency due to selection.** During selection, the frequency of the modifier allele changes through its association with the directly selected $a$ allele. In diploids, this change is given by

$$\begin{aligned}
\Delta^s p_m^{\mathrm{d}} =& \mathbb{E}^{\mathrm{d}}\left[\frac{W_{\mathrm{d}}^i}{\overline{W_{\mathrm{d}}}}\left(\frac{X_{m,\varnothing}^i + X_{\varnothing,m}^i}{2}\right)\right] - p_m^{\mathrm{d}} = \mathbb{E}^{\mathrm{d}}\left[\frac{W_{\mathrm{d}}^i}{\overline{W_{\mathrm{d}}}}\left(\frac{Z_{m,\varnothing}^i + Z_{\varnothing,m}^i}{2}\right)\right] \\
&\approx \mathbb{E}^{\mathrm{d}}\left[\left(1 - sh\left(Z_{a,\varnothing}^i + Z_{\varnothing,a}^i\right) - s(1-2h)\left(Z_{a,a}^i - D_{a,a}\right)\right)\left(\frac{Z_{m,\varnothing}^i + Z_{\varnothing,m}^i}{2}\right)\right] \\
&\approx -sh\left(D_{ma,\varnothing} + D_{m,a}\right) - s(1-2h)D_{ma,a}.
\end{aligned} \tag{S58}$$

In haploids, we have

$$
\begin{aligned}
\Delta^s p_m^{\mathrm{h}} &= \mathbb{E}^{\mathrm{h}}\left[\left(1 - s Z_a^i\right) Z_m^i\right] \\
&\approx -s D_{ma}.
\end{aligned}
\tag{S59}
$$

Modifier alleles (of either type) positively associated with the deleterious allele $a$ are selected against. Positive association with homozygotes at the selected locus (i.e. $D_{ma,a} > 0$) selects for (against) modifier alleles when $a$ is dominant (recessive), since $A/a$ homozygotes are on average more (less) fit than heterozygotes.

Calculating the change in frequency during reproduction requires inclusion of the modifier effect, which will differ depending on whether it affects $\sigma_{\mathrm{h}}$ or $\sigma_{\mathrm{d}}$. We treat each case in turn.

**Change in allele frequency due to reproduction: $\sigma_{\mathbf{d}}$ modifier.** If $m$ alters $\sigma_{\mathrm{d}}$, then from equation S12, the change in frequency of $m$ within diploids due to reproduction is

$$
\begin{aligned}
\Delta^r p_m^{\mathrm{d}} &= (1 - \pi_{\mathrm{hd}})\, \mathbb{E}^{\mathrm{d}\prime}\left[\frac{1 - \sigma_{\mathrm{d}}^i}{1 - \overline{\sigma_{\mathrm{d}}}} \left(\frac{X_{m,\emptyset}^i + X_{\emptyset,m}^i}{2}\right)\right] + \pi_{\mathrm{hd}} p_m^{\mathrm{h}\prime} - p_m^{\mathrm{d}\prime} \\
&\approx (1 - \pi_{\mathrm{hd}})\, \mathbb{E}^{\mathrm{d}\prime}\left[\left(1 - \frac{\delta}{2(1 - \sigma_{\mathrm{d}})} \left(Z_{m,\emptyset}^{i\prime} + Z_{\emptyset,m}^{i\prime}\right)\right) \left(\frac{Z_{m,\emptyset}^{i\prime} + Z_{\emptyset,m}^{i\prime}}{2}\right)\right] - \pi_{\mathrm{hd}} \nabla_m^{\prime} \\
&\approx -\frac{\delta\,(1 - \pi_{\mathrm{hd}})}{2(1 - \sigma_{\mathrm{d}})} \left[p_m^{\mathrm{d}\prime}\left(1 - p_m^{\mathrm{d}\prime}\right) + D_{m,m}^{\prime}\right] - \pi_{\mathrm{hd}} \nabla_m^{\prime},
\end{aligned}
\tag{S60}
$$

while from equation S14, the change in haploids is

$$
\begin{aligned}
\Delta^r p_m^{\mathrm{h}} &= \pi_{\mathrm{dh}} \mathbb{E}^{\mathrm{d}\prime}\left[\frac{\sigma_{\mathrm{d}}^i}{\overline{\sigma_{\mathrm{d}}}} \frac{X_{m,\emptyset}^i + X_{\emptyset,m}^i}{2}\right] + (1 - \pi_{\mathrm{dh}})\, p_m^{\mathrm{h}\prime} - p_m^{\mathrm{h}\prime} \\
&\approx \pi_{\mathrm{dh}} \mathbb{E}^{\mathrm{d}\prime}\left[\left(1 + \frac{\delta}{2\sigma_{\mathrm{d}}} \left(Z_{m,\emptyset}^{i\prime} + Z_{\emptyset,m}^{i\prime}\right)\right) \left(\frac{Z_{m,\emptyset}^{i\prime} + Z_{\emptyset,m}^{i\prime}}{2} + \nabla_m^{\prime}\right)\right] \\
&\approx \pi_{\mathrm{dh}} \left[\frac{\delta}{2\sigma_{\mathrm{d}}} \left(p_m^{\mathrm{d}\prime}\left(1 - p_m^{\mathrm{d}\prime}\right) + D_{m,m}^{\prime}\right) + \nabla_m^{\prime}\right].
\end{aligned}
\tag{S61}
$$

Here, we find that the change in frequency of $m$ due to reproduction is driven by the fact that the modifier allele can be at different frequencies among diploids and haploids — though this term in $\nabla_m^{\prime}$ will vanish when computing the weighted allele frequency $\tilde{p}_m$. Furthermore, the effect of the modifier allele itself alters its frequency within each ploidy. Modifier alleles increasing $\sigma_{\mathrm{d}}$ decrease in frequency among diploids and increase among haploids. Given that the change in $p_m^{\mathrm{d}}$ during selection if of order $\delta$ (as the associations that appear in equations S58 and S59 are generated by the modifier effect), $p_m^{\mathrm{d}\prime}$ can be replaced by $p_m^{\mathrm{d}}$ in equations S60 and S61. Furthermore, from equation S23, and given that the difference in frequency of $m$ between diploids and haploids ($\nabla_m$) is of order $\delta$, $p_m^{\mathrm{d}}$ can be replaced by $\tilde{p}_m$. Finally when selection is weak, its effect on $D_{m,m}$ may be neglected, so that $D'_{m,m} \approx D_{m,m}$.

**Change in allele frequency due to reproduction: $\sigma_{\mathbf{h}}$ modifier.** For alleles modifying $\sigma_{\mathrm{h}}$, the change in frequency of $m$ in diploids is

$$
\begin{aligned}
\Delta^r p_m^{\mathrm{d}} &= (1 - \pi_{\mathrm{hd}})\, p_m^{\mathrm{d}\prime} + \pi_{\mathrm{hd}} \frac{\mathbb{E}^{\mathrm{h}\prime}\left[\frac{\sigma_{\mathrm{h}}^i}{\overline{\sigma_{\mathrm{h}}}}\left(Z_m^{i\prime} + p_m^{\mathrm{h}\prime}\right)\right] + \mathbb{E}^{\mathrm{h}\prime}\left[\frac{\sigma_{\mathrm{h}}^j}{\overline{\sigma_{\mathrm{h}}}}\left(Z_m^{j\prime} + p_m^{\mathrm{h}\prime}\right)\right]}{2} - p_m^{\mathrm{d}\prime} \\
&\approx \pi_{\mathrm{hd}}\left[\frac{\delta}{\sigma_{\mathrm{h}}} p_m^{\mathrm{h}\prime}(1 - p_m^{\mathrm{h}\prime}) - \nabla'_m\right],
\end{aligned}
\tag{S62}
$$

whereas the change in haploids is

$$
\begin{aligned}
\Delta^r p_m^{\mathrm{h}} &= (1 - \pi_{\mathrm{dh}})\, \mathbb{E}^{\mathrm{h}\prime}\left[\frac{1 - \sigma_{\mathrm{h}}^i}{1 - \overline{\sigma_{\mathrm{h}}}}\left(Z_m^{i\prime} + p_m^{\mathrm{h}\prime}\right)\right] + \pi_{\mathrm{dh}} p_m^{\mathrm{d}\prime} - p_m^{\mathrm{h}\prime} \\
&\approx -\delta \frac{1 - \pi_{\mathrm{dh}}}{1 - \sigma_{\mathrm{h}}} p_m^{\mathrm{h}\prime}(1 - p_m^{\mathrm{h}\prime}) + \pi_{\mathrm{dh}} \nabla'_m.
\end{aligned}
\tag{S63}
$$

As for the $\sigma_{\mathrm{d}}$ modifier case above, $p_m^{\mathrm{h}\prime}$ can be replaced by $\tilde{p}_m$ in these equations.

**Change in weighted frequency $\tilde{p}_m$ over one generation.** The change in the weighted frequency of $m$ over one generation is found by combining the expressions for the change in frequency at each stage weighted by the reproductive value $\theta_{\mathrm{d}}$ (for the change within diploids) or $(1 - \theta_{\mathrm{d}})$ (for the change within haploids), $\Delta \tilde{p}_m = \theta_{\mathrm{d}} \Delta p_m^{\mathrm{d}} + (1 - \theta_{\mathrm{d}}) \Delta p_m^{\mathrm{h}}$, which we decompose into components of direct and indirect selection. Writing $s_j^{\mathrm{dir}}$ for the component of direct selection for a modifier of $\sigma_j$, we have from equations S60 – S63:

$$
\begin{aligned}
s_{\mathrm{d}}^{\mathrm{dir}} &\approx \frac{\delta(\tilde{p}_m \tilde{q}_m + \hat{D}_{m,m})}{2}\left[(1 - \theta_{\mathrm{d}})\frac{\pi_{\mathrm{dh}}}{\sigma_{\mathrm{d}}} - \theta_{\mathrm{d}}\frac{1 - \pi_{\mathrm{hd}}}{1 - \sigma_{\mathrm{d}}}\right], \\
s_{\mathrm{h}}^{\mathrm{dir}} &\approx \delta \tilde{p}_m \tilde{q}_m\left[\theta_{\mathrm{d}}\frac{\pi_{\mathrm{hd}}}{\sigma_{\mathrm{h}}} - (1 - \theta_{\mathrm{d}})\frac{1 - \pi_{\mathrm{dh}}}{1 - \sigma_{\mathrm{h}}}\right].
\end{aligned}
\tag{S64}
$$

Direct selection therefore depends on differences in the backward migration rates $\pi_{ij}$. Replacing $\pi_{\mathrm{hd}}$, $\pi_{\mathrm{dh}}$ and $\theta_{\mathrm{d}}$ by the expressions given by equations S20 and S21 yields equation 2 in the main text. For both types of modifier, the component of indirect selection is (from equations S58 and S59):

$$
s^{\mathrm{ind}} \approx -s\Big[\theta_{\mathrm{d}}\left[h\left(D_{ma,\varnothing} + D_{m,a}\right) + s(1 - 2h)D_{ma,a}\right] + (1 - \theta_{\mathrm{d}})D_{ma}\Big],
\tag{S65}
$$

Terms in $\nabla'_m$ that appear in equations S60 – S63 cancel out in the expressions for the change in weighted allele frequency, since using the reproductive values as weights causes $\tilde{p}_m$ to stay unchanged when $m$ is neutral [4]. However, we will see that terms in $\nabla_m$ will appear in recursions for genetic associations generated by the modifier effect.

#### Difference in frequency of $m$ between diploids and haploids

At the modifier locus, the equilibrium difference between $p_m^{\mathrm{d}}$ and $p_m^{\mathrm{h}}$ can be found similarly to that for the selected locus. As we will see, it will be sufficient to obtain expressions for $\nabla_m = p_m^{\mathrm{d}} - p_m^{\mathrm{h}}$ when the deleterious allele $a$ is absent ($\tilde{p}_a = 0$) and neglecting intrinsic differences in productivity. In this case, and from equations S60 and S61, one obtains that for a modifier of $\sigma_{\mathrm{d}}$:

$$\hat{\nabla}_m \approx -\frac{\delta}{2\sigma_{\mathrm{d}}}(\tilde{p}_m \tilde{q}_m + \hat{D}_{m,m}). \tag{S66}$$

For a modifier of $\sigma_{\mathrm{h}}$, we find from equations S62 and S63:

$$\hat{\nabla}_m \approx \frac{\delta}{\sigma_{\mathrm{h}}} \tilde{p}_m \tilde{q}_m. \tag{S67}$$

The expression in each case reflects the fact the modifier allele is found more often in diploids when it increases $\sigma_{\mathrm{h}}$ or decreases $\sigma_{\mathrm{d}}$, and vice versa.

#### Genetic associations

We now derive expressions for the remaining genetic associations necessary to find an expression for $\Delta \tilde{p}_m$. The recursions describing the changes in these genetic associations over a generation can be obtained using the logic and methods already described, so from here we simply present recursions on associations and their QLE values without full derivations.

##### Expressions for remaining associations independent of the modifier effect

The associations $D_{m,m}$, $D_{a,a}$, $D_{ma,ma}$, $D_{ma,m}$ and $D_{ma,a}$ are non-negligible only in the case of a partially selfing population. While $D_{ma,a}$ is generated by selfing and by the modifier effect, $D_{m,m}$, $D_{a,a}$, $D_{ma,ma}$ are generated by selfing, and $D_{ma,m}$ by selfing and selection against allele $a$. An approximation for $D_{a,a}$ at QLE is given by equation S47 above. To leading order, recursions for $D_{m,m}$ and $D_{ma,ma}$ are given by:

$$D''_{m,m} \approx (1-\sigma_{\mathrm{d}}) D_{m,m} + \sigma_{\mathrm{d}}\, \alpha\, \tilde{p}_m \tilde{q}_m, \tag{S68}$$

$$D''_{ma,ma} \approx (1-\sigma_{\mathrm{d}})(1-s) D_{ma,ma} + \sigma_{\mathrm{d}}\, \alpha\, \tilde{p}_a\, \tilde{p}_m \tilde{q}_m \tag{S69}$$

so that

$$\hat{D}_{m,m} \approx \alpha\, \tilde{p}_m \tilde{q}_m, \qquad \hat{D}_{ma,ma} \approx \frac{\alpha\, \sigma_{\mathrm{d}}\, \tilde{p}_a\, \tilde{p}_m \tilde{q}_m}{s+\sigma_{\mathrm{d}}}, \tag{S70}$$

showing that both $D_{m,m}$ and $D_{ma,ma}$ are generated by self-fertilisation. Furthermore, equations S47 and S70 yield:

$$\hat{D}_{ma,ma} - \hat{D}_{m,m}\, \hat{D}_{a,a} \approx \frac{\alpha\, (1-\alpha)\, \sigma_{\mathrm{d}}\, \tilde{p}_a\, \tilde{p}_m \tilde{q}_m}{s+\sigma_{\mathrm{d}}}, \tag{S71}$$

representing the identity disequilibrium (correlation in homozygosity) between the two loci generated by partial selfing.

The recursion for $D_{ma,m}$ is

$$D''_{ma,m} \approx (1-\sigma_{\mathrm{d}}) \left[ (1-sh) D_{ma,m} - s(1-h) \left( D_{ma,ma} - D_{m,m}\, D_{a,a} \right) \right] \tag{S72}$$

so that $D_{ma,m}$ is generated by selection and by the identity disequilibrium, and has equilibrium value

$$\hat{D}_{ma,m} \approx -\frac{s(1-h)\alpha(1-\alpha)\sigma_{\mathrm{d}}(1-\sigma_{\mathrm{d}})}{(\sigma_{\mathrm{d}}+s)(\sigma_{\mathrm{d}}+sh)}\, \tilde{p}_a \tilde{p}_m \tilde{q}_m. \tag{S73}$$

Indeed under partial selfing, homozygotes at the modifier locus tend to be also homozygous at the selected locus. Since selection against allele $a$ is more efficient among homoygotes than among heterozygotes, the frequency of $a$ among homozygotes at the modifier locus is lower than among heterozygotes (see also [5]). As a result, $\hat{D}_{ma,m}$ is negative. The value of $\hat{D}_{ma,m}$ after selection will appear in recursions for associations generated by the modifier effect, and is given by:

$$\hat{D}'_{ma,m} \approx -\frac{s(1-h)\alpha(1-\alpha)\sigma_{\mathrm{d}}}{(\sigma_{\mathrm{d}}+s)(\sigma_{\mathrm{d}}+sh)}\, \tilde{p}_a \tilde{p}_m \tilde{q}_m. \tag{S74}$$

#### Genetic associations dependent on the modifier effect — $\sigma_{\mathbf{h}}$ modifier

As in the previous section, we present the recursions leading to the QLE values for genetic associations — in this case, when the modifier allele affects $\sigma_{\mathrm{h}}$.

For $D_{ma,a}$, we have

$$
\begin{aligned}
D'_{ma,a} &\approx (1-s)D_{ma,a} \\
D''_{ma,a} &\approx (1-\sigma_{\mathrm{d}})D'_{ma,a} + \alpha\,\sigma_{\mathrm{d}}\,D'_{ma}
\end{aligned}
\tag{S75}
$$

so that $D_{ma,a}$ is generated by selfing and linkage disequilibrium within haploids. If $m$ and $a$ tend to be found together in haploids, then $m$ also tends to be found with $a$ homozygotes among diploids produced through self-fertilisation. The same combination of selfing and linkage disequilibrium generate $D_{m,a}$, where we have

$$
\begin{aligned}
D'_{m,a} &\approx (1-hs)D_{m,a} - s(1-h)D_{ma,a} \\
D''_{m,a} &\approx (1-\sigma_{\mathrm{d}})D'_{m,a} + \sigma_{\mathrm{d}}\,\alpha\,D'_{ma} \underbrace{+\sigma_{\mathrm{d}}(1-\sigma_{\mathrm{d}})\nabla'_m\nabla'_a - \delta\frac{\sigma_{\mathrm{d}}}{\sigma_{\mathrm{h}}}(1-\sigma_{\mathrm{d}})\nabla'_a\tilde{p}_m\tilde{q}_m}_{\approx 0}
\end{aligned}
\tag{S76}
$$

In contrast, selfing is not necessary to generate $D_{ma,\varnothing}$ since it can be inherited directly through $D_{ma}$:

$$
\begin{aligned}
D'_{ma,\varnothing} &\approx (1-hs)D_{ma,\varnothing} - s(1-h)D_{ma,a} \\
D''_{ma,\varnothing} &\approx (1-\sigma_{\mathrm{d}})D'_{ma,\varnothing} + \sigma_{\mathrm{d}}\,D'_{ma} \underbrace{+\sigma_{\mathrm{d}}(1-\sigma_{\mathrm{d}})\nabla'_m\nabla'_a - \delta\frac{\sigma_{\mathrm{d}}}{\sigma_{\mathrm{h}}}(1-\sigma_{\mathrm{d}})\nabla'_a\tilde{p}_m\tilde{q}_m}_{\approx 0}
\end{aligned}
\tag{S77}
$$

The recursions show $D_{ma,\varnothing}$ and $D_{m,a}$ are partially generated by a term in $\nabla'_m\nabla'_a$, caused by mixing two subpopulations with different allele frequencies during reproduction. A further contribution to the associations stems from the effect of the modifier allele in the current generation, whereby modifier alleles are more likely to be transmitted to the diploid subpopulation. However, after replacing $\nabla'_m$ by equation S67 these two terms cancel out.

The recursions for $D_{ma}$ show it is also generated by genetic mixing and the effect of the modifier allele, which now have the same sign and reinforce each other:

$$
\begin{aligned}
D'_{ma} &\approx (1-s)D_{ma} \\
D''_{ma} &\approx (1-\sigma_{\mathrm{h}})D'_{ma} + \sigma_{\mathrm{h}}\left[(1-r)D'_{ma,\varnothing} + rD'_{m,a}\right] + \sigma_{\mathrm{h}}(1-\sigma_{\mathrm{h}})\nabla'_m\nabla'_a + \delta\,\sigma_{\mathrm{h}}\,\nabla'_a\tilde{p}_m\tilde{q}_m.
\end{aligned}
\tag{S78}
$$

Using equation S67, the sum of the last two terms of equation S78 simplifies to $\delta\,\nabla'_a\,\tilde{p}_m\tilde{q}_m$. This shows that the difference in frequency of $a$ between diploids and haploids and the modifier effect generate $D_{ma}$, which in turns generates $D_{ma,a}, D_{ma,\varnothing}$, and $D_{m,a}$.

Simultaneous solution of equations S75-S78 gives $D_{ma}, D_{ma,\varnothing}$, $D_{m,a}$ and $D_{ma,a}$ at QLE. When $s$, $\sigma_{\mathrm{d}}$ and $\sigma_{\mathrm{h}}$

are small, this yields:

$$
\begin{gathered}
\hat{D}_{ma} \approx \frac{\delta \, \nabla'_a (\sigma_{\mathrm{d}} + sh) \, \tilde{p}_m \tilde{q}_m}{r_e \sigma_{\mathrm{d}} \sigma_{\mathrm{h}} + s (\sigma_{\mathrm{d}} + h_e \sigma_{\mathrm{h}})}, \\
\hat{D}_{ma,\varnothing} \approx \frac{\sigma_{\mathrm{d}} \hat{D}_{ma}}{\sigma_{\mathrm{d}} + sh}, \qquad \hat{D}_{ma,a} \approx \hat{D}_{m,a} \approx \frac{\alpha \, \sigma_{\mathrm{d}} \hat{D}_{ma}}{\sigma_{\mathrm{d}} + s},
\end{gathered}
\tag{S79}
$$

where $h_e = \alpha + (1 - \alpha) h$ and $r_e = r (1 - \alpha)$ are the effective dominance coefficient and recombination rate under partial selfing [3, 6], while $\nabla'_a$ is given by equation S52. When $s \ll \sigma_{\mathrm{d}}$, we have $\hat{D}_{ma} \approx \hat{D}_{ma,\varnothing} \approx \delta \, \nabla'_a \, \tilde{p}_m \tilde{q}_m / (r_e \sigma_{\mathrm{h}})$, while $\hat{D}_{ma,a} \approx \hat{D}_{m,a} \approx \alpha \, \hat{D}_{ma}$.

#### Genetic associations dependent on modifier effect — $\sigma_{\mathrm{d}}$ modifier

When $m$ is a modifier of $\sigma_{\mathrm{d}}$, the change in $D_{ma,a}$ over one generation is given by:

$$
\begin{aligned}
D'_{ma,a} &\approx (1 - s) D_{ma,a} \\
D''_{ma,a} &\approx (1 - \sigma_{\mathrm{d}}) D'_{ma,a} + \alpha \, \sigma_{\mathrm{d}} \, D'_{ma} + T_1
\end{aligned}
\tag{S80}
$$

with

$$
T_1 = -\frac{\delta}{2} (1 - s) \left( D_{ma,ma} - D_{m,m} D_{a,a} \right) - \sigma_{\mathrm{d}} \nabla'_m (1 - s) \left( \alpha \tilde{p}_a - \hat{D}_{a,a} \right) .
\tag{S81}
$$

When $s \ll \sigma_{\mathrm{d}}$, $\hat{D}_{a,a} \approx \alpha \, \tilde{p}_a$ and the term in $D'_{ma}$ in equation S80 is negligible, being of order $\delta \, s \, \tilde{p}_a$ while $T1 \approx -(\delta/2) \left( D_{ma,ma} - D_{m,m} D_{a,a} \right)$ is of order $\delta \, \tilde{p}_a$. In this case, one obtains from equation S71:

$$
\hat{D}_{ma,a} \approx -\frac{\delta \, \alpha \, (1 - \alpha)}{2 \sigma_{\mathrm{d}}} \, \tilde{p}_a \, \tilde{p}_m \tilde{q}_m
\tag{S82}
$$

showing that $\hat{D}_{ma,a}$ is negative. Indeed, partial selfing generates identity disequilibrium between the two loci so that homozygotes at one locus tend to be homozygous at the other. When $m$ increases $\sigma_{\mathrm{d}}$, $mm$ homozygotes engage more in sex than $MM$ homozygotes, leaving the diploid subpopulation at a higher rate. As a result, homozygotes at the selected locus tend to be associated with $M$ more than with $m$ ($D_{ma,a} < 0$).

When $s$ and $\sigma_{\mathrm{d}}$ are both small, $\hat{D}_{a,a} \approx \alpha \, \sigma_{\mathrm{d}} \, \tilde{p}_a / (\sigma_{\mathrm{d}} + s)$ (equation S47), so that $T_1$ becomes approximately (also using equations S66, S70 and S71):

$$
T_1 \approx \frac{\alpha \, \delta \, [s (1 + \alpha) - \sigma_{\mathrm{d}} (1 - \alpha)]}{2 (\sigma_{\mathrm{d}} + s)} \, \tilde{p}_a \, \tilde{p}_m \tilde{q}_m .
\tag{S83}
$$

The term in $s$ in the numerator of equation S83 comes from the term in $\alpha \tilde{p}_a - \hat{D}_{a,a}$ of equation S81, and tends to generate positive $D_{ma,a}$. Indeed, $aa$ homozygotes tend to be selectively eliminated from the diploid subpopulation (causing $\hat{D}_{a,a}$ to be lower than $\alpha\,\tilde{p}_a$), and are generated again from self-fertilizing haploids. When $m$ increases $\sigma_{\mathrm{d}}$, its effect causes its frequency to increase among haploids ($\nabla_m < 0$), causing a positive association between $m$ and $aa$ ($D_{ma,a} > 0$). However, when $s$ and $\sigma_{\mathrm{d}}$ are of the same order of magnitude, the term in $D'_{ma}$ that appears in equation S80 cannot be neglected anymore, so that equation S80 must be solved together with recurrence equations for $D_{ma}$, $D_{ma,\emptyset}$ and $D_{m,a}$.

The recursion for $D_{ma}$ is given by

$$
\begin{aligned}
D'_{ma} &\approx (1-s)D_{ma} \\
D''_{ma} &\approx (1-\sigma_{\mathrm{h}})D'_{ma} + \sigma_{\mathrm{h}}\left[(1-r)D'_{ma,\emptyset} + r\,D'_{m,a}\right] \\
&\quad + \frac{\delta\,\sigma_{\mathrm{h}}}{2\sigma_{\mathrm{d}}}\,D'_{ma,m} + \underbrace{\frac{\delta\,\sigma_{\mathrm{h}}}{2\sigma_{\mathrm{d}}}(1-\sigma_{\mathrm{h}})(1+\alpha)\nabla'_a\,\tilde{p}_m\tilde{q}_m + \sigma_{\mathrm{h}}(1-\sigma_{\mathrm{h}})\nabla'_m\nabla'_a}_{\approx 0}
\end{aligned}
\tag{S84}
$$

For $D_{ma,\emptyset}$, we have

$$
\begin{aligned}
D'_{ma,\emptyset} &\approx (1-sh)D_{ma,\emptyset} - s(1-h)D_{ma,a} \\
D''_{ma,\emptyset} &\approx (1-\sigma_{\mathrm{d}})D'_{ma,\emptyset} + \sigma_{\mathrm{d}}\,D'_{ma} - \frac{\delta}{2}\,D'_{ma,m} \underbrace{- \frac{\delta}{2}\,\sigma_{\mathrm{d}}(1+\alpha)\nabla'_a\,\tilde{p}_m\tilde{q}_m + \sigma_{\mathrm{d}}(1-\sigma_{\mathrm{d}})\nabla'_m\nabla'_a}_{\approx -\frac{\delta}{2}(1+\alpha)\nabla'_a\,\tilde{p}_m\tilde{q}_m}
\end{aligned}
\tag{S85}
$$

Finally, the recursion for $D_{m,a}$ is

$$
\begin{aligned}
D'_{m,a} &\approx (1-sh)D_{m,a} - s(1-h)D_{ma,a} \\
D''_{m,a} &\approx (1-\sigma_{\mathrm{d}})D'_{m,a} + \alpha\,\sigma_{\mathrm{d}}\,D'_{ma} - \frac{\delta}{2}\,D'_{ma,m} - \frac{\delta}{2}\,(1+\alpha)\nabla'_a\,\tilde{p}_m\tilde{q}_m
\end{aligned}
\tag{S86}
$$

where $\nabla'_a$ is given by equation S52 while $D'_{ma,a}$ is given by equation S74. Equations S84 – S86 show that the difference in frequency of $a$ between diploids and haploids ($\nabla'_a > 0$) tends to generate negative pairwise associations ($D_{ma}$, $D_{ma,\emptyset}$, $D_{m,a}$) between $m$ and $a$ when $m$ increases $\sigma_{\mathrm{d}}$, since $m$ spends more time than $M$ in the haploid subpopulation in which selection against $a$ is stronger. Positive $D_{ma,a}$ tends to generate negative pairwise associations: indeed positive $D_{ma,a}$ means that $m$ tends to be more associated than $M$ with homozygotes at the selected locus, among which selection against $a$ is more efficient (conversely, negative $D_{ma,a}$ tends to generate positive pairwise associations). Finally, the fact that $D'_{ma,m}$ is negative (see equation S74) tends to generate negative $D_{ma}$ and positive $D_{ma,\emptyset}$ and $D_{m,a}$ when $m$ increases $\sigma_{\mathrm{d}}$. Indeed, negative $D_{ma,m}$ means that $mm$ and $MM$ homozygotes at the modifier locus tend to be associated with $A$, but $mm$ individuals tend to leave the diploid subpopulation more than $MM$ individuals, causing a positive association between $M$ and $A$ (and thus between $m$ and $a$) among diploids and a negative association betwen $m$ and $a$ among haploids.

When $s$, $\sigma_{\mathrm{d}}$ and $\sigma_{\mathrm{h}}$ are small, equations S80 and S84 – S86 yield:

$$
\begin{aligned}
\hat{D}_{ma,\varnothing} &\approx -\frac{\left[\delta_e \nabla'_a \tilde{p}_m \tilde{q}_m + \frac{2s(1-h)T_1}{\sigma_{\mathrm{d}}+s}\right]\left[(1+r_e)\sigma_{\mathrm{d}}\sigma_{\mathrm{h}} + s(\sigma_{\mathrm{d}}+h\sigma_{\mathrm{h}})\right] + \delta\sigma_{\mathrm{d}}\sigma_{\mathrm{h}} r_e D'_{ma,m}}{2(\sigma_{\mathrm{d}}+sh)\left[r_e\sigma_{\mathrm{d}}\sigma_{\mathrm{h}} + s(\sigma_{\mathrm{d}}+h_e\sigma_{\mathrm{h}})\right]}, \\
\hat{D}_{m,a} &\approx -\frac{\left[\delta_e \nabla'_a \tilde{p}_m \tilde{q}_m + \frac{2s(1-h)T_1}{\sigma_{\mathrm{d}}+s}\right]\left[(\alpha+r_e)\sigma_{\mathrm{d}}\sigma_{\mathrm{h}} + s(\sigma_{\mathrm{d}}+h\sigma_{\mathrm{h}})\right] + \delta\sigma_{\mathrm{d}}\sigma_{\mathrm{h}} r_e D'_{ma,m}}{2(\sigma_{\mathrm{d}}+sh)\left[r_e\sigma_{\mathrm{d}}\sigma_{\mathrm{h}} + s(\sigma_{\mathrm{d}}+h_e\sigma_{\mathrm{h}})\right]}, \\
\hat{D}_{ma} &\approx -\frac{\left[\delta_e \nabla'_a \tilde{p}_m \tilde{q}_m + \frac{2s(1-h)T_1}{\sigma_{\mathrm{d}}+s}\right]\sigma_{\mathrm{h}}}{2\left[r_e\sigma_{\mathrm{d}}\sigma_{\mathrm{h}} + s(\sigma_{\mathrm{d}}+h_e\sigma_{\mathrm{h}})\right]}, \\
\hat{D}_{ma,a} &\approx \frac{\alpha\sigma_{\mathrm{d}}\hat{D}_{ma} + T_1}{\sigma_{\mathrm{d}}+s}
\end{aligned}
\tag{S87}
$$

where $D'_{ma,m}$ is given by equation S74, and $T_1$ by equation S83. In the absence of selfing ($\alpha = 0$), $T_1$ and $D'_{ma,m}$ equal zero, and equation S87 yields equations 6 – 8 in the main text.

### Multilocus extrapolation

The results from our two-locus models can be extrapolated to predict the overall strength of indirect selection acting at modifier loci when deleterious mutations occur over a whole genome. Neglecting the effect of interactions between selected loci at which deleterious alleles are segregating, this is done by summing the contributions of all (say $L$) selected loci to indirect selection at the modifier locus. In the simple case of free recombination among all loci, this is achieved by setting $r = 1/2$ in the expressions for genetic associations at QLE, and by summing the terms in $\tilde{p}_a$ over all selected loci. This results in an expression for the selection gradient in which $\tilde{p}_a$ is replaced by $\sum_{n=1}^{L} \tilde{p}_a = L\tilde{p}_a$. Letting $U = \mu L$ be the genome-wide deleterious mutation rate, the selection gradient under the extrapolation is thus simply given by replacing $\mu$ by $U$ in $\tilde{p}_a$ (Equation S57). When the genome consists in a linear chromosome with genetic map length $R$ (as in our multilocus simulations), the overall effect of deleterious mutations is obtained by integrating the effect of each selected locus along the chromosome (e.g., [7, 8]). For this, the recombination rate $r$ between the modifier and a selected locus located at a genetic distance $x$ along the chromosome is expressed using Haldane's mapping function: $r = (1 - e^{-2x})/2$ [9]. In the case where modifier loci are located at positions 1/3 and 2/3 along the chromosome, the overall strength of indirect selection acting on a modifier of $\sigma_j$ is thus computed as:

$$\frac{1}{R}\int_0^{R/3} s_j^{\text{ind}}|_{r=(1-e^{-2x})/2}\mathrm{d}x + \frac{1}{R}\int_0^{2R/3} s_j^{\text{ind}}|_{r=(1-e^{-2x})/2}\mathrm{d}x \tag{S88}$$

where $s_j^{\text{ind}}$ is the expression for indirect selection obtained in the two-locus model, and where again $\mu$ is replaced by $U$ in the expression of $\tilde{p}_a$. Full expressions for the selection gradients can be found in the Supplementary *Mathematica* file. For sufficiently large $R$, integration over the genetic map often gives very similar results to those obtained when assuming free recombination among all loci (indeed, the recombination rate between modifiers and selected loci is close to 1/2 for most loci).

### Effect of identity disequilibria between selected loci on $D_{ma,a}$ in the case of a modifier of $\sigma_{\mathbf{d}}$

Multilocus extrapolations of our two-locus models neglect the effects of interactions between deleterious alleles at different loci. The predicted evolutionary dynamics match reasonably well with the simulation results in many cases, but some discrepancies appear in the case of partially selfing populations. We explain here that these discrepancies can be at least partly explained by the effect of identity disequilibria between selected loci on the association $D_{ma,a}$, that plays a particularly important role on the evolution of $\sigma_{\mathrm{d}}$ under partial selfing. For this, we extend here our model to incorporate a second selected locus at which two alleles $B$ and $b$ are segregating. We assume that allele $b$ has the same effect as $a$ on the fitness of haploids and diploids, without epistasis between selected loci. The effect of the interaction between the selected loci on the change in frequency of the modifier is of order $\tilde{p}_a \tilde{p}_b$, therefore much smaller than the individual effect of each selected locus (of order $\tilde{p}_a$, $\tilde{p}_b$). However, when the model is extrapolated to a whole genome with a deleterious mutation rate $U$, the sum of individual effects of all selected loci yields a term in $U$, while the sum of all interactions between pairs of selected loci yields a term in $U^2$, which is not necessarily negligible when $U$ is not small. Using the same methods as described above, one obtains that in this three-locus model, an expression for the change in $D_{ma,a}$ (where $m$ is a modifier of $\sigma_{\mathrm{d}}$) taking into account the effect of identity disequilibria between selected loci is given by:

$$
\begin{aligned}
D''_{ma,a} \approx{} & (1-\sigma_{\mathrm{d}}) \left[ (1-s)\, D_{ma,a} - s\,(1-2h) \left( D_{mab,ab} - D_{ma,a}\, D_{b,b} \right) \right] \\
& - \frac{\delta}{2} \left( D_{ma,ma} - D_{m,m}\, D_{a,a} \right) - \sigma_{\mathrm{d}} \nabla_m \left( \alpha\, \tilde{p}_a - D_{a,a} \right).
\end{aligned}
\tag{S89}
$$

The two terms on the second line of equation S89 were already present in the two-locus model: the first term (in $D_{ma,ma} - D_{m,m} D_{a,a}$) tends to generate negative $D_{ma,a}$ and predominates when $\sigma_{\mathrm{d}} \gg s$, while the second term (in $\alpha\, \tilde{p}_a - D_{a,a}$) tends to generate positive $D_{ma,a}$ and predominates when $\sigma_{\mathrm{d}} \ll s$. However, both terms are affected by identity disequilibria between selected loci. Indeed, recurrence equations for the associations involved are given by:

$$
\begin{aligned}
D''_{ma,ma} \approx{} & (1-\sigma_{\mathrm{d}}) \left[ (1-s)\, D_{ma,ma} - s\,(1-2h) \left( D_{mab,mab} - D_{ma,ma} D_{b,b} \right) \right] \\
& + \sigma_{\mathrm{d}}\, \alpha\, \tilde{p}_a\, \tilde{p}_m \tilde{q}_m,
\end{aligned}
\tag{S90}
$$

$$
D''_{a,a} \approx (1-\sigma_{\mathrm{d}}) \left[ (1-s)\, D_{a,a} - s\,(1-2h) \left( D_{ab,ab} - D_{a,a} D_{b,b} \right) \right] + \sigma_{\mathrm{d}}\, \alpha\, \tilde{p}_a,
\tag{S91}
$$

$$
D''_{m,m} \approx (1-\sigma_{\mathrm{d}}) \left[ D_{m,m} - s\,(1-2h) \left( D_{mb,mb} - D_{m,m} D_{b,b} \right) \right] + \sigma_{\mathrm{d}}\, \alpha\, \tilde{p}_m \tilde{q}_m
\tag{S92}
$$

where terms in $\tilde{p}_a$ are neglected in the expression of $D''_{m,m}$, as they would generate terms in $\tilde{p}_a^2$ in the expression of $D_{ma,ma} - D_{m,m} D_{a,a}$ (since $D_{a,a}$ is of order $\tilde{p}_a$). The associations $D_{ab,ab}$ and $D_{mab,mab}$ that appear in equations S90 and S91 are obtained by solving the following recurrence equations at equilibrium:

$$
D''_{ab,ab} \approx (1-\sigma_{\mathrm{d}})\,(1-2s)\, D_{ab,ab} + \sigma_{\mathrm{d}}\, \alpha\, \tilde{p}_a\, \tilde{p}_b
\tag{S93}
$$

$$
D''_{mab,mab} \approx (1-\sigma_{\mathrm{d}})\,(1-2s)\, D_{mab,mab} + \sigma_{\mathrm{d}}\, \alpha\, \tilde{p}_m \tilde{q}_m\, \tilde{p}_a\, \tilde{p}_b.
\tag{S94}
$$

From this, one obtains:

$$
\begin{aligned}
D_{ma,ma} - D_{m,m} D_{a,a} \approx{} & \frac{\alpha\,(1-\alpha)\,\sigma_{\mathrm{d}}\, \tilde{p}_a\, \tilde{p}_m \tilde{q}_m}{\sigma_{\mathrm{d}}+s} \\
& \times \left[ 1 - \frac{s\,(1-2h)\,(1-\sigma_{\mathrm{d}}) \left[ (\sigma_{\mathrm{d}}+s)^2 - \alpha\,(2\sigma_{\mathrm{d}}+s)\,(\sigma_{\mathrm{d}}+2s) \right]}{(\sigma_{\mathrm{d}}+s)^2\,(\sigma_{\mathrm{d}}+2s)}\, \tilde{p}_b \right]
\end{aligned}
\tag{S95}
$$

showing that when $h < 1/2$, the presence of the deleterious allele $b$ can either decrease (roughly when $\alpha < 0.5$) or increase (roughly when $\alpha \geq 0.5$) the identity disequilibrium between the modifier and the first selected locus. Furthermore, we have:

$$
\alpha\, \tilde{p}_a - D_{a,a} \approx \alpha\, \tilde{p}_a \left( 1 - \frac{\sigma_{\mathrm{d}}}{\sigma_{\mathrm{d}}+s} \right) \left[ 1 + \frac{(1-2h)\,\sigma_{\mathrm{d}} \left[ (\sigma_{\mathrm{d}}+s)^2\,(1-\alpha) + s^2 \alpha \right]}{(\sigma_{\mathrm{d}}+s)^2\,(\sigma_{\mathrm{d}}+2s)}\, \tilde{p}_b \right],
\tag{S96}
$$

showing that identity disequilibrium between selected loci increases $\alpha\, \tilde{p}_a - D_{a,a}$ when $h < 1/2$ (by decreasing $D_{a,a}$). This term is multiplied by $\nabla_m$ in equation S89, however, whose magnitude is decreased by allele $b$: indeed, $\nabla_m \approx -\delta \left( \tilde{p}_m \tilde{q}_m + D_{m,m} \right) / (2\sigma_{\mathrm{d}})$, and $D_{m,m}$ is decreased by the presence of allele $b$ (from equation S92). Nevertheless, one obtains that in most cases (except when $\sigma_{\mathrm{d}}$ is very small) the term $-\sigma_{\mathrm{d}} \nabla_m \left( \alpha \, \tilde{p}_a - D_{a,a} \right)$ is increased by the presence of allele $b$ when $h < 1/2$ (making $D_{ma,a}$ less negative or more positive).

Finally, a recurrence equation for the association $D_{mab,ab}$ that appears on the first line of equation S89 is given by:

$$D''_{mab,ab} \approx (1 - \sigma_{\mathrm{d}})(1 - 2s) D_{mab,ab} - \frac{\delta}{2} \left( \tilde{p}_m \tilde{q}_m D_{ab,ab} + D_{mab,mab} \right) - \sigma_{\mathrm{d}} \, \alpha \nabla_m \, \tilde{p}_a \, \tilde{p}_b \tag{S97}$$

with $\nabla_m \approx -\delta (1 + \alpha) \, \tilde{p}_m \tilde{q}_m / (2\sigma_{\mathrm{d}})$. This yields:

$$D_{mab,ab} - D_{ma,a} D_{b,b} \approx \frac{\delta \alpha}{2} \left[ \frac{2s(1 + \alpha) - \sigma_{\mathrm{d}}(1 - \alpha)}{(\sigma_{\mathrm{d}} + 2s)^2} - \frac{\alpha \sigma_{\mathrm{d}} [s(1 + \alpha) - \sigma_{\mathrm{d}}(1 - \alpha)]}{(\sigma_{\mathrm{d}} + s)^3} \right] \tilde{p}_a \, \tilde{p}_b \, \tilde{p}_m \tilde{q}_m . \tag{S98}$$

This quantity is negative when $\sigma_{\mathrm{d}} \gg s$ (thus contributing to generate positive $D_{ma,a}$ when $h < 1/2$), but positive when $\sigma_{\mathrm{d}} \ll s$ (generating negative $D_{ma,a}$ when $h < 1/2$).

Alltogether, one obtains that the presence of allele $b$ tends to make $D_{ma,a}$ less negative when $\sigma_{\mathrm{d}} \gg s$ and $h < 1/2$. Indeed, an approximation for the effect of $b$ on $D_{ma,a}$ in this regime is given by:

$$D_{ma,a} \approx -\frac{\delta \alpha (1 - \alpha) \, \tilde{p}_m \tilde{q}_m \, \tilde{p}_a}{2\sigma_{\mathrm{d}}} \left[ 1 - \frac{s(1 - 2h)(3 - 2\alpha)(1 - \sigma_{\mathrm{d}})}{\sigma_{\mathrm{d}}} \, \tilde{p}_b \right] . \tag{S99}$$

This effect is largely driven by the fact that identity disequilibrium between the selected loci decreases $D_{a,a}$ (the fact that $aa$ individuals tend to be homozygous at the second selected locus increases selection against them when deleterious alleles are partially recessive), making the last term of equation S89 more positive. When $\sigma_{\mathrm{d}}$ is low (in which case $D_{ma,a}$ tends to be positive in the two-locus model), however, the presence of the second selected locus can cause $D_{ma,a}$ to become negative, mostly due to the term $D_{mab,ab} - D_{ma,a} D_{b,b}$ (which is positive when $\sigma_{\mathrm{d}}$ is low). This negative $D_{ma,a}$ decreases the efficiency of selection against allele $a$ on the $m$ background (since $m$ tends to be associated with $Aa$ and $M$ with $AA$ and $aa$), in turn generating positive pairwise associations $D_{ma,\varnothing}$, $D_{m,a}$ and $D_{ma}$ that disfavour allele $m$.

Figure S7 shows the effects of identity disequilibria between selected loci on $D_{ma,a}$ and on the change in frequency of a modifier increasing $\sigma_{\mathrm{d}}$ caused by allele $a$ (both divided by $\delta \, \tilde{p}_a \, \tilde{p}_m \tilde{q}_m$), for different selfing rates ($\alpha = 0.25, 0.5, 0.75$). Here the effects of identity disequilibria between selected loci are summed over the genome by replacing $\mu$ by $U$ in the expression of $\tilde{p}_b$ (given by equation S57). As can be seen on the left figures, for intermediate or large values of $\sigma_{\mathrm{d}}$ (for which $D_{ma,a}$ is predicted to be negative in the two-locus model when $m$ increases $\sigma_{\mathrm{d}}$, favouring $m$ through the term in $D_{ma,a}$ of equation 1), identity disequilibria between selected loci make $D_{ma,a}$ less negative, or even positive (in particular for $\alpha = 0.25$ and $\alpha = 0.5$), mostly due to the fact that they decrease $D_{a,a}$ (last term of equation S89). This reduces or even reverses the advantage of allele $m$ predicted from the two-locus model under partial selfing and intermediate or high values of $\sigma_{\mathrm{d}}$, the effect being substantial even when the deleterious mutation rate is not very high (e.g., $U = 0.05$, corresponding to the green curves on right figures). For low values of $\sigma_{\mathrm{d}}$, the two-locus model predicts that $D_{ma,a}$ is positive when $m$ increases $\sigma_{\mathrm{d}}$, disfavouring $m$ through the term in $D_{ma,a}$ of equation 1, but favouring $m$ through the pairwise associations $D_{ma,\varnothing}$, $D_{m,a}$ and $D_{ma}$ (indeed, positive $D_{ma,a}$ means that selection against $a$ is more efficient in the $m$ than in the $M$ background, generating negative pairwise associations that favour allele $m$), whose effect is stronger than the direct effect of $D_{ma,a}$ when $\sigma_{\mathrm{d}}$ is low. However, Figure S7 shows that in this regime, identity disequilibria between selected loci can change the sign of $D_{ma,a}$, causing it to become negative (mostly due to the term $D_{mab,ab} - D_{ma,a} D_{b,b}$ on the first line of equation S89). This negative $D_{ma,a}$ in turn generates positive $D_{ma,\varnothing}$, $D_{m,a}$ and $D_{ma}$, selecting against allele $m$. The overall effect of identity disequilibria between pairs of selected loci is thus to favour lower values of $\sigma_{\mathrm{d}}$, this effect becoming substantial even when the deleterious mutation rate per genome is not very high.

### Individual-based simulation methods

Our simulation program, written in C++ and available from Zenodo (doi.org/10.5281/zenodo.24978354), models a population of size $N$ with nonoverlapping generations. The positions of deleterious mutations on each chromosome are stored in a list and take real values between 0 and 1. As a result, the number of loci at which mutations can occur is effectively infinite. Two quantitative trait loci determine the values of $\sigma_{\mathrm{h}}$ and $\sigma_{\mathrm{d}}$, located at positions 0.333 and 0.666 on the chromosome. Alleles at the modifier loci encode numeric values for $\sigma_{\mathrm{d}}$ and $\sigma_{\mathrm{h}}$. The probability a diploid reproduces sexually is given by the mean of its two alleles at the $\sigma_{\mathrm{d}}$ modifier locus.

A generation begins with mutation. The number of new deleterious mutations that arise on a chromosome is drawn from a Poisson distribution with mean $U$, with position distributed uniformly on the chromosome length. Mutations at each of the modifier loci occur at a rate $\mu_m$, altering the value encoded by adding a value drawn from a uniform distribution on the interval $[-b, b]$. Any mutations that cause a trait value to exceed 1 are altered so that the new trait value is 1; similarly we round negative trait values up to 0. Reproduction occurs after mutation. For each of the $N$ individuals in the next generation, we first sample a parent. The effect of deleterious mutations on the reproductive output of an individual $i$ is given by $w_i = (1 - hs)^{n_{\text{het}}}(1 - s)^{n_{\text{hom}}}$ in diploids and $(1 - s)^n$ in haploids, where $n_{\text{het}}, n_{\text{hom}}$, and $n$ are the number of heterozygous and homozygous mutations in a diploid, and the number of mutations in a haploid. First, we determine whether the focal offspring was produced by a haploid or a diploid. The probability that it was produced by a diploid is given by

$$\frac{\sum_{\text{diploid i}} w_i \left[\phi_{\text{dh}} \sigma_{\text{d}}^i + \phi_{\text{dd}} \left(1 - \sigma_{\text{d}}^i\right)\right]}{\sum_{\text{diploid i}} w_i \left[\phi_{\text{dh}} \sigma_{\text{d}}^i + \phi_{\text{dd}} \left(1 - \sigma_{\text{d}}^i\right)\right] + \sum_{\text{haploid j}} w_j \left[\phi_{\text{hd}} \sigma_{\text{h}}^j + \phi_{\text{hh}} \left(1 - \sigma_{\text{h}}^j\right)\right]}, \tag{S100}$$

where $\sigma_{\text{d}}^i$ and $\sigma_{\text{h}}^i$ refer to the value at the modifier loci of adult individual $i$. Otherwise, the offspring was produced by a haploid. If the offspring was produced by a diploid, we sample a diploid parent with sampling probabilities proportional to each individual's overall reproductive output. Then, we determine whether the offspring was produced through the sexual or the asexual route. The probability the new offspring was produced sexually is

$$\frac{\sigma_{\text{d}}^i \phi_{\text{dh}}}{\sigma_{\text{d}}^i \phi_{\text{dh}} + (1 - \sigma_{\text{d}}^i) \phi_{\text{dd}}}. \tag{S101}$$

If it was produced asexually, then we produce a diploid clone of the parent for the next generation. Otherwise, we produce a recombinant haploid offspring. The number of crossovers is sampled from a Poisson distribution with mean $R$, with crossover locations sampled uniformly across the chromosome.

Asexual haploid reproduction is implemented similarly. For sexual haploid reproduction, when a chosen haploid parent produces diploid offspring through outcrossing, we sample a second haploid parent $j$ to contribute a gamete with weighting proportional to its fitness and rate of sex, $w_j \sigma_{\text{h}}^j$. If the offspring is produced by self-fertilisation, both gametes are produced by the same parent.

We allow a burn-in period of 5000 generations at the beginning of the simulation to allow the population to reach mutation-selection-drift balance, before allowing the modifier loci to evolve. Simulations were run for 500000 generations, with default values $N = 100000$, $U = 0.05$, $b = 0.025$, $\mu_m = 0.0005$, and $R = 10$ (in order to mimic evolution in a whole genome with multiple chromosomes).

### References



[1] N. H. Barton and M. Turelli. “Natural and Sexual Selection on Many Loci.” *Genetics* 127.1 (1991), pp. 229–255.

[2] M. Kirkpatrick, T. Johnson, and N. Barton. “General Models of Multilocus Evolution”. *Genetics* 161.4 (2002), pp. 1727–1750.

[3] S. Glémin and J. Ronfort. “Adaptation and maladaptation in selfing in outcrossing species: new mutations versus standing variation”. *Evolution* 67 (2013), pp. 225–240.

[4] P. D. Taylor. “Allele-Frequency Change in a Class-Structured Population”. *The American Naturalist* 135.1 (1990), pp. 95–106.

[5] D. Roze. “Effects of Interference Between Selected Loci on the Mutation Load, Inbreeding Depression, and Heterosis”. *Genetics* 201.2 (2015), pp. 745–757.

[6] M. Nordborg. “Structured coalescent processes on different time scales”. *Genetics* 146 (1997), pp. 1501–1514.

[7] D. Roze. “A Simple Expression for the Strength of Selection on Recombination Generated by Interference among Mutations”. *Proceedings of the National Academy of Sciences* 118.19 (2021), e2022805118.

[8] R. Stetsenko and D. Roze. “The Evolution of Recombination in Self-Fertilizing Organisms”. *Genetics* 222.1 (2022), iyac114.

[9] J. B. S. Haldane. “The Combination of Linkage Values, and the Calculation of Distances between the Loci of Linked Factors”. *Journal of Genetics* 8 (1919), pp. 299–309.

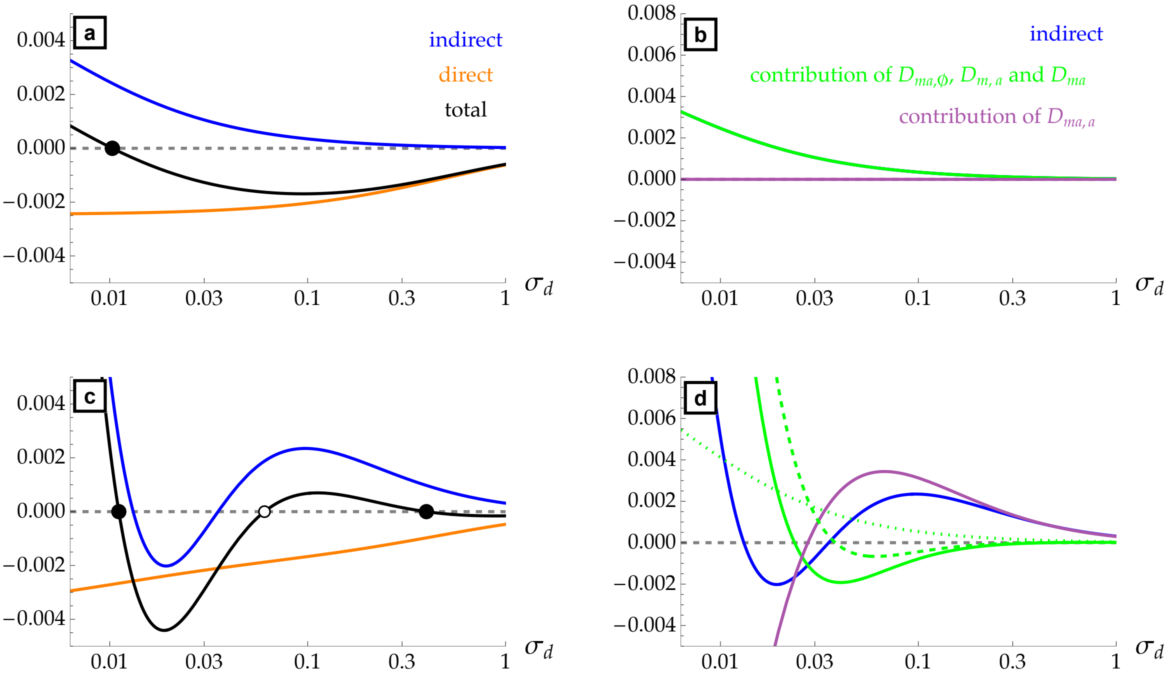


**Figure S1:** The different components of the change in frequency of a modifier increasing $\sigma_{\mathrm{d}}$ as a function of the baseline value of $\sigma_{\mathrm{d}}$ (on a log scale), without selfing (a, b), and with a selfing rate $\alpha = 0.5$ (c, d), in the absence of any intrinsic fertility difference (all $\phi_{ij}$ equal 1). All terms are divided by $\delta \tilde{p}_a \tilde{p}_m \tilde{q}_m$. The orange and blue curves in a, c correspond to direct and indirect selection acting on allele $m$ (first and second terms of equation 1, respectively), and black curves to the predicted change in frequency of $m$ (sum of the orange and blue curves). Black dots correspond to predicted evolutionarily stable values of $\sigma_{\mathrm{d}}$ ($\sigma_{\mathrm{d}}$ is predicted to increase below the dot and to decrease above), while the white dot in c corresponds to an unstable equilibrium point. The green and purple curves in b, d correspond to the contribution of associations $D_{ma,\emptyset}$, $D_{m,a}$ and $D_{ma}$ (green) and of association $D_{ma,a}$ (purple) to indirect selection (the sum of the green and purple curves yields the blue curve; the blue and green curves overlap in b since $D_{ma,a} \approx 0$). In d, the dotted green curve shows the contribution of $D_{ma,\emptyset}$, $D_{m,a}$ and $D_{ma}$ to indirect selection when the effects of $D_{ma,a}$ and $D_{ma,m}$ on these pairwise associations are not taken into account, while the dashed green curve includes the effect of $D_{ma,a}$ but not $D_{ma,m}$. The dotted green curve thus corresponds to the contribution of $\nabla_a$ to indirect selection generated by pairwise associations $D_{ma,\emptyset}$, $D_{m,a}$ and $D_{ma}$, the difference between the dotted and dashed green curves to the contribution of $D_{ma,a}$ through pairwise associations, and the difference between the dashed and solid green curves to the contribution of $D_{ma,m}$. Parameter values are $s = 0.01$, $h = 0.25$, $r = 0.5$ and $\sigma_{\mathrm{h}} = 1$.

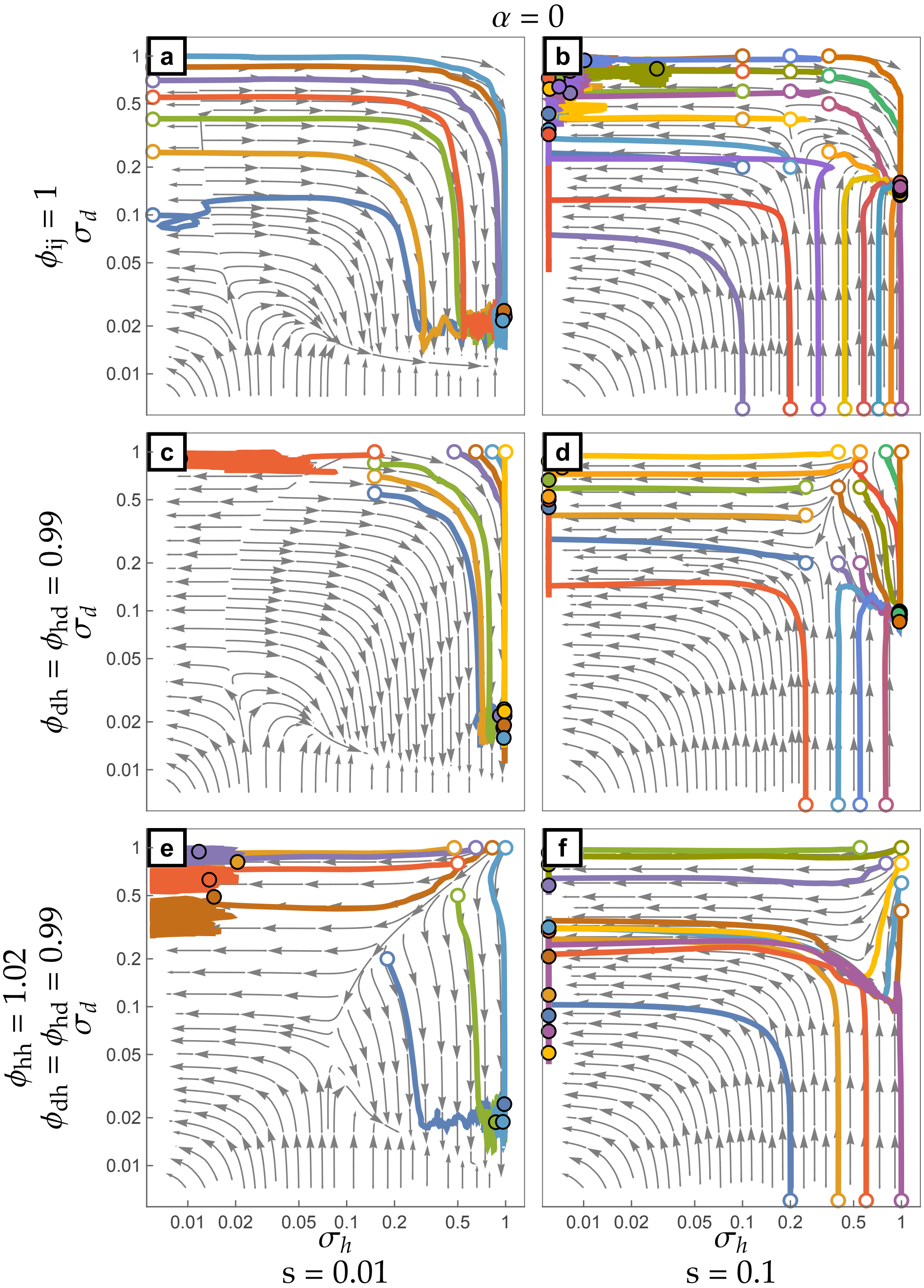


**Figure S2:** Predicted evolutionary trajectories from Figure 3 plotted on a logarithmic scale. Trajectories start and end markers with a value of 0 are shown just inside the axes.

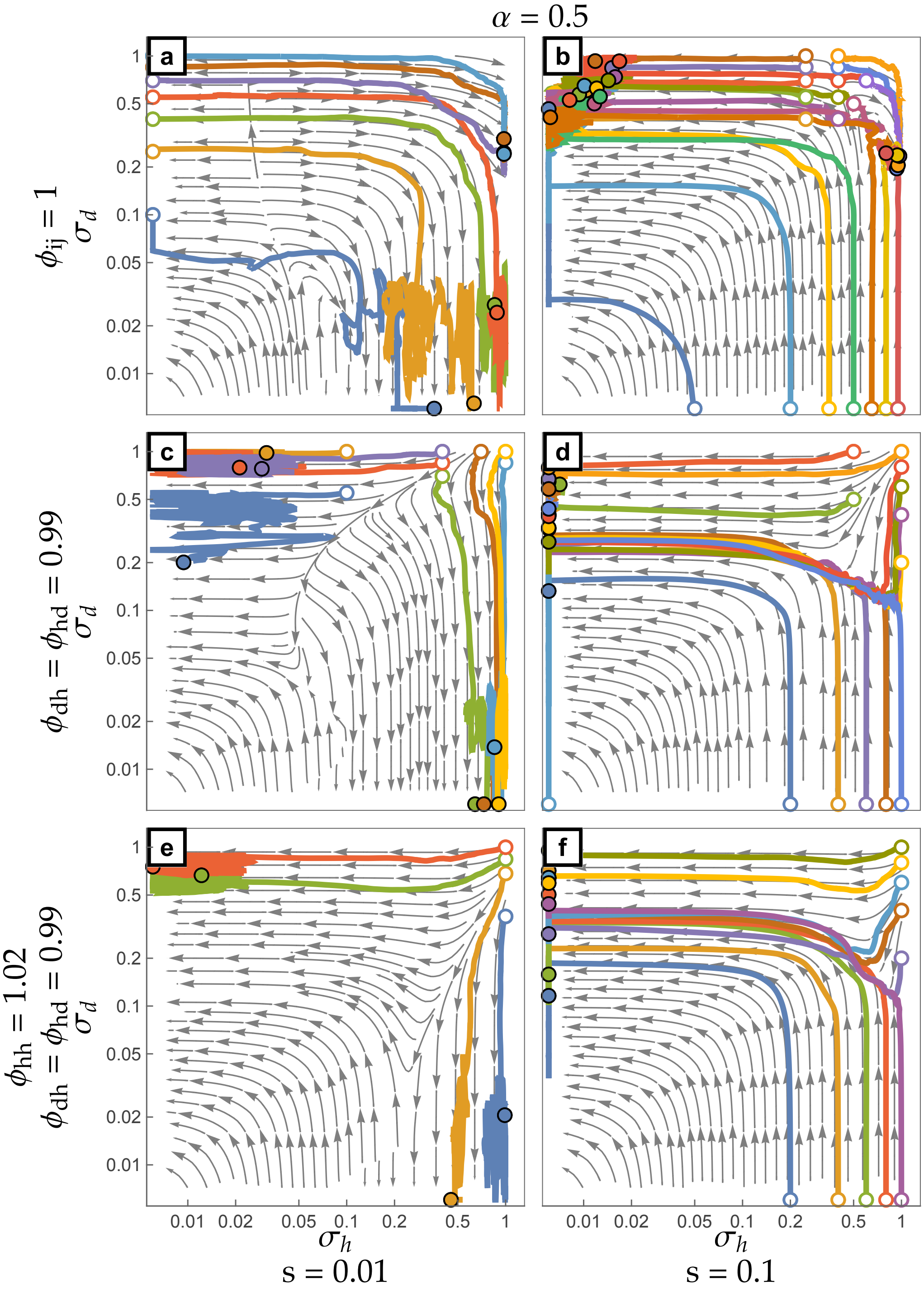



**Figure S3:** Predicted evolutionary trajectories from Figure 4 plotted on a logarithmic scale. Trajectories start and end markers with a value of 0 are shown just inside the axes.

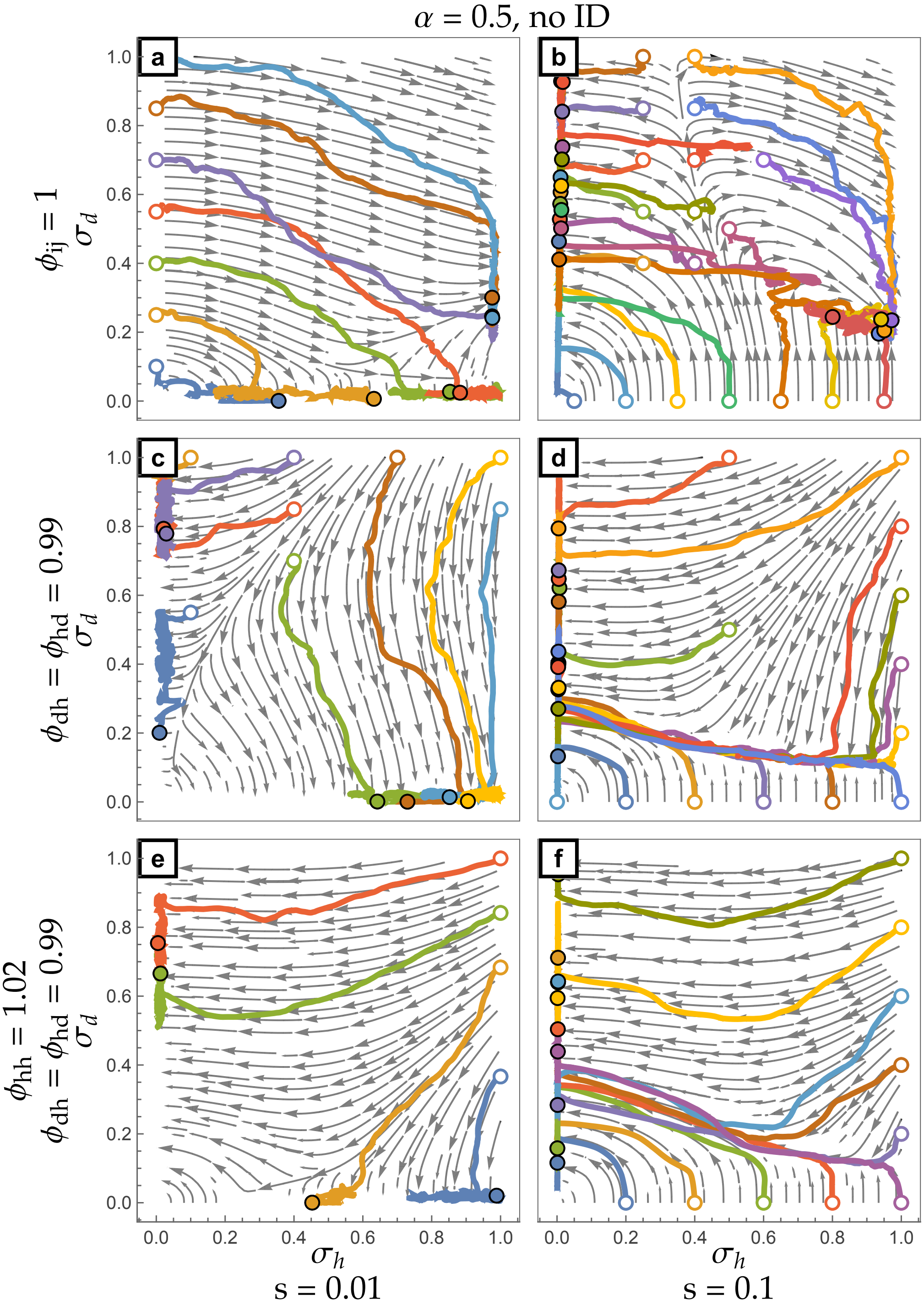


**Figure S4:** As Figure 4, but where predicted trajectories do not include the effect of identity disequilibrium between selected loci on $D_{ma,a}$.

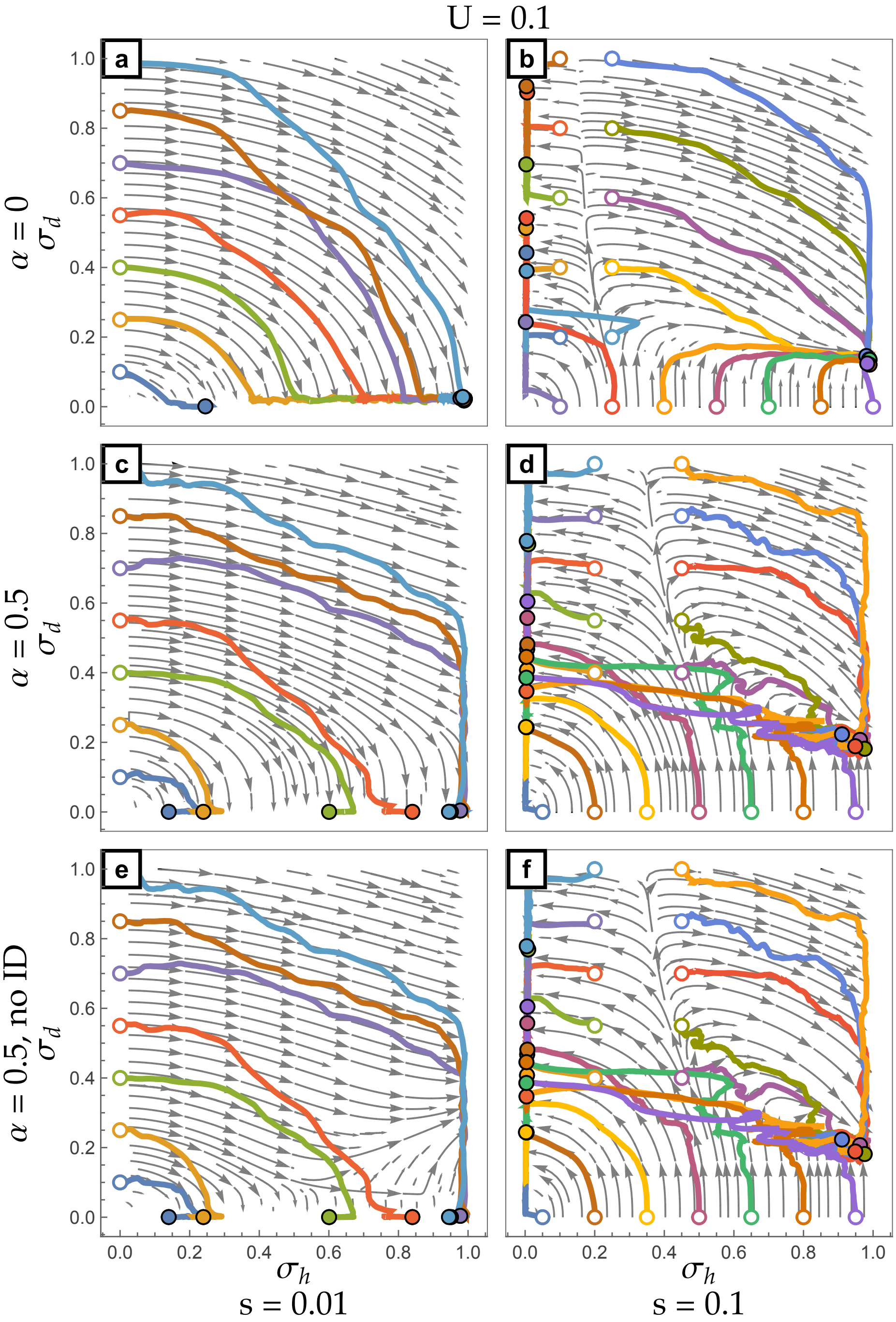



**Figure S5:** Predicted and simulated evolutionary trajectories under a higher genome wide mutation rate ($U = 0.1$). In panels a-b, populations only outcross. In panels c-f, selfing occurs at a rate $\alpha = 0.5$. Predicted trajectories include the effect of identity disequilibrium between selected loci on $D_{ma,a}$ in panels c-d, but not in panels e-f. Without including these effects, the two-locus model predicts the existence of a sexual equilibrium.

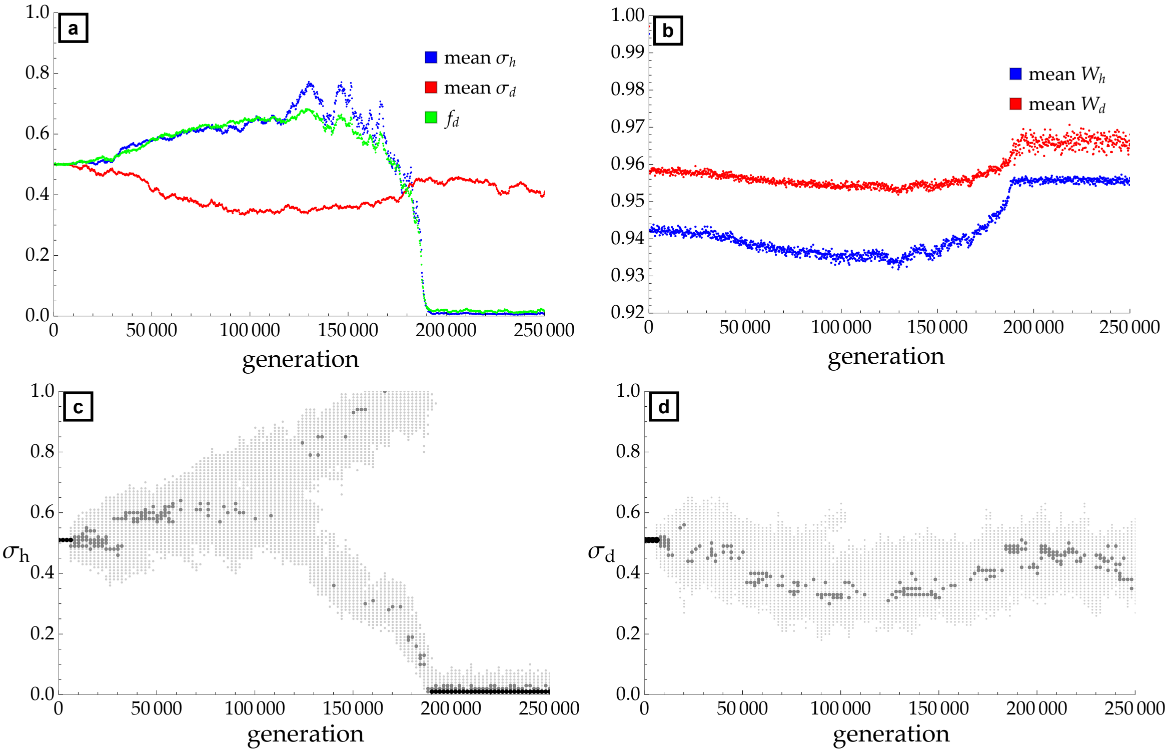


**Figure S6:** Statistics for the trajectory beginning at $\sigma_h = \sigma_d = 0.5$ marked with a black star in Figure 4b. The distributions of $\sigma_h$ and $\sigma_d$ in the population are shown in c and d, where darker points indicate higher frequencies. Around generation 120000, the population splits into two subpopulations with diverging values of $\sigma_h$, the subpopulation with the highest $\sigma_h$ eventually going extinct.

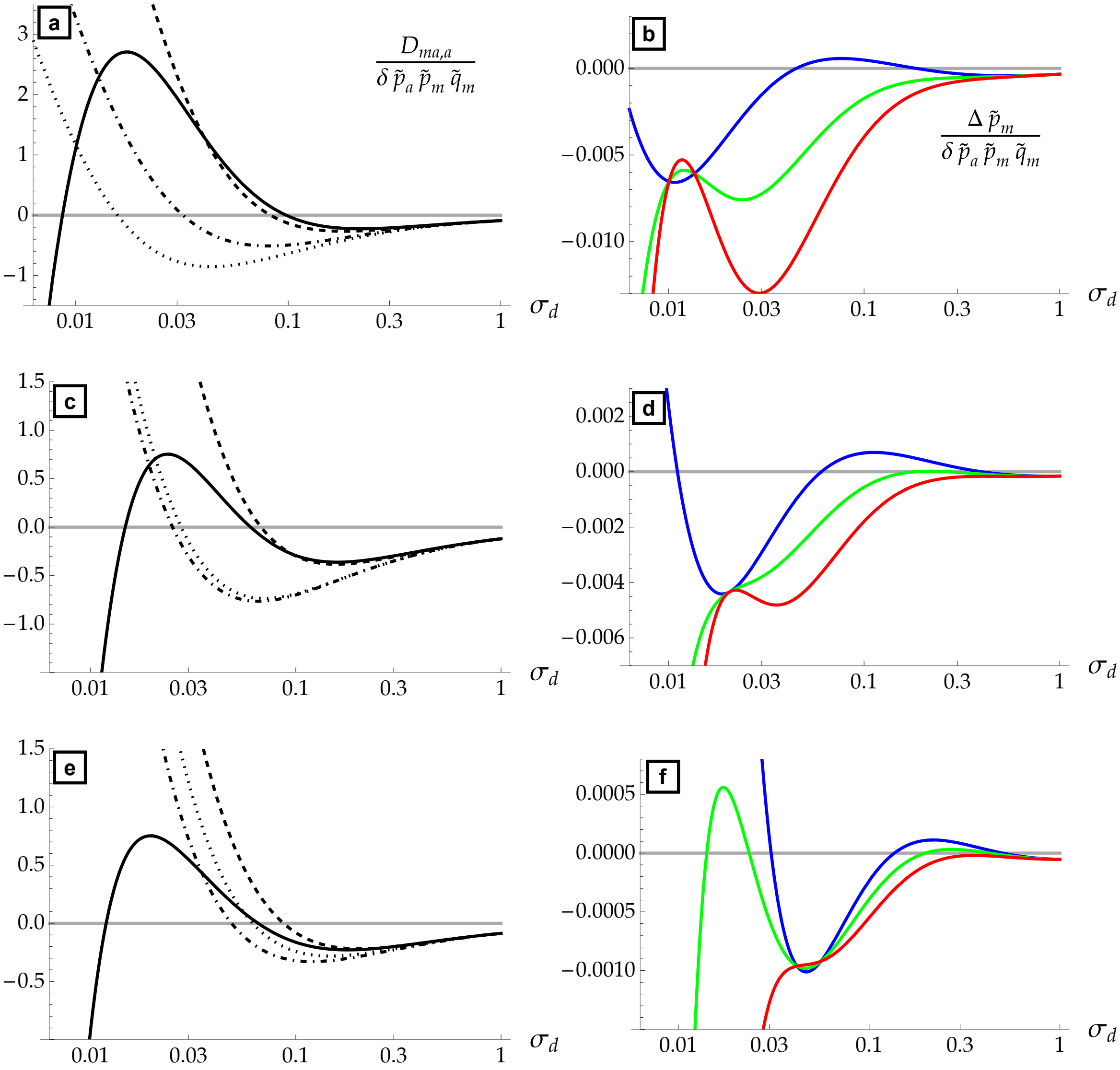


**Figure S7:** Effects of identity disequilibria between selected loci on association $D_{ma,a}$ (left) and on the effect of allele $a$ on the change in frequency of a modifier allele $m$ affecting $\sigma_\mathrm{d}$ (both divided by $\delta \tilde{p}_a \tilde{p}_m \tilde{q}_m$) as a function of $\sigma_\mathrm{d}$ (on a log scale). The selfing rate is set to $\alpha = 0.25$ in a, b, $\alpha = 0.5$ in c, d and $\alpha = 0.75$ in e, f; other parameter values are $\sigma_\mathrm{h} = 1$, $s = 0.01$, $h = 0.25$ and $r = 0.5$. Left figures: dotted curves show predictions from the two-locus model, while solid curves show the results obtained when including the effect of identity disequilibria between selected loci on $D_{ma,a}$, when the deleterious mutation rate per haploid genome is set to $U = 0.05$. Dashed-dotted curves show the results obtained when including only the effect of identity disequilibria betwen selected loci on the term $D_{ma,ma} - D_{m,m} D_{a,a}$ of equation S89, while dashed curves show the results obtained when including the effect of identity disequilibria between selected loci on the terms that appear on the second line of equation S89 (but excluding the term $D_{mab,ab} - D_{ma,a} D_{b,b}$ on the first line). Right figures: change in frequency of allele $m$ caused by the deleterious allele $a$, given by equations 1 and 2 with all $\phi_{ij}$ set to 1. Blue curves correspond to the predictions from the two-locus model, while green and red curves correspond to the predictions obtained when including the effect of identity disequilibria between selected loci on $D_{ma,a}$, with $U = 0.05$ (green) and $U = 0.1$ (red).
